# Independent targeted quantification allows identification of intestinal core bacteria and improves microbiome interpretation across studies

**DOI:** 10.64898/2026.12.22.775817

**Authors:** Jonathan L. Turck, Chih-Chun Chen, Linda Toresson, Aulus C. Carciofi, Eloise C. de Ramos, Stephanie S. Theodoro, Lucas B. Scarpim, Stefan Unterer, Kathrin Busch, Amanda B. Blake, Mike Hong, Bruna Correa Lopes, Ivan Ivanov, Carla G. Vecchiato, Paula R. Giaretta, Rachel Pilla, Jan S. Suchodolski

**Affiliations:** Gastrointestinal Laboratory; Department of Small Animal Clinical Sciences, College of Veterinary Medicine and Biomedical Sciences, Texas A&M University, College Station, TX, USA; Evidensia Specialist Animal Hospital, Helsingborg, Sweden; School of Agricultural and Veterinary Sciences, São Paulo State University (UNESP), Jaboticabal, São Paulo, Brazil; School of Animal Science and Food Engineering, University of São Paulo (USP), Pirassununga, São Paulo, Brazil; Clinic for Small Animal Internal Medicine, Vetsuisse Faculty, University of Zurich, Zurich, Switzerland; Small Animal Clinics, Ludwig-Maximilians-Universität Munich, Munich 80539, Germany; Department of Veterinary Physiology & Pharmacology, Texas A&M University, College Station, TX, USA; Department of Veterinary Medical Sciences, University of Bologna, Via Tolara di Sopra 50, 40064 Ozzano Emilia, Italy; Department of Veterinary Medicine and Animal Sciences, University of Milan, Milan, Italy

## Abstract

**Background:** Next-generation sequencing is currently the primary approach for profiling the gut microbiome. However, methodological variation between laboratories and compositionality of sequencing data (percentages) limit comparisons across studies. Furthermore, established core taxa are inconsistently reported, complicating the definition of a core microbiome. Independent validation of results using targeted assays is rarely performed in microbiome studies. Quantitative PCR (qPCR) offers a complementary approach by independently quantifying selected bacteria. The study aim was to compare detection rates for core bacteria by qPCR, 16S rRNA gene sequencing, and shallow and deep shotgun metagenomics across canine and feline cohorts from five countries. The cohorts included research colonies of healthy cats and dogs undergoing nutrition interventions under controlled conditions and healthy pet dogs and pet dogs with spontaneous acute and chronic enteropathies. We further evaluated the potential for targeted taxa to predict shifts in the total metagenome and changes in important microbial metabolites.

**Results:** Overall, taxa abundances correlated between methods (Spearman, p-adj < 0.05), but sequencing inconsistently detected core bacteria. For example, across all healthy samples, sequencing reported Enterobacteriaceae in 56% (71/127) and *Faecalibacterium* in 77% (98/127). Detection rates varied according to sequencing method. In contrast, qPCR performed on the same DNA aliquots detected all targets in all samples, except pathobiont *C. perfringens*. Taxa like *Streptococcus* dominated relative abundance profiles, ranging from 0% to 93% across healthy dogs, potentially distorting relative abundance profiles. A previously established composite dysbiosis index (DI) based on 7 targeted qPCRs correlated with shifts observed by metagenomics. Across 193 samples from healthy dogs and dogs with chronic enteropathy, an abnormal DI (>0) was associated with altered abundance or prevalence in 86% of species detected by metagenomics, and associated with lower Shannon diversity, fecal short-chain fatty acids, and secondary bile acids.

**Conclusions:** Sequencing inconsistently detected core bacteria, while qPCR detected all targets, except some pathobionts. qPCR allows independent quantification of core bacteria that can be compared against laboratory-specific reference intervals. A panel of core bacteria, assessed through the DI, was associated with clear sequencing-based microbiome shifts and altered functional metabolites. Use of qPCR improves cross-study comparability and allows for clinically interpretable measurements.

## 1 Introduction

Untargeted next generation sequencing-based assays (NGS) are currently used as the primary tools to evaluate the intestinal microbiome. Sequencing approaches are highly valuable for identifying microbial community patterns in disease, discovering novel taxa, and generating hypotheses for future testing. However, NGS has technical challenges limiting data comparison across studies and for individuals over time. This is mostly due to methodological variability between laboratories, such as use of different DNA extraction protocols, NGS platforms, and bioinformatics. Consequently, laboratories report different findings even on the same samples [1–5]. Furthermore, because NGS produces compositional data, individual taxa measurements are not independent [6,7], and increases in some taxa may cause apparent decreases in relative abundances of all others. While novel data analysis strategies, such as centered log ratios [8], attempt to account for compositionality in statistics, they are still not based on independent measurements [9].

Method differences across studies make it likely that methodological variation may mask biological interpretation. Definition of a normal core microbiome is still debated in humans and animals, as most taxa are inconsistently reported for healthy individuals across studies. For example, well-known commensal bacteria such as *Escherichia coli* were found in fecal samples of at least 83% of healthy pet or kennel dogs when using bacterial culture, a method commonly employed to assess bacterial viability [10,11]. In contrast, a sequencing study reported *E. coli* in only 40% of healthy dogs [12], and the reported percentages varied from 0.02 to 48% in individual dogs. *Peptacetobacter hiranonis*, an important bile acid converter, is typically found in the vast majority of healthy research and pet dogs by qPCR [13–15], and those with depleted *P. hiranonis* have abnormal conversion of primary to secondary unconjugated bile acids [13]. Yet, by sequencing only 65% of healthy pet dogs had detectable *P. hiranonis* in one study [12]. Another study compared Oxford Nanopore vs. Illumina short-read workflows on the same samples and reported drastically different detection rates for *P. hiranonis* and other bacteria [16]. These results suggest that NGS may underestimate the prevalence of core taxa depending on the sequencing method used.

While proteomics and metabolomics studies often include independent validation of candidate biomarkers with targeted assays, this is rarely done in microbiome studies. qPCR is a well-established and analytically sensitive targeted method for detection and quantification of bacteria of interest [17,18]. For example, qPCR had higher detection rates for probiotic strains in fecal samples compared to NGS [18]. Furthermore, independent quantification makes the establishment of assay-specific reference intervals feasible. In contrast, compositionality in sequencing-based analyses complicates establishment of reference intervals because that framework assumes univariate, unconstrained analytes [6,19]. Targeted measurements also allow the establishment of bacterial abundance thresholds associated with specific microbial functions, as evidenced by the consistent association between a specific absolute abundance of *P. hiranonis* and unconjugated bile acid conversion shown in multiple studies [13–15,20].

In humans, a targeted multiplex panel employing oligonucleotide hybridization probes described normobiosis across geographically varied cohorts [21]. In dogs and cats, targeted qPCR assays showed core bacteria as present in healthy animals across studies within laboratory-specific reference intervals [22,23]. Furthermore, a machine learning model, the dysbiosis index, calculated based on independent and targeted measures of core taxa correlated with the magnitude of microbiome shifts [15,17,24,25] in chronic enteropathy, antibiotic-induced dysbiosis, and cardiac disease [13,24–26].

Here we examine the fecal microbiome in dogs and cats by qPCR and different NGS methods. The first study aim was to evaluate agreement between both methods for detection of core taxa. The second aim was to evaluate how targeted qPCR results and calculation of the dysbiosis index correlate with alpha and beta-diversity reported by deep shotgun metagenomics in an independent cohort of healthy dogs and dogs with chronic enteropathy.

The cohorts included research colonies of healthy cats and dogs undergoing nutrition interventions under highly controlled conditions. We also evaluated healthy pet dogs and dogs with spontaneous acute and chronic enteropathies. Therefore, these cohorts allow assessment of core bacteria across different health and disease conditions and geography.

## 2 Results

Here we summarize results for healthy dogs and cats within two nutrition cohorts, both analyzed by 16S rRNA gene sequencing and qPCR assays. We compare qPCR results vs. shallow or deep shotgun sequencing in healthy pet dogs and those with acute diarrhea and canine chronic enteropathy (CE), respectively. In the CE cohort we also evaluate how a previously established machine learning model based on targeted qPCR assays can predict the severity of total microbiome shifts and correlates with major microbial metabolic pathways.

### 2.1 16S rRNA gene sequencing and qPCR in a canine nutrition study

In the healthy canine nutrition cohort from Brazil, colony dogs lived under the same conditions and were fed isonutrient diets that differed only in protein source and extrusion process conditions. Forty-eight fecal samples were analyzed by 16S rRNA gene sequencing (V4 region) and qPCR for core taxa on the same DNA aliquot.

For most taxa detected by both 16S sequencing and qPCR, significant correlations were observed between relative abundances and log DNA abundances (Supplementary Table S1; Spearman rho, range 0.55-0.98; p-adj < 0.001). However, notable differences in detection rates between the two methods were apparent (Figures 1 and 2; Supplementary Table S2). In contrast to inconsistent detection by sequencing, qPCR detected all targeted taxa in all samples except the potential pathobiont *C. perfringens*, which was not detected in one sample (47/48). Most qPCR measurements fell within previously established laboratory-specific reference intervals for healthy dogs. In contrast, sequencing revealed wide ranges in the relative proportions of many established and functionally important taxa, some of which remained undetected in a subset of samples. For example, Bifidobacteriaceae was detected by 16S sequencing in only 10/48 samples (20.8%), Enterobacteriaceae in 36/48 (75.0%), and *Streptococcus* in 34/48 (70.8%) (Figures 1 and 2).

**Figure 1.**
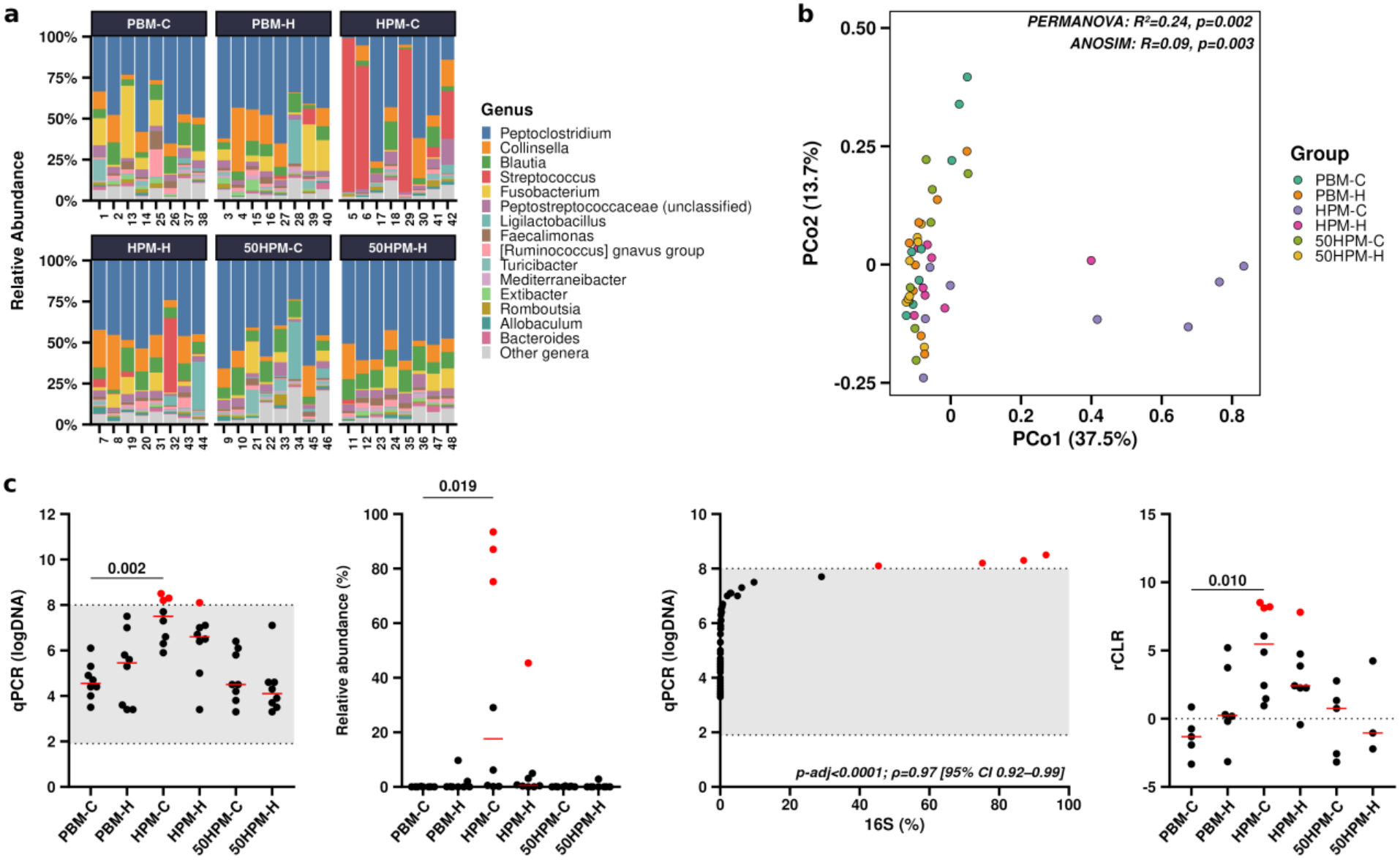
16S rRNA gene sequencing profiles and *Streptococcus* qPCR in the canine nutrition cohort. High relative abundances of *Streptococcus* measured by 16S in 5 samples (29–93.4%) distorted microbial compositions and profiles, and *Streptococcus* was not detected in 14/48 samples. The qPCR assay measured 4 of these samples just above the reference interval (red points) and detected *Streptococcus* in every sample. This highlights the difference in analytical sensitivity and abundance measurement between methods. (a) 16S: Genus stacked relative abundance barplot by sample and diet. (b) 16S: Principal coordinate analysis (PCoA) of Bray-Curtis dissimilarities, colored by diet; annotations give PERMANOVA and ANOSIM results for diet (999 unrestricted permutations). (c) *Streptococcus* qPCR abundance (logDNA/10 ng DNA), 16S relative abundance, Spearman correlation, and 16S rCLR abundance. Red points identify qPCR abundance above the canine reference interval. Light-gray bands indicate assay-specific qPCR reference intervals.

**Figure 2.**
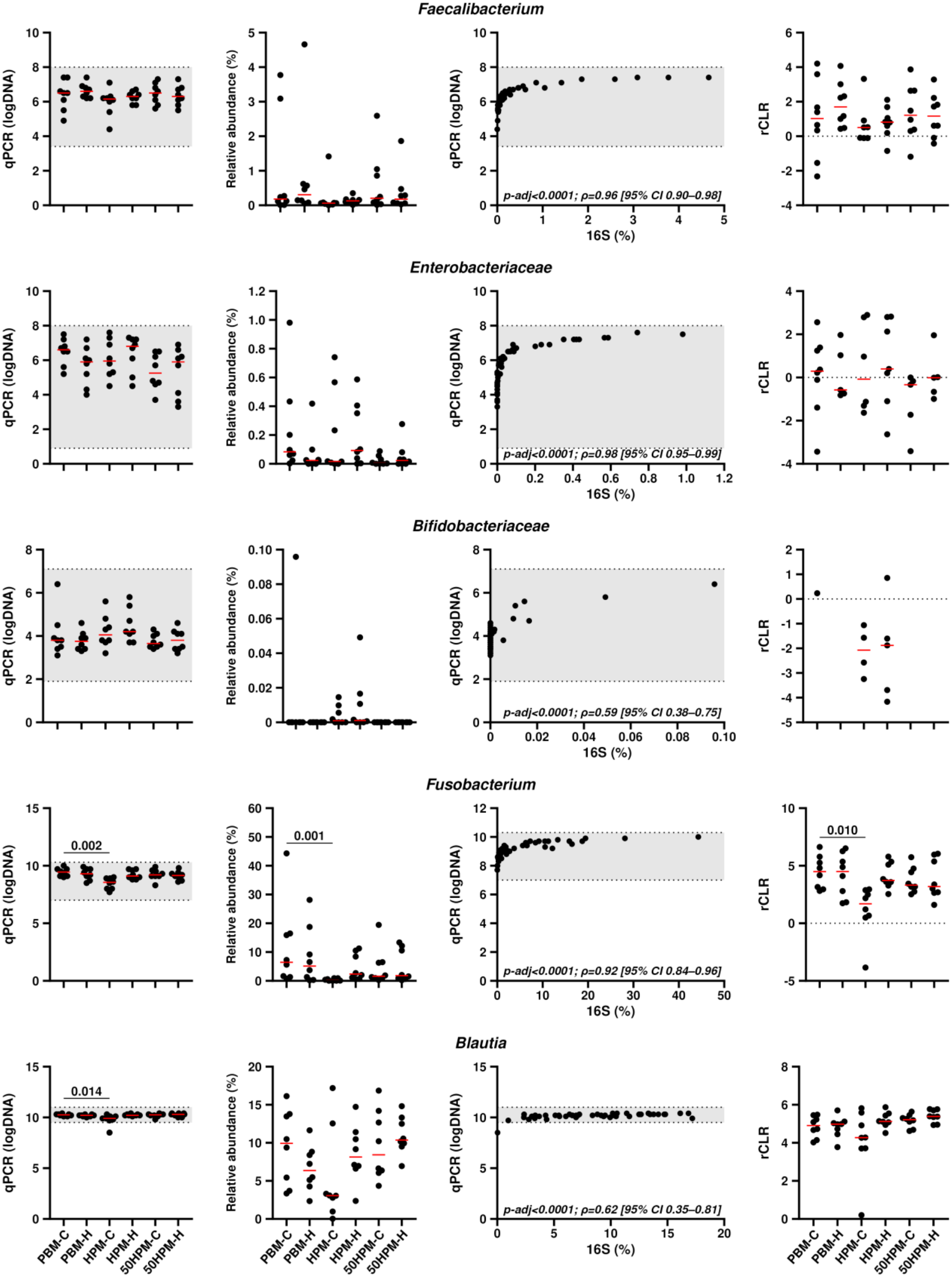
Core bacteria measured by targeted qPCR versus 16S rRNA in the canine nutrition cohort. Analytical sensitivity differs between 16S and qPCR assays targeting the same bacterial group. Samples measured by both methods show comparable trends in abundance, but qPCR allows for interpretation within reference intervals while relative abundances vary widely. For each taxon (*Faecalibacterium,* Enterobacteriaceae, Bifidobacteriaceae*, Fusobacterium, Blautia*), panels show, left to right: qPCR abundance (logDNA/10 ng) grouped by diet, with the healthy canine reference interval shaded gray; 16S relative abundance (%) grouped by diet; correlations between qPCR log DNA and 16S relative abundance (Spearman rho with 95% CI); and rCLR-transformed 16S abundance by diet.

Notably, the relative abundances of *Streptococcus* showed how an overdominance of a single taxon could occur within individual samples and potentially distort the results (Figure 1). Its relative abundance was zero in 14/48 samples and below 0.1% in 27/48 samples but reached 93% in one sample, likely underestimating the relative abundance of other taxa present in that sample. In contrast, across the cohort, qPCR measurements ranged from 3.3 to 8.5 log DNA (median 5.3). The five samples with the highest sequencing-based abundances (29.0 to 93.4%) had corresponding qPCR abundances of 7.7-8.5 log DNA, near or modestly above the upper reference limit of 8.0 (Figure 1). Thus, while both methods agreed that these 5 samples had higher *Streptococcus*, the use of the qPCR assay allowed interpretation of the magnitude of increase against a previously established reference interval and previously published studies using the same qPCR assay. In contrast, sequencing data underestimated (i.e., *Streptococcus* remained undetected in 14 samples) and showed extremely high relative abundance in some dogs, making the relative percentages not comparable to other published datasets (Figure 1).

Figure 2 shows further examples of differences between the methods. *Faecalibacterium* was detected by qPCR in all samples, while relative abundance obtained by 16S rRNA sequencing ranged from 0 to 4.7%, with many samples close to 0. *Fusobacterium* was detected by both methods in every sample, but its relative abundance ranged from 0.0014 to 44.3%, while qPCR measurements were all detectable and remained within the reference interval.

An increasingly used method in sequencing analysis to transform zero-inflated values is the robust centered log-ratio (rCLR) transformation [8,27]. This approach expresses relative abundances of one taxon relative to the other measured taxa with the aim to improve interpretation of compositional sequencing data. However, as Figure 2 shows, while this approach may improve statistical analysis for some taxa, it nevertheless suffers from similar limitations as relative abundances, as some taxa remain undetected across subsets of samples by sequencing (see similar results below for the other cohorts). Supplementary Table S1 also summarizes the correlations between rCLR and qPCR values for all studies.

### 2.2 16S rRNA gene sequencing and qPCR in a feline nutrition study

The feline nutrition cohort from Brazil included 32 samples analyzed by 16S rRNA gene sequencing (V4 region) and qPCR for 15 bacterial targets on the same DNA aliquot. These colony cats lived under the same conditions and were fed isonutrient diets that differed only in fiber source. As in the canine nutrition cohort, significant correlations were observed for most taxa between both methods (Supplementary Table S1; Spearman rho, range 0.47–0.96, p-adj < 0.008). Again, the detection rates varied notably, with qPCR detecting all targeted taxa in all samples except the potential pathobiont *C. perfringens*, which was detected in 23 of 32 samples. Results of qPCR were mostly within the established reference intervals (Figure 3). In contrast, 16S detected *Turicibacter* in only 11/32 samples (34.4%), *Streptococcus* in 21/32 (65.6%), Enterobacteriaceae in 15/32 (46.9%), and *Fusobacterium* in 14/32 (43.8%). In contrast to the canine nutrition cohort, Bifidobacteriaceae were detected in all 32 feline samples by both methods. Its qPCR measurements were all within the feline reference interval, whereas its relative sequencing abundance showed a wide range from 0.063 to 43.7%. These examples show that recovery of a particular taxon by sequencing differed between study cohorts despite use of the same 16S region and analysis workflow, while qPCR detected it across both cohorts. rCLR showed similar trends to qPCR for some taxa, but its availability was restricted to samples with nonzero sequencing abundance (Figure 3).

**Figure 3.**
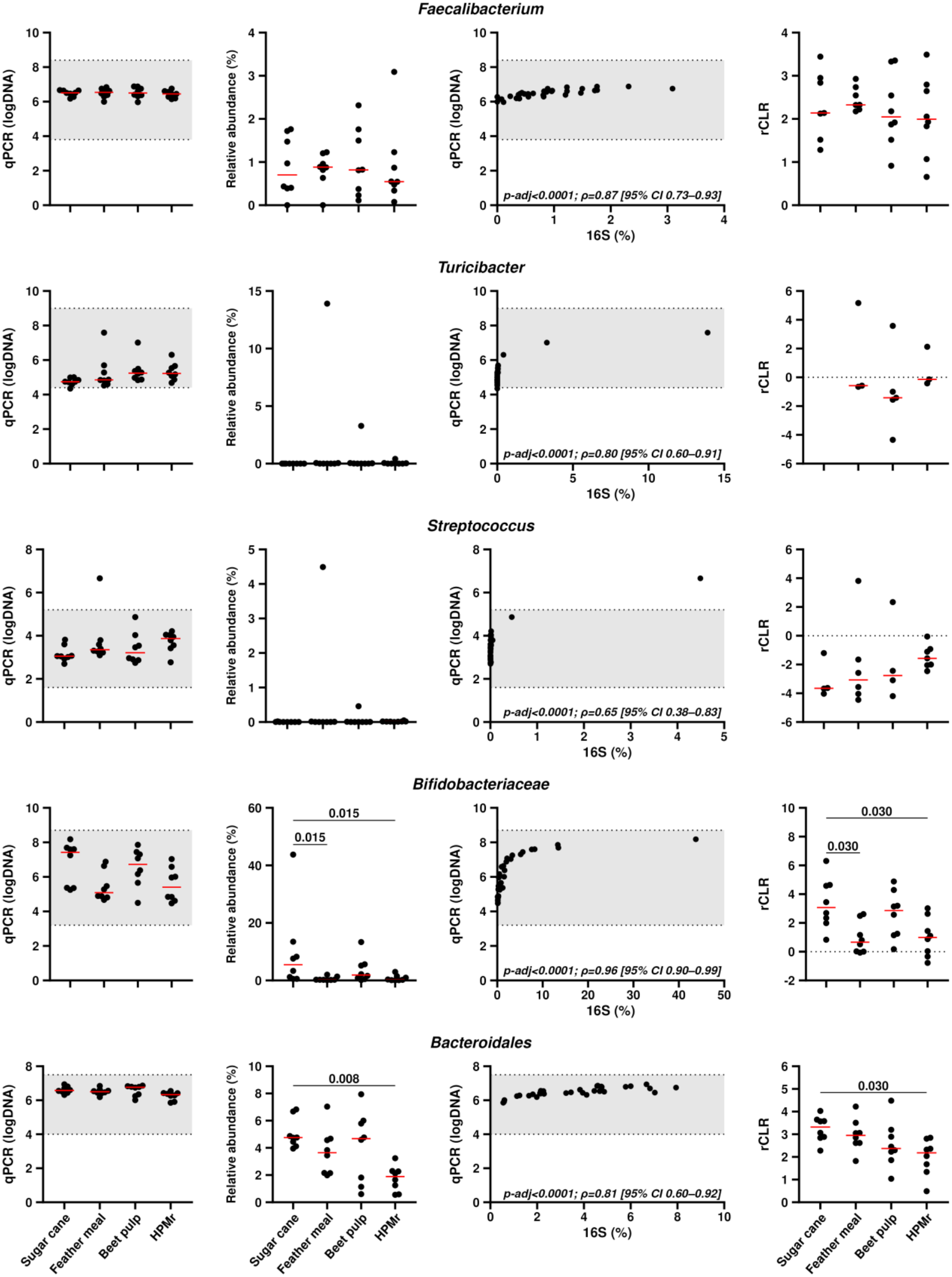
Core bacteria measured by targeted qPCR versus 16S rRNA in the feline nutrition cohort. Similar trends between groups were seen between 16S and qPCR assays, but detection rates varied notably between methods. qPCR had measurements for all displayed core bacteria while 16S failed to detect them in many samples. Thirty-two fecal samples from healthy colony cats in Brazil fed diets containing sugar cane, beet pulp, feather meal, or poultry co-product hydrolyzed meal residue (HPMr) were compared by 16S and qPCR. For each taxon (*Faecalibacterium*, *Turicibacter*, *Streptococcus*, Bifidobacteriaceae, and Bacteroidales), panels show, left to right: qPCR abundance (logDNA/10 ng) grouped by diet, with the healthy feline reference interval shaded gray; 16S relative abundance (%) grouped by diet; correlations between qPCR log DNA and 16S relative abundance (Spearman rho with 95% CI); and rCLR-transformed 16S abundance by diet.

### 2.3 Shallow shotgun sequencing incompletely detects core bacteria across healthy dogs and dogs with acute diarrhea

The shallow metagenomics (MGX) vs qPCR comparison included 46 samples: 31 healthy dogs and 15 dogs with uncomplicated acute diarrhea, some of which were part of previously published studies [28–30]. All evaluated animals were pet dogs, living in different households and fed different diets. Samples were sequenced at 5.8 ± 2.3 million reads per sample after quality control (shallow MGX). The same DNA aliquots were used for qPCR assays for 10 core bacterial taxa. Similar results as for 16S rRNA gene sequencing were obtained, as overall directions of measurements correlated between both methods (Supplementary Table S1; Spearman rho, range 0.41-0.89, p-adj ≤ 0.005). qPCR detected all targeted taxa in all samples, with the healthy dogs mostly within reference intervals (Figure 4). In contrast, shallow MGX detected *Faecalibacterium* in only 11/46 samples (23.9%), *Turicibacter* in 11/46 (23.9%), and *Streptococcus* in 16/46 (34.8%). The discrepancy for *Faecalibacterium* was particularly notable (Figure 4). Sequencing detected it in only 10/31 healthy and 1/15 acute-diarrhea dogs; the median relative abundance was zero in both groups giving a vastly different interpretation compared to qPCR.

**Figure 4.**
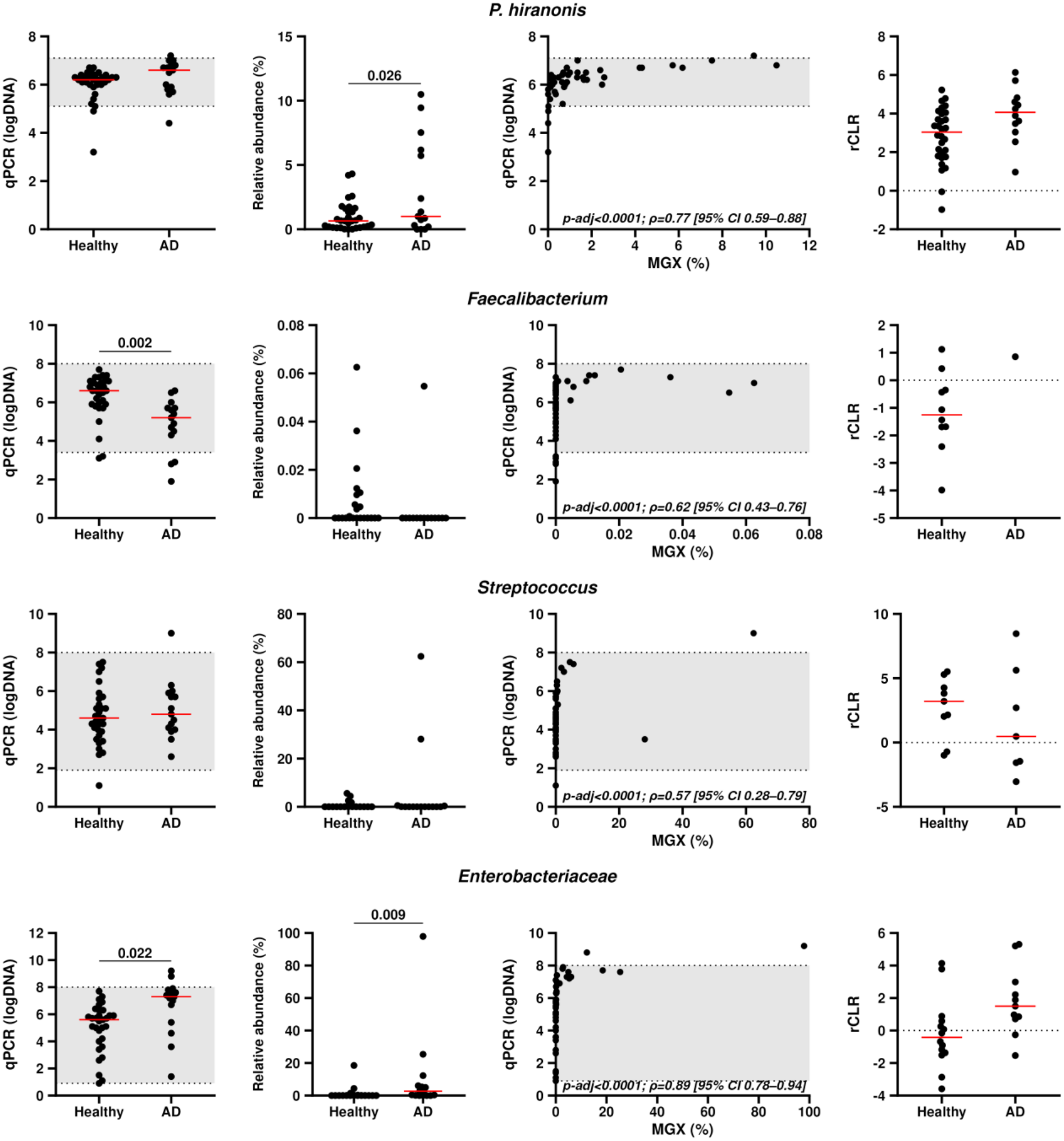
Core bacteria measured by targeted qPCR versus shallow metagenomics in the acute diarrhea cohort. Similar trends in core bacteria were observed between shallow shotgun metagenomics and qPCR measurements. However, analytical sensitivity differed between methods. MGX relative abundances also varied widely while qPCR measured core bacteria mostly within reference intervals. Fifteen dogs with acute diarrhea (AD) and 31 healthy dogs (HC) were profiled by shallow shotgun metagenomics (5.8 ± 2.3 million reads per sample after quality control) and qPCR. For each taxon (*P. hiranonis*, *Faecalibacterium*, *Streptococcus*, and Enterobacteriaceae), panels show, left to right: qPCR abundance (logDNA/10 ng) by group, with the healthy canine reference interval shaded gray; MGX relative abundance (%) by group; correlations between qPCR log DNA and MGX relative abundance (Spearman rho with 95% CI); and rCLR-transformed MGX abundance by group.

Enterobacteriaceae also showed a wide distribution on MGX, ranging from 0 to 97.9%, with a median relative abundance of only 0.034% across all dogs. All 31 healthy dogs had qPCR measurements within the reference interval, whereas shallow MGX detected Enterobacteriaceae in only 14/31 samples.

Shallow MGX often revealed zero-inflated data or undetectable values in some samples (Supplementary Tables S3, S4, and S5). This limited the utility of rCLR transformation, as for example, MGX detected *Faecalibacterium* in only one dog in the acute diarrhea group (Figure 4).

### 2.4 Deep shotgun sequencing incompletely detects core bacteria across healthy dogs and dogs with chronic enteropathy

We next compared core taxa on deep MGX *vs.* targeted qPCR in a cohort of healthy pet dogs and pet dogs with chronic enteropathy (CE). The whole cohort included 193 fecal samples from 56 dogs with CE and 34 healthy dogs, spanning previously reported studies across Sweden, Italy, and USA. These included baseline samples before treatment, as well as samples obtained after fecal microbiota transplantation or treatment with bile acid sequestrants [31–33].

We first examined a subset of 41 samples, comprising 25 dogs with CE and 16 healthy dogs, with an expanded qPCR panel for 16 core taxa and deep shotgun MGX at approximately 26.5 million reads per sample, both performed on the same DNA aliquot. Overall directions correlated for abundances measured by qPCR and deep shotgun MGX (Supplementary Table S1; Spearman *rho*, range 0.44–0.93, p-adj < 0.005). Despite the greater sequencing depth in deep MGX, several core bacteria often remained undetected (Figure 5). *Faecalibacterium* was detected in 15/41 samples (36.6%), *Turicibacter* in 24/41 (58.5%), and *Streptococcus* in 31/41 (75.6%), while qPCR detected these taxa in all 41 samples.

**Figure 5.**
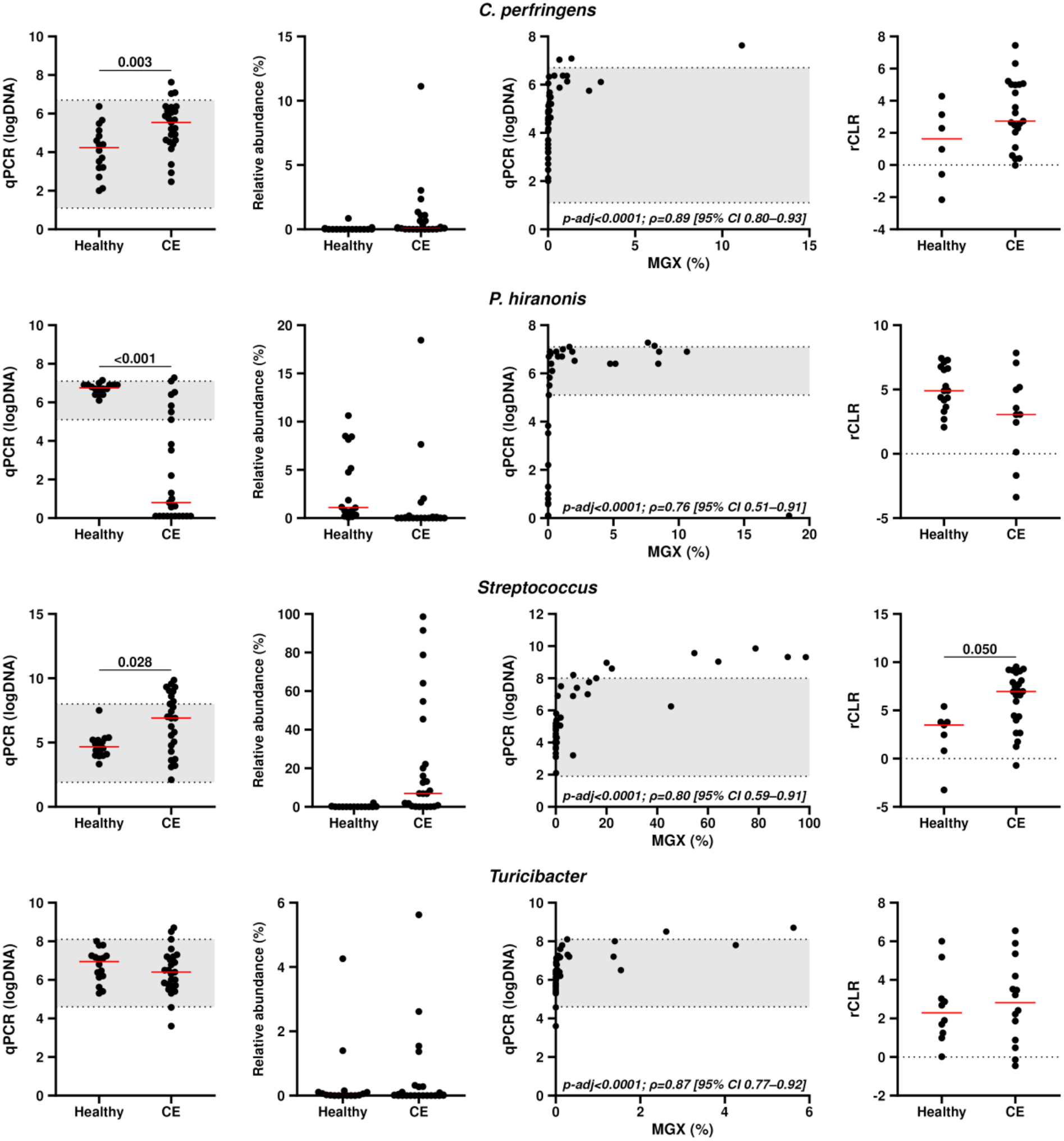
Core bacteria measured by targeted qPCR versus deep metagenomics in the chronic enteropathy cohort subset. Similar to shallow metagenomics, trends between groups were observed between deep metagenomics and qPCR measurements for core bacteria. Despite increased sequencing depth, detection rate for core bacteria was still lower in deep metagenomics compared to qPCR. Twenty-five dogs with CE and 16 HC dogs were profiled by deep MGX (median 26.5 million reads per sample) and qPCR. For each taxon (*C. perfringens*, *P. hiranonis*, *Streptococcus*, and *Turicibacter*), panels show, left to right: qPCR abundance (logDNA/10 ng) by group, with the healthy canine reference interval shaded gray; MGX relative abundance (%) by group; correlations between qPCR log DNA and MGX relative abundance (Spearman rho with 95% CI); and rCLR-transformed MGX abundance by group.

Also in this cohort, a bloom of *Streptococcus* was evident across individual dogs with CE, with MGX relative abundance ranging from 0 to 98.6% (CE median 6.90%), while in many healthy dogs it remained either undetected or close to zero (Figure 5). *Faecalibacterium* illustrated another limitation of MGX: while qPCR detected it in all dogs, MGX medians were 0.002% in healthy dogs and zero in dogs with CE. Only 4/25 CE samples had a nonzero MGX measurement for this taxon.

### 2.5 Comparison of functionally important core bacteria across healthy animals

To evaluate how sequencing-based relative percentages and qPCR-based absolute quantification detect functionally important core bacteria, and to determine the comparability across studies, we first summarized the presence of *P. hiranonis* in all healthy samples from the above-described method-comparison cohorts (Figure 6a-b). *P. hiranonis* is a well-described keystone species in dogs and cats, as it is the predominant converter of primary into secondary unconjugated bile acids. qPCR detected it in all 127 samples, with all 32 feline and 93/95 canine samples within the respective qPCR-based laboratory-specific reference intervals. Importantly, these healthy samples were from dogs and cats living in different countries, and despite the geographical differences, the qPCR values fit the previously established reference interval. In contrast, the different sequencing methods recovered *P. hiranonis* heterogeneously. *P. hiranonis* was recovered by shallow MGX in 30/31 and by deep MGX in 16/16 healthy dogs but showing wide ranges (0% to 10.6%) (Supplementary Table S1). At the species level, 16S using the SILVA 138.2 database did not detect it in any healthy dog or cat, a known limitation of 16S rRNA gene sequencing in resolving taxa below the genus level. If the 16S data were assigned at the genus level to *Peptoclostridium*, to which *P. hiranonis*-like sequences may be assigned in SILVA 138.2 [34], then it was detected in all healthy dogs and cats. However, the reported relative percentages ranged widely, between 0.8 and 76.1% in dogs. Using a more recent SILVA 144 release resulted in the 16S data being assigned to *Peptacetobacter* at the genus level, though relative abundance measurements remained similar (Supplementary Figure S1). In shotgun metagenomics (MGX), *Peptoclostridium* was not detected, but *Peptacetobacter* was.

**Figure 6.**
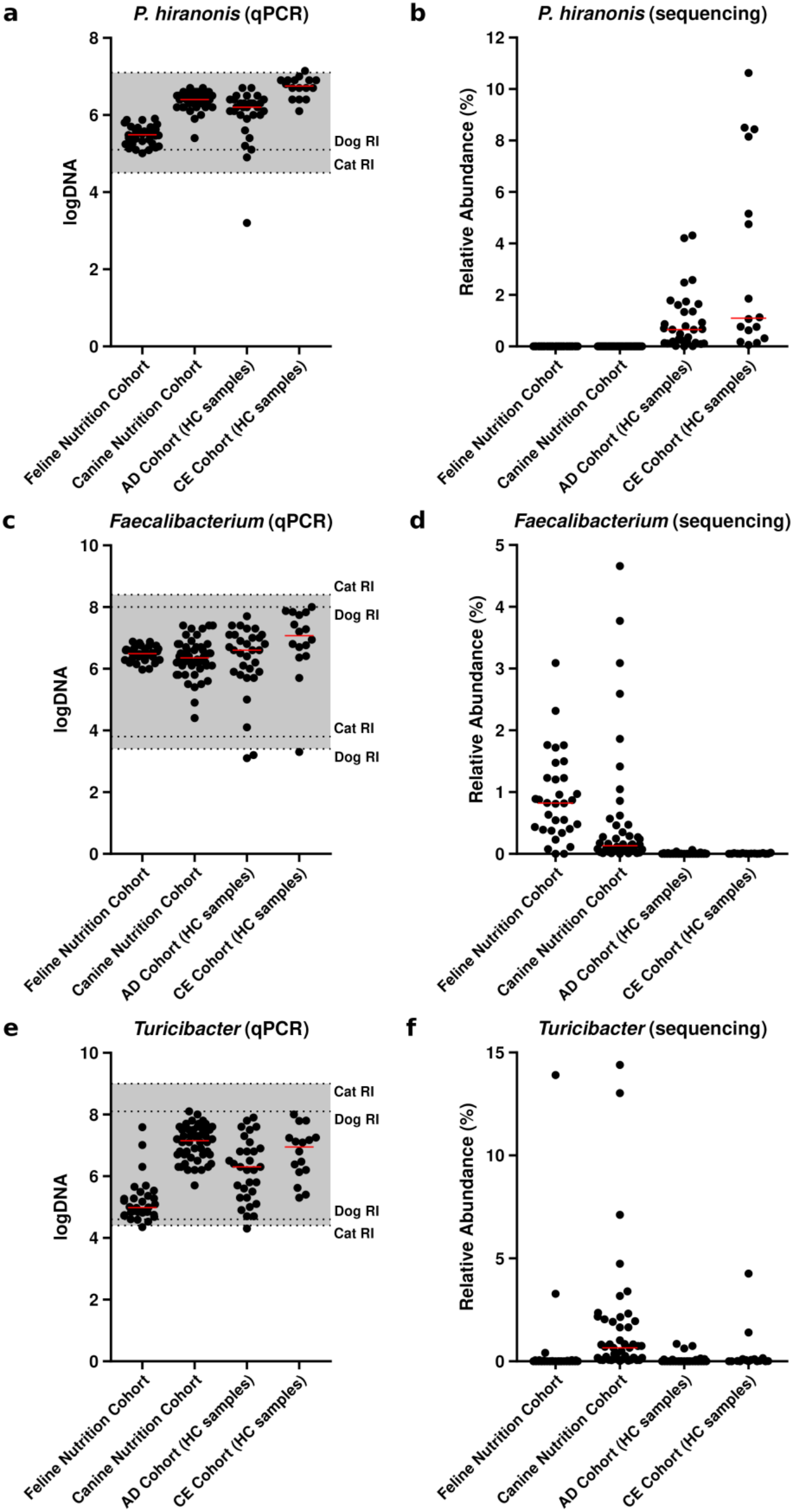
Detection of core bacteria differs systematically between qPCR and sequencing in healthy animals across cohorts. Cross-cohort comparison of *Peptacetobacter hiranonis*, *Faecalibacterium*, and *Turicibacter* measured by qPCR and sequencing in healthy samples only (n = 127). Diseased dogs from the AD and CE cohorts are excluded. The gray band spans the canine and feline healthy reference intervals, and dotted lines mark each limit (Dog RI, Cat RI). (a) *P. hiranonis* by qPCR was detected in every healthy sample (127/127). Values fell within the species-specific reference interval in all but two dogs. (b) *P. hiranonis* was not detected at the species level with SILVA 138.2 in the 16S feline and canine nutrition cohorts. With metagenomics it was detected in 30/31 samples measured with shallow MGX and 16/16 samples measured with deep MGX. In the 16S cohorts, these reads are assigned to the genus *Peptoclostridium* (SILVA 138.2), shown in Supplementary Figure S1. (c) *Faecalibacterium* by qPCR was detected in every healthy sample. (d) *Faecalibacterium* was detected in 77/80 samples measured with 16S but in only 10/31 samples measured by shallow MGX and 11/16 samples measured by deep MGX. Samples that were detected in MGX were heavily zero-inflated. (e) *Turicibacter* by qPCR was detected in every healthy sample. (f) *Turicibacter* by sequencing was detected in all canine nutrition samples (48/48) by 16S, but in only 11/32 feline samples by 16S, 8/31 samples measured by shallow MGX, and 10/16 measured by deep MGX.

*Turicibacter* provided another example of inconsistent detection. qPCR detected it in every healthy animal, while 16S sequencing detected it in 48/48 healthy dogs in the canine nutrition cohort, 11/32 healthy cats in the feline nutrition cohort, 8/31 healthy dogs by shallow-MGX, and 10/16 healthy dogs by deep-MGX (Figure 6e-f). Finally, the important health-associated bacterium *Faecalibacterium* showed similar results. On qPCR, it was present in all healthy dogs and cats. On 16S, it was present in 30/32 healthy cats and 47/48 healthy dogs. On MGX, it was less frequently detected: 10/31 healthy dogs by shallow MGX, and 11/16 by deep MGX (Figure 6c-d). Importantly, even though MGX detected it in some animals, the reported relative abundances were very low, with a maximum value reported of 0.06% (Supplementary Table S1).

Thus, these results illustrate how the same core taxa can be consistently measured across healthy animals and studies by targeted qPCR, allowing us to define reference intervals for core bacteria, and making the results comparable to previously published studies using the same assay. However, in untargeted sequencing, these taxa were inconsistently detected, limiting comparisons across studies.

### 2.6 A qPCR-based machine learning model parallels microbiome shifts observed by metagenomic sequencing

The previously developed Dysbiosis Index (DI) is a machine-learning model based on seven core bacterial taxa measured by targeted qPCR. Previous studies have shown that the DI reflects the magnitude of microbiome shifts measured by 16S rRNA gene sequencing and metagenomics across several health conditions [15,25,33]. Here, we confirmed this relationship across the CE cohort analyzed by deep MGX. The analysis included 193 fecal samples: 159 samples from dogs with CE, collected at baseline or after treatment, and 34 samples from healthy dogs at one timepoint. Higher DI values, representing significant microbial shifts, were associated with lower Shannon diversity (Spearman’s rho = −0.45, 95% CI −0.55 to −0.32, p < 0.0001; Figure 7c). In the full cohort (baseline and follow-up samples), based on Bray-Curtis ordinations, samples with higher DI values shifted progressively away from samples with a normal DI. This gradient was strongly associated with MGX-based community composition (envfit R² = 0.70, p = 0.0001; Figure 7a). Thus, increasing qPCR-based DI values corresponded with increasingly altered MGX-based microbiome composition. Results were similar in the 92 baseline samples (rho = −0.41, p < 0.0001; envfit R² = 0.75, p = 0.0001).

**Figure 7.**
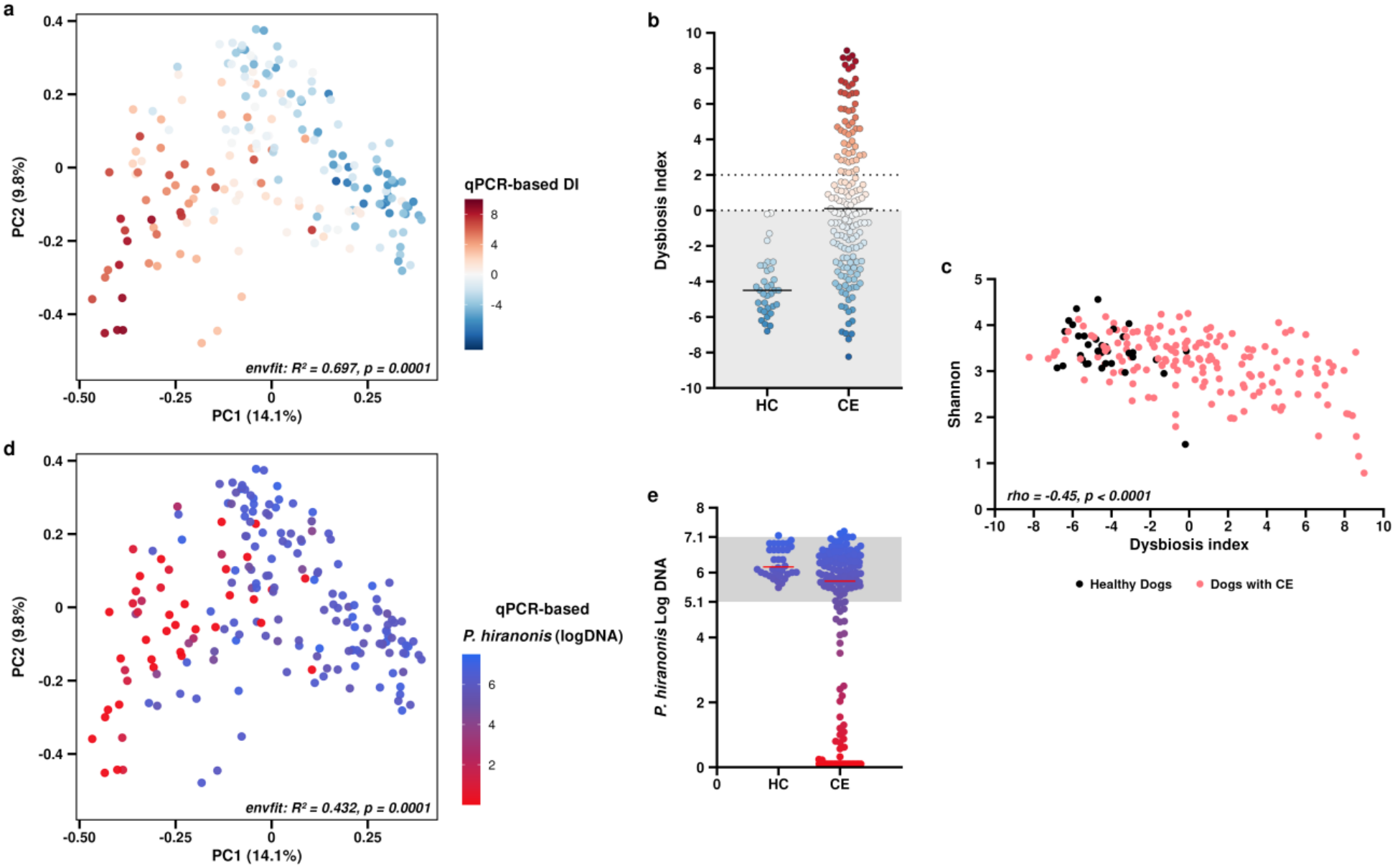
A qPCR-based machine learning model and core bacteria parallel microbiome shifts observed by metagenomic sequencing. The qPCR-based canine dysbiosis index (DI), based on seven core bacterial taxa, was compared with deep MGX community composition in the full CE cohort. (a) Bray-Curtis community plot of the full CE cohort (34 HC, 159 CE samples) colored by DI shows strong association with magnitude of MGX composition shift (envfit R² = 0.70, p = 0.0001). (b) qPCR-based canine dysbiosis index between 34 HC and 159 CE samples, color coded by index value. (c) Higher DI values, representing significant microbial shifts, were associated with lower Shannon diversity (rho = −0.45, 95% CI −0.55 to −0.32, p < 0.0001). (d) Bray-Curtis community plot of the full CE cohort colored by qPCR-based *P. hiranonis* logDNA abundance shows association with MGX composition (envfit R² = 0.43, p = 0.0001). (e) qPCR-based *P. hiranonis* logDNA abundance between 34 HC and 159 CE samples, color coded by *P. hiranonis* logDNA abundance.

To further examine this gradient, samples were grouped by the current DI classification. Samples with a DI < 0 and all seven bacterial taxa within their reference intervals were classified as normal DI. Samples with a DI < 0 but at least one taxon outside its reference interval were classified as minor shift. Samples with a DI > 0 were divided into intervals of two: 0–2, 2–4, 4–6, 6–8, and 8–10. Each group differed significantly from the normal-DI group based on Bray-Curtis distances (PERMANOVA adj-p ≤ 0.003). Effect sizes increased across the DI categories, with the greatest difference observed between samples with a DI of 8–10 and those with a normal DI (PERMANOVA R² = 0.15; ANOSIM R = 0.89; Supplementary Table S6).

Differential abundance analysis further supported the community-level differences represented by the DI. This analysis directly compared all samples with a DI > 0 against all samples with a DI < 0, including both the normal and minor-shift classifications. Among the taxa that passed the abundance and prevalence filters, 82 of 96 genera (85%) and 136 of 159 species (86%) differed in abundance or prevalence between the two DI groups (Supplementary Table S7).

Eight core bacterial taxa not included in the DI also correlated with DI values: Bifidobacteriaceae, Bacteroidales*, C. perfringens, Enterococcus, Lactobacillus+Ligilactobacillus,* Oscillospiraceae, *Collinsella,* and *Megamonas* (Spearman adj-p < 0.01; Supplementary Table S8). This further indicates that the seven taxa included in the DI are predictors of overall shifts in the microbiome and once the DI increases, other taxa co-correlate.

The qPCR abundance of *P. hiranonis* alone was also a strong predictor for overall shifts in MGX-based community composition. Previous studies have shown that depletion of this bile acid-converting bacterium below approximately 4 logDNA is associated with increased unconjugated primary bile acid concentrations, and the change in bile acids has a strong influence on overall microbiome composition [20]. In both the baseline and full-cohort PCoA ordinations, dogs with *P. hiranonis* abundances within the qPCR-based reference interval clustered with samples having a normal DI. Samples with lower *P. hiranonis* abundances shifted away along the MGX-based Bray-Curtis ordination (envfit R² = 0.43, p = 0.0001; Figure 7d). However, the *P. hiranonis* gradient was less aligned with the first two ordination axes than the seven-taxon DI (envfit R² = 0.43 vs. 0.70). This indicates that while *P. hiranonis* alone is a predictor of overall shifts, the severity of the shifts is better reflected by the combination of all 7 taxa included in the DI.

Together, these results show that the qPCR-based DI, which uses results obtained from independently measured targeted qPCR assays and compares them to a previously established training set, corresponds with community composition measured by deep MGX. Increasing DI values consistently identified samples with progressively greater shifts in sequencing-based Bray–Curtis composition.

### 2.7 The Dysbiosis Index correlates with changes in fecal bile acid and short-chain fatty acid concentrations

In the subset of 25 dogs with CE and 16 healthy dogs used for method comparison above, we also measured fecal bacterial metabolites using targeted metabolomics assays for bile acids and short-chain fatty acids. Higher DI values were associated with significantly lower propionic, isobutyric, isovaleric, and valeric acid (Spearman, p-adj < 0.05) (Figure 8d). As in previous studies [20,23], *P. hiranonis* qPCR abundance correlated with secondary unconjugated bile acid percentage, which was calculated as the sum of deoxycholic acid and lithocholic acid as a proportion of the total sum of cholic acid, chenodeoxycholic acid, deoxycholic acid, and lithocholic acid (Spearman’s rho = 0.77, *n* = 41; Figure 8c). While the relative abundances obtained from the MGX data were also associated with secondary bile acid percentage (rho = 0.69, n = 41), the range of *P. hiranonis* abundances between healthy and CE dogs was highly overlapping, not allowing us to define a normal range on sequencing or compare it with other published studies. In contrast, the qPCR measurement showed that all healthy dogs were within the qPCR-based reference interval, and also allowed comparison with the previously described approximate functional cutoff of 4 log DNA [20]. Samples below this cutoff had a median secondary bile acid percentage of 1.5% (range 0–11%; n = 18), compared with 97% above or at the cutoff (range 1–99%; n = 23). The corresponding Bray-Curtis ordinations show how low *P. hiranonis* abundances and reduced secondary bile acid percentages relate to community composition, as samples with decreased qPCR-based abundance and decreased secondary bile acid percentages clustered away (*P. hiranonis* < 4 versus ≥ 4 logDNA: PERMANOVA R² = 0.09, ANOSIM R = 0.42; secondary bile acids < 50% versus ≥ 50%: PERMANOVA R² = 0.10, ANOSIM R = 0.45; p = 0.001; Figure 8a-b).

**Figure 8.**
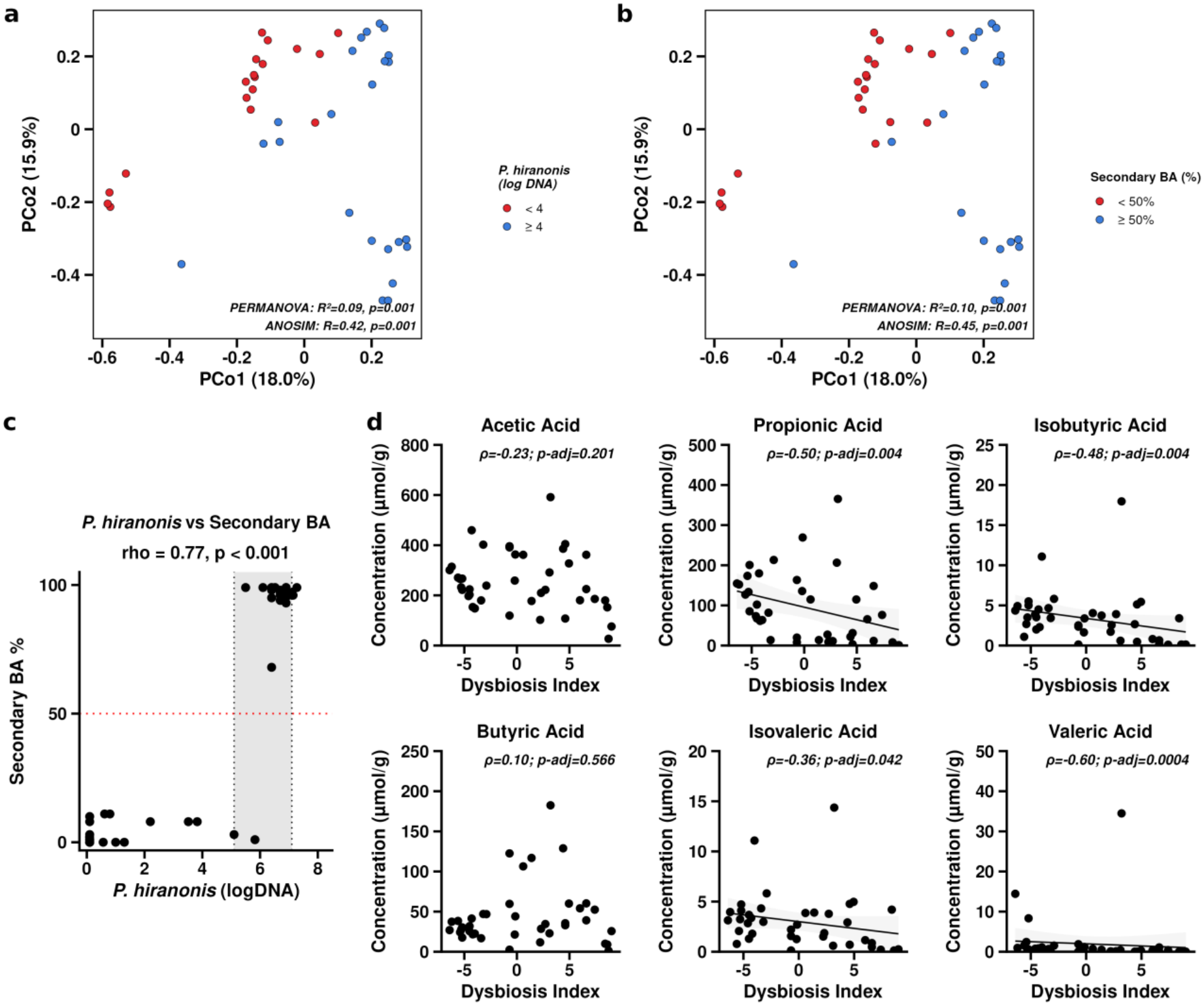
Targeted fecal metabolites correlate with qPCR-measured core bacteria and the DI. (a) Bray-Curtis community plot of CE cohort subset (16 HC and 25 CE samples) colored by *P. hiranonis* logDNA abundance of <4 logDNA versus ≥4 logDNA, a cutoff shown to be consistent with bile acid conversion ability [20]. (b) Bray-Curtis community plot of CE cohort subset colored by secondary bile acid percentage of <50% versus ≥50%. (c) Spearman rank correlation between *P. hiranonis* logDNA measured by qPCR and secondary bile acid percentage. The gray band indicates the canine qPCR reference interval for *P. hiranonis* and the red dotted line marks 50% secondary bile acids. (d) Spearman rank correlations between the DI and short- and branched-chain fatty acids.

Together, these measurements confirm the previously established relationship between *P. hiranonis* and bile acid conversion and show broader changes in fecal metabolites such as SCFAs with an increased dysbiosis index. Therefore, qPCR provides an independent abundance measurement that can be interpreted against an existing functional cutoff used in other published studies, and results illustrate that decreased absolute abundance of *P. hiranonis* is associated with abnormal unconjugated bile acid conversion and this leads to a predictable shift in the microbiome as measured by MGX.

## 3 Discussion

We compared detection rates between qPCR and NGS for established core bacteria in fecal samples of dogs and cats living under various conditions (pet vs research colonies), living in different countries, and across healthy and intestinal disease states. Furthermore, we used a previously developed machine learning model that consists of a limited set of core taxa, each measured independently by targeted qPCR, to compare against the microbiome shifts as determined by NGS.

Overall, across all analyzed cohorts, both sequencing methods had lower analytical sensitivity for measured bacteria compared to targeted qPCR assays. Furthermore, the presence, abundance, and taxonomic identity of core bacteria were reported differently depending on the sequencing method (Figure 6; Supplementary Table S2). Both approaches showed significant correlations and indicated shifts in the same directions. With the exception of the potential pathobiont *C. perfringens*, which was not detected in some healthy animals, qPCR detected all other measured core bacteria in all healthy animals with absolute abundances that fell mostly within previously established reference intervals, independent of geographic region, diet type, and living environment.

For example, targeted qPCR assays detected *P. hiranonis, Faecalibacterium, Turicibacter,* and Bifidobacteriaceae in every healthy animal measured across the four cohorts. In contrast, detection by sequencing (16S or MGX) varied between methods and taxonomic reference databases. The 16S rRNA gene V4 approach used for the nutrition cohorts did not identify *P. hiranonis* at the species level with the SILVA 138.2 database in any dog (0/48) or cat (0/32). Depending on the taxonomic databases used, identification of *P. hiranonis* also differed at the genus level when measured by 16S sequencing. Using the SILVA 138.2 taxonomic database resulted in no sequences being identified as *Peptacetobacter*, but instead as *Peptoclostridium*. In line with our findings, the potential for *Peptoclostridium* to be a misannotation of *Peptacetobacter hiranonis* in SILVA 138.2 has been discussed previously [34,35]. Updating the taxonomic database to the recently released SILVA 144 supported this, as the same bioinformatics pipeline but using SILVA 144 instead of the 138.2 database classified these ASVs as *Peptacetobacter* (Supplementary Figure S1). This discrepancy between studies that use different sequencing platforms and/or databases further highlights the challenges of comparing sequencing results across studies.

Shotgun metagenomics, used in the canine AD and CE cohorts, detected *P. hiranonis* at the species level in 46/47 healthy dogs, but with many samples close to zero. On the other hand, this reference-based method had lower analytical sensitivity for other core bacteria. MetaPhlAn 4 detected *Faecalibacterium* in only 32% and 69% of healthy dogs in the AD and CE cohorts, respectively. The qPCR, however, detected it in every sample and 16S sequencing detected it in 98% of dogs and 94% of cats in the healthy nutrition cohorts. Other studies using MetaPhlAn 4 reference-based profiling for canine and feline metagenomes also found limited detection of *Faecalibacterium* [36]. A study profiling fecal metagenomes of humans, dogs, and cats across 22 datasets with MetaPhlAn 4 found that the most prevalent *Faecalibacterium prausnitzii* SGB was detected in at most 0.3% of dogs, 23% of cats, and 85% of humans [36]. Together, these results show that the sequencing method, bioinformatics pipeline, and the reference database affect the final taxonomic profile, which complicates comparisons across studies. Sequencing also underestimates the presence of taxa and a core microbiome across individuals. Targeted qPCR, however, reports the presence of these core bacteria consistently across cohorts and their distribution is consistent across geographic locations.

In addition to limited analytical sensitivity, our study highlights another major limitation of sequencing data, as some samples in the sequencing-based profiles were dominated by a single taxon, while the same taxon was undetected or near-zero in most of the other samples from the same cohort. This dominance of single taxa was evident in 16S and MGX, indicating that this is not solely due to a primer bias in 16S, but more likely a limitation of the compositionality (i.e., relative abundances) of sequencing data. This was especially the case for the genus *Streptococcus*. Across all four cohorts, *Streptococcus* remained undetected in 31% of samples using 16S or 46% of samples using MGX, while targeted qPCR detected *Streptococcus* in all samples. Furthermore, regardless of NGS method used (16S or MGX), some samples had very high relative abundances of *Streptococcus*. In the healthy canine nutrition cohort (16S), three samples had relative abundances of *Streptococcus* between 75–93%, while in the canine CE cohort subset (MGX), four samples from dogs with CE had relative abundances of 64–99% (Figures 1 and 5). These relative abundance profiles dominated by a single bacterium likely affect the measured abundances of other bacteria [6]. For example, based on sequencing, *Streptococcus* in healthy dogs ranged between 0 and 93% (Figure 1). However, since targeted qPCR demonstrated that every healthy dog had *Streptococcus*, the 0% obtained for some dogs on sequencing was demonstrably incorrect, and it is biologically unlikely that some healthy dogs could harbor up to 93% of just this taxon. This dominance of single taxa, especially *Streptococcus* but also others, is quite common across published datasets. Like our results, many sequencing-based studies show similar domination of single taxa (>50% relative abundance) in individuals. For example, in one nutrition study performed in healthy dogs, Proteobacteria ranged between 0% and close to 100% across healthy dogs, while in another nutrition study *Bifidobacterium pseudolongum* ranged from 0.04% to 44% within healthy colony dogs at a baseline timepoint [37,38]. A recent study assessing the temporal variability of the fecal microbiome in healthy dogs using full-length 16S sequencing found similar large variation in the relative abundances of *Streptococcus* both within and between healthy dogs sampled regularly over 1-2 years [39]. In that study, the relative abundance of *Streptococcus lutetiensis* ranged between 0% and up to approximately 80% in individual healthy dogs when sampled over time [39]. Similar results were found for other taxa, as *P. hiranonis* ranged between 0% and approximately 40%, and *Megamonas funiformis* between 0% and approximately 80% within individual dogs over time [39]. However, this high variability in taxa, ranging between undetected and very high relative abundance, is not evident when these core bacteria are measured by targeted methods. Studies using qPCR found these taxa to be always present in healthy dogs from 8 weeks of age and within reference intervals [22,23]. Similarly, these taxa were always detected in healthy cats over time when assessed by qPCR [40].

This large variation and domination of single taxa in sequencing studies complicates the interpretation of relative abundance measurements, as these taxonomic shifts can be an artifact of compositional analyses [41]. As such, an increase in a highly variable bacterium like *Streptococcus* may artificially affect the abundances of other core bacteria when measured by untargeted methods. Transformations applied to relative abundances, such as rCLR, are recommended for compositional data and allow for better visualization and more appropriate statistics [6,8,9,19]. The strategy helps to center bacterial abundances onto a common scale within studies. However, this approach cannot account for limited analytical sensitivity, as some bacteria may remain undetected by sequencing, although their presence can be confirmed by a targeted method, as demonstrated by our study. Furthermore, rCLR transformations do not create truly independent measurements, and the actual rCLR values are only applicable within the study and cannot be directly compared across studies. For example, while *Faecalibacterium* was measurable with qPCR in every sample in the current study, NGS was not able to detect it in 38% (64/167) of samples. A standard rCLR transformation cannot recover a zero-abundance measurement, therefore this transformation, though useful for statistical analysis and hypothesis-generating discovery, does not address the limited analytical sensitivity, and with many falsely missing values this may lead to inaccurate data interpretation.

The major advantage of using targeted assays, such as qPCR but also other targeted methods, is the improved analytical sensitivity and comparability of data across studies and for individuals, when the same targeted assays are used. As qPCR assays are independent, they can be individually validated for their analytical reproducibility, standard curves can be created, total abundance calculated, and reference intervals established for the targeted bacteria. Independent assays also make it easier to identify and correct technical issues that arise in their performance. The limitations of targeted assays are that targets need to be previously established. However, once these have been identified using untargeted hypothesis-generating sequencing approaches, these targets can then be easily validated and measured by a targeted assay.

The second study aim was to assess how a previously developed and validated machine learning model, the dysbiosis index (DI), correlates with shifts measured in the total microbial community by deep MGX in an independent cohort [42,43]. The DI incorporates 7 core bacteria, each quantified by independent and targeted qPCR-based assays, and the abundances are used to calculate the DI, by comparing results across a previously established training set [42,43]. Also in this study, the DI was able to quantify increasing changes in overall microbiome communities, from minor changes to significant dysbiosis, with increasing DI showing increasing R-values for Bray-Curtis distances in both PERMANOVA and ANOSIM (Supplementary Table S6). This is consistent with results of previous studies that demonstrated that the current DI classifications and the numerical increase in the DI correlate with NGS-based microbial shifts as seen in chronic enteropathies, after antibiotic usage and in myxomatous mitral valve disease [15,24,25,42–45]. Results also demonstrate that measuring a limited set of highly predictive taxa and building a machine learning model based on their absolute abundances can be a proxy for overall shifts in the microbiome. With increasing DI, many other bacteria co-correlated in their absolute abundances measured by qPCR and relative abundances measured by NGS (Supplementary Tables S7 and S8).

This highlights the usefulness of a machine learning model based on a limited set of independently measured core bacteria, and the utility to assess the severity of microbiome shifts in individual animals. For example, nutrition studies performed in healthy animals detected microbiome shifts in response to some dietary interventions, but changes in microbial taxa and the DI remained mostly within reference intervals [14,46,47]. In contrast, changes in chronic intestinal disease are more heterogeneous and individualized, and severe microbiome shifts as indicated by NGS and DI are linked to more pronounced changes in intestinal host and microbial function [24,45,48–50]. As in this study, a subset of animals with CE clustered closely with healthy animals, while another subset had increases in the DI paralleling the microbiome shifts observed on NGS. In line with this, recent studies highlight that in animals with CE, a more severe microbiome shift is associated with different clinical responses, for example, with short or no response to fecal microbiome transplantation or severe bile acid malabsorption [31–33,51,52].

Previous studies have shown that specific core bacteria and the magnitude of microbiome shifts correlate with altered microbial function, such as SCFA and bile acid metabolism [13,26,44,49,50]. Similarly, here, we observed, even in the small subset of animals with CE, that changes in core bacteria and DI correlated with changes in short-chain fatty acids and fecal unconjugated bile acids. The qPCR assay for *P. hiranonis* correlated with the percentages of unconjugated secondary bile acids, a finding observed in various previous studies of the canine and feline microbiome [20,42,53–55]. Furthermore, the ability of this taxon, when measured by qPCR, to act as a marker of total microbiome shift has been observed in previous studies, in which Bray-Curtis beta diversity profiles cluster based on low or high *P. hiranonis* abundances [25]. While *P. hiranonis* was detected in most healthy dogs with shotgun metagenomics, the relative abundances still ranged from 0% to 10.6% (Figure 6b), but qPCR detected almost all samples within a previously established reference interval for healthy dogs (Figure 6a). A previous qPCR threshold of 4 logDNA for unconjugated bile acid conversion has been established and confirmed in this study [20]. qPCR provides an independent abundance measurement that can be interpreted against an existing functional cutoff used in other published studies, and results illustrate that decreased absolute abundance of *P. hiranonis* is associated with abnormal unconjugated bile acid conversion and accompanies a predictable shift in the microbiome as measured by MGX.

This study has some limitations that need to be considered. This analysis made use of retrospective data and archived samples; as such, the number of qPCR targets and functional assays differed among cohorts. This study also did not directly compare various sequencing approaches using the same samples, and it did not explicitly investigate the influence of extraction, primer choice, library preparation strategy, sequencing depth, taxonomic database, and taxonomic assignment method on the analytical sensitivity for core bacteria in sequencing data. However, various previous studies already demonstrated that these factors influence the results of NGS, as laboratories report different results on the same samples [1–5]. Rather, the goal of this study was to demonstrate that independent and targeted assays allow the detection of core bacteria that often remain undetected using NGS. In addition, two DNA extraction kits were used in the CE cohort, and statistical analyses were therefore adjusted for extraction kit, as reported previously [56]. This study also did not evaluate alternative quantification approaches in NGS, such as spike-in standards or adjustments of relative abundances by total 16S rRNA gene copy numbers. However, while these approaches may be helpful to rescale detected taxa, they cannot correct taxa that remain undetected in NGS, despite being detected in the samples by qPCR.

Despite these limitations, our results show that sequencing-based methods have reduced analytical sensitivity for detecting core bacteria in the gut microbiome. This may lead to false interpretation, especially about the presence and changes in functionally important core taxa across studies and for individual animals in clinical settings. NGS methods remain important discovery tools capable of characterizing unknown communities and discovering new taxa of biological importance. However, ultimately targeted measurements, such as qPCR or other methods, are required to validate the findings, as is performed in other -omics datasets like proteomics and metabolomics.

## 4 Methods

### 4.1 Study Design (Dog Nutrition 16S Cohort)

The canine nutrition dataset included 48 naturally passed fecal samples from healthy research dogs in Brazil, with eight samples per diet group. The study evaluated the effects of diet composition and extrusion process conditions on metabolic and microbiome parameters. Dogs were fed one of six isonutrient diets for 21 days. Diets were based on 100% poultry by-product meal (PBM), 100% hydrolyzed poultry by-product meal (HPM), or a 50:50 blend of HPM and PBM (50HPM). Each was extruded at either controlled (C) or high (H) specific mechanical energy (SME), giving six diet groups: PBM-C, PBM-H, HPM-C, HPM-H, 50HPM-C, and 50HPM-H. Fecal samples were collected and analyzed at the end of the feeding period.

### 4.2 Study Design (Feline Nutrition 16S Cohort)

The feline nutrition dataset included 32 naturally passed fecal samples from 32 healthy research cats in Brazil. The study evaluated the effects of varied plant or animal fiber sources on clinical and microbiome parameters. Four isonutrient diets were tested, differing only in fiber source and either contained sugar cane (non-fermentable), beet pulp (fermentable), feather meal, or poultry co-product hydrolyzed meal residue (HPMr). In a block design, each diet was fed to 8 cats for 31 days, providing 8 experimental units per diet group.

### 4.3 Study Design (Canine Acute Diarrhea MGX Cohort)

The acute diarrhea cohort included fecal samples from previous studies [28–30]. Samples were used from 15 client-owned dogs with acute diarrhea (ages 1–12 years; median 4) and 31 healthy dogs (ages 1–13 years; median 4) from Germany, Brazil and the United States. Inclusion and exclusion criteria for acute-diarrhea dogs are described in the original prospective studies [28–30]. Briefly, dogs were at least 9 months old and had acute diarrhea lasting no longer than 5 days. Dogs were excluded if they exhibited signs inconsistent with uncomplicated disease, including severe hemorrhagic diarrhea, systemic inflammation or sepsis, severe illness, significant dehydration, or a need for hospitalization.

### 4.4 Study Design (Canine chronic enteropathy cohort)

The chronic enteropathy (CE) cohort comprised 193 fecal samples from dogs in Sweden, Italy, and the United States, including 159 samples from 56 dogs with CE and 34 samples from healthy dogs. One fecal sample was collected from each healthy dog. Of the 159 samples from dogs with CE, 58 were collected at baseline before treatment, whereas the remaining samples were collected after treatment with either fecal microbiota transplantation (FMT) or bile acid sequestrants, as reported previously [31–33]. Briefly, the cohort included privately owned dogs with refractory gastrointestinal signs, including diarrhea, vomiting, altered appetite, and weight loss. These dogs had failed to respond adequately to evidence-based treatments, including multiple appropriately conducted dietary trials, prebiotics, probiotics, immunosuppressive therapy, or combinations thereof. Dogs that had responded fully to corticosteroids were included if high daily doses associated with adverse effects were required to maintain reduced disease activity. Previous diagnostic testing included hematology, serum biochemistry, basal cortisol concentration, canine pancreatic lipase, canine trypsin-like immunoreactivity, cobalamin and folate concentrations, abdominal ultrasonography, fecal flotation, and the Giardia SNAP test.

A subset of 25 dogs with CE and 16 healthy dogs (total n = 41) was selected based on the availability of previously measured metabolite data (see below). One sample per dog was included. This subset was used to compare the detection rates of core taxa between qPCR and deep MGX and to assess correlations between the Dysbiosis Index (DI) and targeted fecal metabolomic measurements.

### 4.5 DNA Extraction and Targeted quantitative PCR assays

DNA was extracted from an aliquot of 200 mg (wet weight) of each fecal sample using the MagMAX CORE Nucleic Acid Purification Kit (Applied Biosystems, Foster City, California) with the Mechanical Lysis Module on a KingFisher Flex Purification System (Thermo Fisher Scientific, Waltham, Massachusetts), following the manufacturer’s instructions. In the CE cohort, a subset of samples was extracted with the DNeasy PowerSoil Pro Kit (Qiagen, Hilden, Germany), also following the manufacturer’s instructions. Extracted DNA concentrations were determined by spectrophotometry (NanoDrop 2000; Thermo Fisher Scientific) and normalized to 5 ng/µL. Because the extraction kit differed among samples in the CE cohort, it was included as a covariate in the group comparisons and community analyses of that cohort.

Targeted qPCR assays were performed for *Faecalibacterium, Turicibacter, Streptococcus,* Enterobacteriaceae*, Blautia, Fusobacterium, Peptacetobacter hiranonis,* Bifidobacteriaceae, Bacteroidales*, Clostridium perfringens, Enterococcus, Lactobacillus+Ligilactobacillus, Collinsella, Megamonas,* Oscillospiraceae, *Mediterraneibacter gnavus*, and total bacteria (universal 16S) as previously described [43,57–65]. The number of assays performed varied between cohorts (Supplementary Table S2) and detailed assay information is listed in Supplementary Table S9. qPCR abundances are expressed as logDNA per 10 ng of total DNA.

### 4.6 Dysbiosis Index

Briefly, the DI quantifies microbial shifts across a panel of 7 qPCR-based core bacterial taxa plus total bacteria (universal 16S rRNA gene target) and compares them to a previously established training set. The canine DI is calculated using qPCR assays for *Faecalibacterium, Turicibacter, Blautia, Fusobacterium, P. hiranonis, Streptococcus,* Enterobacteriaceae, and total bacteria [42]. The feline DI is calculated using qPCR assays for *Faecalibacterium, Turicibacter,* Bifidobacteriaceae, Bacteroidales*, P. hiranonis, Streptococcus,* Enterobacteriaceae, and total bacteria [43].

### 4.7 16S rRNA gene Sequencing

Fecal samples from the canine and feline nutrition datasets were sent for 16S rRNA gene sequencing of the V4 region at MR DNA (www.mrdnalab.com, Shallowater, TX, USA). A single-step 30-cycle PCR using the HotStarTaq Plus Master Mix Kit (Qiagen) was performed under the following conditions: 95°C for 5 minutes, followed by 30 cycles of 95°C for 30 seconds, 53°C for 40 seconds, and 72°C for 1 minute, after which a final elongation step at 72°C for 10 minutes was performed. Amplification targeted the V4 region of the bacterial 16S rRNA gene using primers 515F (5′-GTGCCAGCMGCCGCGGTAA-3′) and 806R (5′-GGACTACVSGGGTATCTAAT-3′). After amplification, PCR products were visualized on a 2% agarose gel to assess amplification success and band intensities. Samples were multiplexed using unique dual indices and pooled in equal proportions based on molecular weight and DNA concentration. Pooled samples were purified using calibrated Ampure XP beads, and the pooled and purified PCR product was used to prepare an Illumina DNA library. Sequencing was performed on an Illumina NovaSeq 6000, following the manufacturer’s guidelines.

### 4.8 Shallow Shotgun Metagenomic Sequencing

Fecal samples from the canine AD cohort were sequenced using a shallow shotgun metagenomic approach. DNA libraries were prepared using the Nextera XT DNA Library Preparation Kit (Illumina Inc., San Diego, CA, USA) and pooled. SPRI bead purification and concentration were then performed with SpeedBeads Magnetic Carboxylate-Modified Particles (Cytiva Life Sciences, Marlborough, MA, USA), and pooled libraries were denatured with NaOH, diluted, and spiked with 2% PhiX. Libraries were sequenced on an Illumina NovaSeq 6000 with a 2×150 flow cell, targeting a median of 2 million read pairs, at the Diversigen laboratory (now DNAGenotek; New Brighton, MN).

### 4.9 Deep Shotgun Metagenomic Sequencing

Fecal samples from the canine CE cohort were assessed with a deeper shotgun metagenomics approach. Isolated DNA was quantified using a Qubit Flex fluorometer and a Qubit™ dsDNA HS Assay Kit (Thermo Fisher Scientific). DNA libraries were prepared using the Watchmaker DNA Library Prep Kit (7K0019-1K). Genomic DNA was fragmented using a mastermix of Watchmaker Frag/AT Buffer and Frag/AT EnzymeMix. IDT xGen UDI Primers and IDT Stubby Adapters were added to each sample, followed by 7 cycles of PCR to construct the DNA libraries. The final DNA libraries were purified using CleanNGS magnetic beads (CleanNA) and eluted in nuclease-free water. Following elution, the libraries were quantified using the Qubit™ fluorometer dsDNA HS Assay Kit. Libraries were then circularized using the Element Adept library compatibility workflow and sequenced on the Element AVITI platform using the AVITI 2×150 Cloudbreak sequencing kit. Sequencing targeted a median read depth of 20,000,000 per sample.

### 4.10 Bioinformatics

The 16S rRNA gene sequencing data from the canine nutrition and feline nutrition cohorts were processed using nf-core/ampliseq (v2.14.0) [66,67] using the default parameters of the DADA2 workflow [68]. Briefly, Cutadapt [69] was used to remove primer sequences, and amplicon sequence variants (ASVs) were identified using DADA2 [68]. ASVs were then filtered with Barrnap to retain only ASVs of bacterial and archaeal origin [70].

Taxonomic classification was then performed by DADA2 using the SILVA 138.2 prokaryotic SSU database [71]. ASVs were then imported into QIIME2 [72]. Mitochondria and chloroplast ASVs were removed. Sequencing depth was assessed with alpha rarefaction curves.

An updated analysis was performed on the 16S data to assess the effect of an updated taxonomic database in nf-core/ampliseq (v3.0.0). Taxonomic classification was performed by DADA2 using the SILVA 144 prokaryotic SSU database [71].

For the cohorts profiled with shotgun metagenomics approaches, fastp (v0.23.4) with default settings for quality control and filtering was used to remove adapters. Additional quality control and depletion of host reads were performed using KneadData (v0.12.2) against the canine reference genome CanFam3.1 [73–76]. Retained reads were concatenated and taxonomically profiled using MetaPhlAn4 (v4.2.4) using the vJan25 (202503) version of the ChocoPhlAn database [77]. The very-sensitive-local preset was used to reduce the proportion of unclassified reads. Following quality control, 5,818,232 ± 2,316,246 reads were processed for the AD cohort and 26,045,948 ± 8,324,831 for the CE cohort.

For comparisons with targeted qPCR measurements, sequencing abundances were summarized at the family level for Bifidobacteriaceae, Oscillospiraceae, and Enterobacteriaceae and at the order level for Bacteroidales. *Lactobacillus* and *Ligilactobacillus* genus abundances were summed to form a combined target.

Robust centered log-ratio (rCLR) transformations were performed in all cohorts on 16S and MGX relative abundances using the decostand function in vegan (v2.7-5) [8,27]. For the combined *Lactobacillus/Ligilactobacillus* target, both genera were summed before centering the resulting genus composition. Zero abundances remained undefined and were represented as missing values with no pseudocount added or imputation performed.

### 4.11 Fecal Targeted Bile Acids

Fecal concentrations of bile acids were measured in a subset of dogs from the chronic enteropathy cohort: 16 HC and 25 CE. Fecal concentrations of 29 bile acids (BAs) were measured using a previously validated liquid chromatography–tandem mass spectrometry (LC-MS/MS) method [26,54].

### 4.12 Fecal Short and Branched Chain Fatty Acids

In the same subset of 16 HC and 25 CE fecal samples (SCFA data were unavailable for one CE sample; n = 40), short-chain fatty acids acetate, propionate, valerate, and butyrate and fecal branched-chain fatty acids isobutyrate and isovalerate were quantified using a previously validated gas chromatography-mass spectrometry (GC-MS) assay with modifications [44,78].

### 4.13 Statistics

To evaluate group differences in qPCR abundances and rCLR abundances, linear models were fitted in R (v4.6.0) using the lm function. For the canine and feline nutrition cohorts, models included diet as a fixed effect. Comparisons were made against a pre-specified reference group: PBM-C in the canine nutrition cohort and sugar cane in the feline nutrition cohort. In the AD and CE cohorts, linear models were used to test differences in qPCR abundances and rCLR abundances using group (healthy and AD/CE subset) as the fixed effect. In the CE cohort, DNA extraction kit was included as an additional covariate [56]. Relative abundance associations in only taxa equivalent to the targeted qPCR assays were assessed using MaAsLin3 with log transformation for the canine nutrition, feline nutrition, AD and CE cohort subset [79]. Only abundance-based associations were evaluated with MaAsLin3 with model design matching the linear models used for the qPCR and rCLR tests. For all linear and MaAsLin3 models any fits that resulted in model errors due to singular fits or a lack of observations in some groups were disregarded. These errors are documented in Supplementary Tables S3, S4, and S5.

An additional MaAsLin3 model was used to assess both abundance and prevalence associations in MGX relative abundances at the genus and species levels in the full CE cohort (n = 193), comparing samples with a DI > 0 to samples with a DI < 0, with extraction kit as a covariate (Supplementary Table S7). Relative abundances were log-transformed and only genera or species that had a minimum abundance of 0.1% at a prevalence of 10% were tested. A genus or species was considered significantly differentially abundant if its Benjamini–Hochberg adjusted p-value was less than 0.05 for either the abundance or prevalence model.

Associations between qPCR and sequencing measurements were assessed separately for relative abundances and rCLR abundances using Spearman rank correlations. Relative-abundance correlations retained zeros; rCLR correlations used detected pairs. P-values were adjusted across taxa separately for relative abundance and rCLR within each cohort using the Benjamini–Hochberg method. 95% confidence intervals for the Spearman rho were obtained using 2,000 bootstrap resamples of paired observations. An adjusted p-value of less than 0.05 was considered statistically significant.

Differences in qPCR assay abundances between groups for the large canine CE cohort (n = 193) were quantified using linear models with extraction kit as a covariate. Spearman rank correlations were used to assess relationships between qPCR assay abundances and the DI. In the canine CE subset Spearman correlations between the DI and *P. hiranonis* logDNA versus targeted fecal metabolites were performed. Multiple comparisons were corrected using the Benjamini-Hochberg method.

MGX community compositions were assessed through Bray-Curtis dissimilarity and visualized by principal coordinate analysis (PCoA). Bray–Curtis dissimilarities and Shannon diversity indices were calculated using the vegdist and diversity functions, respectively, in the R package vegan. PERMANOVA and ANOSIM were performed with 999 permutations to test for multivariate differences in Bray-Curtis dissimilarity across study groups and DI classification. Extraction kit was included in the PERMANOVA models and permutations for PERMANOVA, ANOSIM, and envfit were restricted within extraction kit. For continuous changes in Bray-Curtis dissimilarity against the DI and the *P. hiranonis* logDNA, envfit in vegan was used to assess associations with the first two PCoA axes (9,999 permutations). A Spearman correlation was performed to test the association between the DI and Shannon diversity in the CE cohort.

Analysis scripts were developed with assistance from Claude Opus 5 and GPT-5.6-sol (OpenCode harness) for code drafting, refinement, and troubleshooting. AI-generated suggestions were evaluated, adapted, and integrated by the authors, who reviewed and tested the final code and validated outputs. The authors take responsibility for the code, analyses, and interpretation of the results.

### 4.14 Graphing and Visualizations

Visualizations were produced in GraphPad PRISM (v11.0.0) and R (v4.6.0). R packages used for visualizations include ggplot2 (v4.0.3), cowplot (v1.2.0), patchwork (v1.3.2), scales (v1.4.0), and ggrepel (v0.9.8).

## Acknowledgments

Portions of this research were conducted with the advanced computing resources provided by Texas A&M High Performance Research Computing.

## Competing interests

The authors Jonathan L. Turck, Chih-Chun Chen, Linda Toresson, Amanda B. Blake, Mike Hong, Bruna Correa Lopes, Paula R. Giaretta, Rachel Pilla, and Jan S. Suchodolski are affiliated with the Gastrointestinal Laboratory, Texas A&M University, which offers gastrointestinal assays and microbiome testing on a fee-for-service basis.

## Funding

The microbiome research at the Gastrointestinal Laboratory is supported in part through the Purina PetCare Research Excellence Fund.

## Ethics approval and consent to participate

This study is a secondary analysis of data and archived fecal samples from previously conducted studies. No animals were enrolled or sampled specifically for this analysis, and all samples in every cohort, including those from healthy control dogs, were naturally passed fecal samples. The canine and feline nutrition studies were approved by the Ethics Committee on Animal Use (CEUA) of the School of Agricultural and Veterinary Sciences, São Paulo State University (UNESP), Jaboticabal, Brazil (protocols 003799/23 and 7625/2022, respectively). The acute diarrhea study in Germany, a prospective, blinded, randomized clinical trial, was approved by the ethical committee of the Centre for Clinical Veterinary Medicine, Ludwig-Maximilians-Universität Munich, Germany (reference 205-06-03-2020). The chronic enteropathy study in Sweden, a prospective, longitudinal, observational study of dogs with CE treated with fecal microbiota transplantation, was approved by the Local Ethics Committee in Uppsala, Sweden (5.8.18-138777/2021; approved September 24, 2021), and dogs were included after informed owner consent. The chronic enteropathy study in Italy was carried out according to the Italian legislation implementing European Council Directive 2010/63 on the protection of animals used for scientific purposes and was approved by the Ethics Committee of the University of Bologna (ID 1210, protocol number 105657, 30/04/2021); informed consent was obtained from all dog owners.

