## Supplementary Tables S1-S9 for "Independent targeted quantification allows identification of intestinal core bacteria and improves microbiome interpretation across studies"

**Supplementary Table S1.** Spearman correlations of qPCR logDNA versus sequencing-based abundances. Summary medians and ranges for sequencing-based relative abundances and rCLR abundances. Summary medians and ranges are divided between healthy and diseased samples within cohorts. The canine and feline nutrition cohort only contain healthy samples while the canine acute diarrhea and chronic enteropathy are split into healthy and diseased samples.

Not Detected[a]: Core bacteria not detected by sequencing-based method in any samples.

| Cohort | Core Bacteria | qPCR logDNA x Sequencing relative abundance | | | | | qPCR logDNA x Sequencing rCLR abundance | | | | |
|---|---|---|---|---|---|---|---|---|---|---|---|
| | | **Spearman rho [95% CI]** | **P value** | **BH adjusted P** | **Healthy relative abundance (%): median (min–max)** | **Diseased samples relative abundance (%): median (min–max)** | **Spearman rho [95% CI]** | **P value** | **BH adjusted P** | **Healthy rCLR: median (min–max)** | **Diseased samples rCLR: median (min–max)** |
| **Canine nutrition** | *Faecalibacterium* | 0.955 [0.898 to 0.979] | <0.001 | <0.001 | 0.13 (0–4.66) | | 0.922 [0.831 to 0.968] | <0.001 | <0.001 | 0.907 (-2.33–4.2) | |
| | *Turicibacter* | 0.974 [0.943 to 0.984] | <0.001 | <0.001 | 0.652 (0.0103–14.4) | | 0.973 [0.941 to 0.985] | <0.001 | <0.001 | 2.28 (-1.56–5.55) | |
| | *Streptococcus* | 0.971 [0.922 to 0.990] | <0.001 | <0.001 | 0.0283 (0–93.4) | | 0.990 [0.965 to 0.996] | <0.001 | <0.001 | 1.39 (-3.33–8.51) | |
| | *Enterobacteriaceae* | 0.977 [0.945 to 0.989] | <0.001 | <0.001 | 0.0285 (0–0.98) | | 0.961 [0.912 to 0.977] | <0.001 | <0.001 | -0.00908 (-3.44–2.89) | |
| | *Blautia* | 0.622 [0.346 to 0.811] | <0.001 | <0.001 | 8.61 (0.023–17.2) | | 0.489 [0.192 to 0.720] | <0.001 | <0.001 | 5.09 (0.198–5.87) | |
| | *Fusobacterium* | 0.918 [0.842 to 0.958] | <0.001 | <0.001 | 1.58 (0.00145–44.3) | | 0.893 [0.801 to 0.942] | <0.001 | <0.001 | 3.32 (-3.85–6.63) | |
| | *Bifidobacteriaceae* | 0.592 [0.375 to 0.745] | <0.001 | <0.001 | 0 (0–0.0958) | | 0.867 [0.457 to 0.988] | 0.001 | 0.001 | -1.74 (-4.17–0.852) | |
| | *Bacteroidales* | 0.865 [0.704 to 0.954] | <0.001 | <0.001 | 0.403 (0.000779–4.4) | | 0.780 [0.602 to 0.894] | <0.001 | <0.001 | 1.61 (-4.09–3.98) | |
| | *Clostridium perfringens* | 0.828 [0.678 to 0.910] | <0.001 | <0.001 | 0 (0–1.77) | | 0.889 [0.679 to 0.970] | <0.001 | <0.001 | -0.353 (-2.38–3.55) | |
| | *Megamonas* | 0.554 [0.296 to 0.759] | <0.001 | <0.001 | 0.0108 (0–0.396) | | 0.717 [0.489 to 0.860] | <0.001 | <0.001 | -1.1 (-3.25–2.08) | |
| | *Mediterraneibacter gnavus* | 0.252 [-0.024 to 0.511] | 0.083 | 0.083 | 0 (0–0.193) | | 0.647 [0.276 to 0.877] | 0.002 | 0.002 | -1.49 (-3.26–1.57) | |
| **Feline nutrition** | *Faecalibacterium* | 0.865 [0.731 to 0.931] | <0.001 | <0.001 | 0.82 (0–3.09) | | 0.705 [0.433 to 0.851] | <0.001 | <0.001 | 2.2 (0.655–3.49) | |
| | *Turicibacter* | 0.801 [0.600 to 0.907] | <0.001 | <0.001 | 0 (0–13.9) | | 0.873 [0.431 to 1.000] | <0.001 | <0.001 | -0.583 (-4.35–5.16) | |
| | *Streptococcus* | 0.653 [0.375 to 0.827] | <0.001 | <0.001 | 0.00143 (0–4.49) | | 0.744 [0.455 to 0.907] | <0.001 | <0.001 | -2.44 (-4.46–3.81) | |
| | *Enterobacteriaceae* | 0.704 [0.475 to 0.858] | <0.001 | <0.001 | 0 (0–0.27) | | 0.321 [-0.234 to 0.760] | 0.243 | 0.243 | -1.29 (-4.31–1.11) | |
| | *Blautia* | 0.660 [0.404 to 0.811] | <0.001 | <0.001 | 13.3 (6.47–27.6) | | 0.578 [0.265 to 0.801] | <0.001 | <0.001 | 5.24 (4.49–6.19) | |
| | *Fusobacterium* | 0.640 [0.318 to 0.827] | <0.001 | <0.001 | 0 (0–0.682) | | 0.924 [0.660 to 0.991] | <0.001 | <0.001 | 0.82 (-3.94–2.14) | |
| | *Bifidobacteriaceae* | 0.964 [0.904 to 0.989] | <0.001 | <0.001 | 0.878 (0.0629–43.7) | | 0.931 [0.828 to 0.972] | <0.001 | <0.001 | 1.71 (-0.78–6.3) | |
| | *Bacteroidales* | 0.811 [0.604 to 0.917] | <0.001 | <0.001 | 3.89 (0.549–7.94) | | 0.635 [0.359 to 0.821] | <0.001 | <0.001 | 2.82 (0.487–4.48) | |
| | *Clostridium perfringens* | 0.944 [0.845 to 0.972] | <0.001 | <0.001 | 0.0911 (0–2.95) | | 0.921 [0.787 to 0.975] | <0.001 | <0.001 | 0.564 (-3.74–3.48) | |
| | *Enterococcus* | 0.927 [0.804 to 0.978] | <0.001 | <0.001 | 0.161 (0–29.4) | | 0.930 [0.810 to 0.978] | <0.001 | <0.001 | 0.644 (-2.65–6.5) | |
| | *Lactobacillus+Ligilactobacillus* | 0.922 [0.821 to 0.974] | <0.001 | <0.001 | 0 (0–24.4) | | 0.979 [0.888 to 1.000] | <0.001 | <0.001 | 1.68 (-2.07–6.43) | |
| | *Oscillospiraceae* | 0.321 [-0.048 to 0.643] | 0.073 | 0.073 | 5.17 (0.913–10.3) | | 0.243 [-0.156 to 0.589] | 0.180 | 0.193 | 3.71 (2.31–5) | |
| | *Collinsella* | 0.468 [0.138 to 0.715] | 0.007 | 0.007 | 4.41 (2.03–8.53) | | 0.452 [0.117 to 0.724] | 0.009 | 0.011 | 4.05 (2.45–5.08) | |
| | *Megamonas* | 0.687 [0.407 to 0.866] | <0.001 | <0.001 | 0.165 (0.0128–1.26) | | 0.635 [0.336 to 0.848] | <0.001 | <0.001 | 0.647 (-2.05–3.22) | |
| **Canine acute diarrhea** | *Faecalibacterium* | 0.620 [0.430 to 0.757] | <0.001 | <0.001 | 0 (0–0.0625) | 0 (0–0.0547) | 0.106 [-0.571 to 0.740] | 0.757 | 0.757 | -1.25 (-3.99–1.12) | 0.854 (0.854–0.854) |
| | *Turicibacter* | 0.721 [0.557 to 0.825] | <0.001 | <0.001 | 0 (0–0.843) | 0 (0–5.42) | 0.437 [-0.327 to 0.926] | 0.179 | 0.198 | 1.59 (0.224–3.8) | 1.14 (0.686–3.47) |
| | *Streptococcus* | 0.572 [0.282 to 0.790] | <0.001 | <0.001 | 0 (0–5.58) | 0 (0–62.4) | 0.603 [0.015 to 0.937] | 0.013 | 0.027 | 3.2 (-0.991–5.51) | 0.47 (-3.05–8.46) |
| | *Enterobacteriaceae* | 0.891 [0.780 to 0.945] | <0.001 | <0.001 | 0 (0–18.5) | 2.68 (0–97.9) | 0.829 [0.629 to 0.921] | <0.001 | <0.001 | -0.421 (-3.59–4.13) | 1.5 (-1.54–5.3) |
| | *Blautia* | 0.819 [0.684 to 0.897] | <0.001 | <0.001 | 2.85 (0.0356–20.3) | 1.3 (0–20.3) | 0.733 [0.552 to 0.856] | <0.001 | <0.001 | 4.55 (0.149–7.03) | 4.63 (-1.51–7.06) |
| | *Fusobacterium* | 0.715 [0.503 to 0.835] | <0.001 | <0.001 | 0.581 (0–5.71) | 0.112 (0–13.8) | 0.316 [-0.003 to 0.582] | 0.064 | 0.080 | 3.27 (-2.94–4.59) | 1.29 (-3.01–6.06) |
| | *Peptacetobacter hiranonis* | 0.768 [0.586 to 0.879] | <0.001 | <0.001 | 0.649 (0–4.31) | 0.999 (0–10.5) | 0.707 [0.489 to 0.840] | <0.001 | <0.001 | 3.04 (-0.98–5.22) | 4.06 (0.965–6.13) |
| | *Bifidobacteriaceae* | 0.410 [0.092 to 0.647] | 0.005 | 0.005 | 0 (0–29.8) | 0 (0–7.49) | 0.717 [-0.009 to 1.000] | 0.030 | 0.043 | 1.75 (-3.57–4.9) | 1.09 (-1.32–1.38) |
| | *Bacteroidales* | 0.603 [0.345 to 0.807] | <0.001 | <0.001 | 36.9 (0.899–76.4) | 0 (0–44) | 0.493 [0.144 to 0.778] | 0.002 | 0.004 | 4.59 (0.694–6.94) | 3.49 (-2.07–5.41) |
| | *Clostridium perfringens* | 0.742 [0.500 to 0.873] | <0.001 | <0.001 | 0 (0–0.133) | 1.99 (0–41.1) | 0.569 [0.115 to 0.789] | 0.017 | 0.029 | 0.529 (-1.15–1.43) | 4.29 (0.968–6.56) |
| **Canine chronic enteropathy subset (41 samples)** | *Faecalibacterium* | 0.756 [0.612 to 0.838] | <0.001 | <0.001 | 0.00221 (0–0.017) | 0 (0–1.07) | 0.500 [0.031 to 0.788] | 0.057 | 0.061 | -0.749 (-4.48–0.806) | -0.038 (-4.17–4.97) |
| | *Turicibacter* | 0.869 [0.766 to 0.923] | <0.001 | <0.001 | 0.0167 (0–4.26) | 0.0069 (0–5.62) | 0.628 [0.252 to 0.855] | 0.001 | 0.002 | 2.29 (0.0155–6) | 2.81 (-0.456–6.54) |
| | *Streptococcus* | 0.799 [0.595 to 0.909] | <0.001 | <0.001 | 0 (0–2.03) | 6.9 (0–98.6) | 0.842 [0.660 to 0.934] | <0.001 | <0.001 | 3.48 (-3.26–5.4) | 6.95 (-0.714–9.51) |
| | *Enterobacteriaceae* | 0.889 [0.771 to 0.939] | <0.001 | <0.001 | 0 (0–0.445) | 2.38 (0–11.8) | 0.750 [0.509 to 0.870] | <0.001 | <0.001 | -1.9 (-4.39–1.51) | 3.79 (-3.06–5.37) |

| Cohort | Core Bacteria | qPCR logDNA x Sequencing relative abundance | | | | | qPCR logDNA x Sequencing rCLR abundance | | | | |
|---|---|---|---|---|---|---|---|---|---|---|---|
| | | **Spearman rho [95% CI]** | **P value** | **BH adjusted P** | **Healthy relative abundance (%): median (min–max)** | **Diseased samples relative abundance (%): median (min–max)** | **Spearman rho [95% CI]** | **P value** | **BH adjusted P** | **Healthy rCLR: median (min–max)** | **Diseased samples rCLR: median (min–max)** |
| | *Blautia* | 0.557 [0.285 to 0.755] | <0.001 | <0.001 | 2.61 (0.175–14.7) | 1.68 (0–21.4) | 0.328 [-0.021 to 0.616] | 0.055 | 0.061 | 5.49 (3.57–7.95) | 6.2 (0.803–7.63) |
| | *Fusobacterium* | 0.438 [0.113 to 0.695] | 0.004 | 0.004 | 0.0811 (0–16.3) | 0.172 (0–3.01) | 0.280 [-0.087 to 0.614] | 0.128 | 0.128 | 3.55 (0.163–8.03) | 4.08 (-0.165–5.63) |
| | *Peptacetobacter hiranonis* | 0.756 [0.515 to 0.910] | <0.001 | <0.001 | 1.09 (0.056–10.6) | 0 (0–18.4) | 0.477 [0.028 to 0.828] | 0.012 | 0.015 | 4.9 (2.06–7.42) | 3.05 (-3.38–7.84) |
| | *Bifidobacteriaceae* | 0.853 [0.666 to 0.933] | <0.001 | <0.001 | 0 (0–0.302) | 0.00289 (0–55.6) | 0.827 [0.429 to 0.991] | 0.002 | 0.002 | 0.982 (-1.76–1.92) | 4.8 (-2–6.69) |
| | *Bacteroidales* | 0.816 [0.586 to 0.930] | <0.001 | <0.001 | 22.7 (0.0945–56.1) | 0.624 (0–42.9) | 0.740 [0.406 to 0.945] | <0.001 | <0.001 | 5.65 (1.46–8.13) | 4.24 (-3.7–7.39) |
| | *Clostridium perfringens* | 0.891 [0.796 to 0.933] | <0.001 | <0.001 | 0 (0–0.848) | 0.0781 (0–11.1) | 0.720 [0.464 to 0.855] | <0.001 | <0.001 | 1.63 (-2.16–4.28) | 2.73 (-0.0206–7.44) |
| | *Enterococcus* | 0.763 [0.587 to 0.878] | <0.001 | <0.001 | 0 (0–4.01) | 0.00908 (0–21.9) | 0.574 [0.114 to 0.871] | 0.010 | 0.014 | 1.19 (0.646–6.08) | 3.23 (-2.68–8.08) |
| | *Lactobacillus+Ligilactobacillus* | 0.494 [0.170 to 0.742] | 0.001 | 0.001 | 0 (0–0.0309) | 0 (0–60.3) | 0.732 [0.312 to 0.936] | <0.001 | <0.001 | 0.634 (-0.329–1.88) | 4.57 (0.00704–9.22) |
| | *Oscillospiraceae* | 0.670 [0.447 to 0.818] | <0.001 | <0.001 | 1.46 (0.0112–8.58) | 0.139 (0–38.7) | 0.631 [0.398 to 0.786] | <0.001 | <0.001 | 3.08 (-1.47–5.33) | 1.61 (-4.31–6.57) |
| | *Mediterraneibacter gnavus* | 0.815 [0.663 to 0.900] | <0.001 | <0.001 | 1.63 (0.0376–16.7) | 3.17 (0–17.3) | 0.766 [0.594 to 0.864] | <0.001 | <0.001 | 5.51 (1.52–7.81) | 6.38 (0.363–7.98) |
| | *Collinsella* | 0.929 [0.868 to 0.953] | <0.001 | <0.001 | 4.75 (0.263–84.2) | 0 (0–12.6) | 0.816 [0.587 to 0.926] | <0.001 | <0.001 | 6.31 (3.51–9.27) | 5.02 (-0.963–7.53) |
| | *Megamonas* | 0.895 [0.785 to 0.938] | <0.001 | <0.001 | 0.836 (0.00013–13) | 0 (0–29.8) | 0.683 [0.387 to 0.847] | <0.001 | <0.001 | 4.6 (-4.11–7.32) | 3.29 (-0.51–8.26) |

**Supplementary Table S2.** Detection of core bacteria in healthy dogs and cats compared between targeted qPCR and sequencing. Only healthy samples are summarized, this includes all samples from the canine and feline nutrition cohorts and the healthy control groups from the canine acute diarrhea and chronic enteropathy cohorts. Number of qPCR assays performed vary across cohorts.

Na[a]: No equivalent sequencing based measurement.

qPCR Not Performed[b]: qPCR assays not performed for specified taxa.

Subset measured[c]: qPCR assays performed in a subset of the cohort and were not available for every sample.

| Cohort | Core Bacteria | qPCR detected / total samples | qPCR median (min–max), logDNA | Sequencing detected / total samples (%) | Relative abundance median (min–max), % |
| --- | --- | --- | --- | --- | --- |
| **Canine nutrition** | *Total bacteria / universal* | 48/48 | 10.6 (10–10.8) | NA[a] | NA[a] |
| | *Faecalibacterium* | 48/48 | 6.35 (4.4–7.4) | 47/48 (97.9%) | 0.13 (0–4.66) |
| | *Turicibacter* | 48/48 | 7.15 (5.7–8.1) | 48/48 (100.0%) | 0.652 (0.0103–14.4) |
| | *Streptococcus* | 48/48 | 5.3 (3.3–8.5) | 34/48 (70.8%) | 0.0283 (0–93.4) |
| | *Enterobacteriaceae* | 48/48 | 6.1 (3.3–7.6) | 36/48 (75.0%) | 0.0285 (0–0.98) |
| | *Blautia* | 48/48 | 10.2 (8.5–10.4) | 48/48 (100.0%) | 8.61 (0.023–17.2) |
| | *Fusobacterium* | 48/48 | 9.1 (7.7–10) | 48/48 (100.0%) | 1.58 (0.00145–44.3) |
| | *Peptacetobacter hiranonis* | 48/48 | 6.4 (5.4–6.7) | 0/48 (0.0%) | 0 (0–0) |
| | *Peptoclostridium (sequencing only)* | qPCR Not Performed[b] | qPCR Not Performed[b] | 48/48 (100.0%) | 46.6 (0.808–76.1) |
| | *Bifidobacteriaceae* | 48/48 | 3.85 (3.1–6.4) | 10/48 (20.8%) | 0 (0–0.0958) |
| | *Bacteroidales* | 48/48 | 6.3 (4.6–7.1) | 48/48 (100.0%) | 0.403 (0.000779–4.4) |
| | *Clostridium perfringens* | 47/48 | 4.8 (0.1–7.7) | 22/48 (45.8%) | 0 (0–1.77) |
| | *Megamonas* | 48/48 | 5.55 (3.3–7.3) | 35/48 (72.9%) | 0.0108 (0–0.396) |
| | *Mediterraneibacter gnavus* | 48/48 | 8.5 (7–9.2) | 20/48 (41.7%) | 0 (0–0.193) |
| **Feline nutrition** | *Total bacteria / universal* | 32/32 | 10.5 (10.3–10.6) | NA[a] | NA[a] |
| | *Faecalibacterium* | 32/32 | 6.49 (5.97–6.88) | 30/32 (93.8%) | 0.82 (0–3.09) |
| | *Turicibacter* | 32/32 | 4.98 (4.35–7.59) | 11/32 (34.4%) | 0 (0–13.9) |
| | *Streptococcus* | 32/32 | 3.41 (2.7–6.66) | 21/32 (65.6%) | 0.00143 (0–4.49) |
| | *Enterobacteriaceae* | 32/32 | 3.54 (1.67–6.79) | 15/32 (46.9%) | 0 (0–0.27) |
| | *Blautia* | 32/32 | 9.83 (9.49–10.2) | 32/32 (100.0%) | 13.3 (6.47–27.6) |
| | *Fusobacterium* | 32/32 | 7.56 (7.16–8.37) | 14/32 (43.8%) | 0 (0–0.682) |
| | *Peptacetobacter hiranonis* | 32/32 | 5.49 (5.01–5.9) | 0/32 (0.0%) | 0 (0–0) |
| | *Peptoclostridium (sequencing only)* | qPCR Not Performed[b] | qPCR Not Performed[b] | 32/32 (100.0%) | 8.86 (3.41–25.4) |
| | *Bifidobacteriaceae* | 32/32 | 5.99 (4.47–8.18) | 32/32 (100.0%) | 0.878 (0.0629–43.7) |
| | *Bacteroidales* | 32/32 | 6.48 (5.85–6.94) | 32/32 (100.0%) | 3.89 (0.549–7.94) |
| | *Clostridium perfringens* | 23/32 | 2.94 (0.1–5.04) | 26/32 (81.2%) | 0.0911 (0–2.95) |
| | *Megamonas* | 32/32 | 6.72 (4.83–7.71) | 32/32 (100.0%) | 0.165 (0.0128–1.26) |
| | *Enterococcus* | 32/32 | 4.48 (2.79–6.54) | 31/32 (96.9%) | 0.161 (0–29.4) |
| | *Lactobacillus+Ligilactobacillus* | 32/32 | 3.83 (2.39–8.04) | 15/32 (46.9%) | 0 (0–24.4) |
| | *Oscillospiraceae* | 32/32 | 6.18 (5.64–6.71) | 32/32 (100.0%) | 5.17 (0.913–10.3) |
| | *Collinsella* | 32/32 | 11.5 (10.9–12) | 32/32 (100.0%) | 4.41 (2.03–8.53) |
| **HC from canine AD cohort** | *Total bacteria / universal* | 31/31 | 10.8 (10.1–11.4) | NA[a] | NA[a] |
| | *Faecalibacterium* | 31/31 | 6.6 (3.1–7.7) | 10/31 (32.3%) | 0 (0–0.0625) |
| | *Turicibacter* | 31/31 | 6.3 (4.3–7.9) | 8/31 (25.8%) | 0 (0–0.843) |
| | *Streptococcus* | 31/31 | 4.6 (1.1–7.5) | 9/31 (29.0%) | 0 (0–5.58) |
| | *Enterobacteriaceae* | 31/31 | 5.6 (0.9–7.7) | 14/31 (45.2%) | 0 (0–18.5) |
| | *Blautia* | 31/31 | 10 (9.1–10.6) | 31/31 (100.0%) | 2.85 (0.0356–20.3) |
| | *Fusobacterium* | 31/31 | 9.6 (7–10.6) | 25/31 (80.6%) | 0.581 (0–5.71) |
| | *Peptacetobacter hiranonis* | 31/31 | 6.2 (3.2–6.7) | 30/31 (96.8%) | 0.649 (0–4.31) |
| | *Bifidobacteriaceae* | 31/31 | 3.27 (1.49–7.66) | 6/31 (19.4%) | 0 (0–29.8) |
| | *Bacteroidales* | 31/31 | 7.06 (3.87–7.66) | 31/31 (100.0%) | 36.9 (0.899–76.4) |
| | *Clostridium perfringens* | 31/31 | 3.75 (1.13–6.73) | 4/31 (12.9%) | 0 (0–0.133) |
| **HC from canine CE cohort subset** | *Total bacteria / universal* | 16/16 | 11.1 (10.8–11.6) | NA[a] | NA[a] |
| | *Faecalibacterium* | 16/16 | 7.07 (3.3–8) | 11/16 (68.8%) | 0.00221 (0–0.017) |
| | *Turicibacter* | 16/16 | 6.95 (5.3–8) | 10/16 (62.5%) | 0.0167 (0–4.26) |
| | *Streptococcus* | 16/16 | 4.67 (3.32–7.5) | 7/16 (43.8%) | 0 (0–2.03) |
| | *Enterobacteriaceae* | 16/16 | 3.71 (1.07–7.41) | 6/16 (37.5%) | 0 (0–0.445) |

| Cohort | Core Bacteria | qPCR detected / total samples | qPCR median (min–max), logDNA | Sequencing detected / total samples (%) | Relative abundance median (min–max), % |
| --- | --- | --- | --- | --- | --- |
| | *Blautia* | 16/16 | 10.4 (10–11.1) | 16/16 (100.0%) | 2.61 (0.175–14.7) |
| | *Fusobacterium* | 16/16 | 9.55 (8.4–10.2) | 14/16 (87.5%) | 0.0811 (0–16.3) |
| | *Peptacetobacter hiranonis* | 16/16 | 6.75 (6.1–7.14) | 16/16 (100.0%) | 1.09 (0.056–10.6) |
| | *Bifidobacteriaceae* | 4/4 (Subset measured[c]) | 3.6 (3–6) | 7/16 (43.8%) | 0 (0–0.302) |
| | *Bacteroidales* | 4/4 (Subset measured[c]) | 7 (5.3–7.1) | 16/16 (100.0%) | 22.7 (0.0945–56.1) |
| | *Clostridium perfringens* | 16/16 | 4.23 (2–6.37) | 6/16 (37.5%) | 0 (0–0.848) |
| | *Megamonas* | 16/16 | 6.78 (4.93–7.98) | 16/16 (100.0%) | 0.836 (0.00013–13) |
| | *Enterococcus* | 16/16 | 2.85 (1.44–5.34) | 3/16 (18.8%) | 0 (0–4.01) |
| | *Lactobacillus+Ligilactobacillus* | 16/16 | 3.98 (3.16–5.33) | 7/16 (43.8%) | 0 (0–0.0309) |
| | *Oscillospiraceae* | 16/16 | 6.1 (5.53–6.6) | 16/16 (100.0%) | 1.46 (0.0112–8.58) |
| | *Mediterraneibacter gnavus* | 16/16 | 7.82 (6.21–8.86) | 16/16 (100.0%) | 1.63 (0.0376–16.7) |
| | *Collinsella* | 16/16 | 11 (10.2–12) | 16/16 (100.0%) | 4.75 (0.263–84.2) |

**Supplementary Table S3.** Linear model results for individual qPCR assays for group comparisons within each cohort. For the canine and feline nutrition studies, comparisons were made against a reference group (PBM-C and sugar cane, respectively). Canine diets: PBM-C and PBM-H, 100% poultry by-product meal (PBM) extruded with controlled or high specific mechanical energy (SME); HPM-C and HPM-H, 100% hydrolyzed PBM (HPM) at controlled or high SME; 50HPM-C and 50HPM-H, 50% HPM and 50% PBM at controlled or high SME. For the canine acute diarrhea and chronic enteropathy cohorts comparisons were made against the healthy group. Models for the chronic enteropathy cohort subset also include DNA extraction kit as a covariate. P-values were adjusted with Benjamini-Hochberg within each cohort and model fit errors are reported.

| Cohort | Core Bacteria | Comparison vs Reference | Comparison group N | Reference group N | Estimate | Standard error | t statistic | P value | BH adjusted P | Model error |
|---|---|---|---|---|---|---|---|---|---|---|
| **Canine nutrition** | *Faecalibacterium* | PBM-H vs. PBM-C | 8 | 8 | 0.262 | 0.312 | 0.841 | 0.405 | 0.792 | Fitted |
| | *Faecalibacterium* | HPM-C vs. PBM-C | 8 | 8 | -0.400 | 0.312 | -1.281 | 0.207 | 0.565 | Fitted |
| | *Faecalibacterium* | HPM-H vs. PBM-C | 8 | 8 | -0.100 | 0.312 | -0.320 | 0.750 | 0.909 | Fitted |
| | *Faecalibacterium* | 50HPM-C vs. PBM-C | 8 | 8 | 0.100 | 0.312 | 0.320 | 0.750 | 0.909 | Fitted |
| | *Faecalibacterium* | 50HPM-H vs. PBM-C | 8 | 8 | -0.013 | 0.312 | -0.040 | 0.968 | 1.000 | Fitted |
| | *Turicibacter* | PBM-H vs. PBM-C | 8 | 8 | -0.450 | 0.273 | -1.646 | 0.107 | 0.402 | Fitted |
| | *Turicibacter* | HPM-C vs. PBM-C | 8 | 8 | 0.012 | 0.273 | 0.046 | 0.964 | 1.000 | Fitted |
| | *Turicibacter* | HPM-H vs. PBM-C | 8 | 8 | -0.175 | 0.273 | -0.640 | 0.525 | 0.799 | Fitted |
| | *Turicibacter* | 50HPM-C vs. PBM-C | 8 | 8 | -0.063 | 0.273 | -0.229 | 0.820 | 0.911 | Fitted |
| | *Turicibacter* | 50HPM-H vs. PBM-C | 8 | 8 | -0.500 | 0.273 | -1.829 | 0.074 | 0.319 | Fitted |
| | *Streptococcus* | PBM-H vs. PBM-C | 8 | 8 | 0.537 | 0.614 | 0.876 | 0.386 | 0.792 | Fitted |
| | *Streptococcus* | HPM-C vs. PBM-C | 8 | 8 | 2.688 | 0.614 | 4.380 | <0.001 | 0.002 | Fitted |
| | *Streptococcus* | HPM-H vs. PBM-C | 8 | 8 | 1.613 | 0.614 | 2.628 | 0.012 | 0.119 | Fitted |
| | *Streptococcus* | 50HPM-C vs. PBM-C | 8 | 8 | 0.162 | 0.614 | 0.265 | 0.792 | 0.910 | Fitted |
| | *Streptococcus* | 50HPM-H vs. PBM-C | 8 | 8 | -0.288 | 0.614 | -0.469 | 0.642 | 0.882 | Fitted |
| | *Enterobacteriaceae* | PBM-H vs. PBM-C | 8 | 8 | -0.838 | 0.551 | -1.521 | 0.136 | 0.450 | Fitted |
| | *Enterobacteriaceae* | HPM-C vs. PBM-C | 8 | 8 | -0.413 | 0.551 | -0.749 | 0.458 | 0.792 | Fitted |
| | *Enterobacteriaceae* | HPM-H vs. PBM-C | 8 | 8 | -0.138 | 0.551 | -0.250 | 0.804 | 0.910 | Fitted |
| | *Enterobacteriaceae* | 50HPM-C vs. PBM-C | 8 | 8 | -1.163 | 0.551 | -2.112 | 0.041 | 0.204 | Fitted |
| | *Enterobacteriaceae* | 50HPM-H vs. PBM-C | 8 | 8 | -1.188 | 0.551 | -2.157 | 0.037 | 0.201 | Fitted |
| | *Blautia* | PBM-H vs. PBM-C | 8 | 8 | -0.063 | 0.129 | -0.484 | 0.631 | 0.882 | Fitted |
| | *Blautia* | HPM-C vs. PBM-C | 8 | 8 | -0.450 | 0.129 | -3.485 | 0.001 | 0.014 | Fitted |
| | *Blautia* | HPM-H vs. PBM-C | 8 | 8 | -0.000 | 0.129 | -0.000 | 1.000 | 1.000 | Fitted |
| | *Blautia* | 50HPM-C vs. PBM-C | 8 | 8 | -0.038 | 0.129 | -0.290 | 0.773 | 0.909 | Fitted |
| | *Blautia* | 50HPM-H vs. PBM-C | 8 | 8 | 0.012 | 0.129 | 0.097 | 0.923 | 0.992 | Fitted |
| | *Fusobacterium* | PBM-H vs. PBM-C | 8 | 8 | -0.163 | 0.218 | -0.745 | 0.460 | 0.792 | Fitted |
| | *Fusobacterium* | HPM-C vs. PBM-C | 8 | 8 | -0.988 | 0.218 | -4.529 | <0.001 | 0.002 | Fitted |
| | *Fusobacterium* | HPM-H vs. PBM-C | 8 | 8 | -0.213 | 0.218 | -0.975 | 0.335 | 0.792 | Fitted |
| | *Fusobacterium* | 50HPM-C vs. PBM-C | 8 | 8 | -0.200 | 0.218 | -0.917 | 0.364 | 0.792 | Fitted |
| | *Fusobacterium* | 50HPM-H vs. PBM-C | 8 | 8 | -0.300 | 0.218 | -1.376 | 0.176 | 0.528 | Fitted |
| | *Peptacetobacter hiranonis* | PBM-H vs. PBM-C | 8 | 8 | 0.038 | 0.109 | 0.345 | 0.732 | 0.909 | Fitted |
| | *Peptacetobacter hiranonis* | HPM-C vs. PBM-C | 8 | 8 | -0.200 | 0.109 | -1.840 | 0.073 | 0.319 | Fitted |
| | *Peptacetobacter hiranonis* | HPM-H vs. PBM-C | 8 | 8 | 0.050 | 0.109 | 0.460 | 0.648 | 0.882 | Fitted |
| | *Peptacetobacter hiranonis* | 50HPM-C vs. PBM-C | 8 | 8 | 0.050 | 0.109 | 0.460 | 0.648 | 0.882 | Fitted |
| | *Peptacetobacter hiranonis* | 50HPM-H vs. PBM-C | 8 | 8 | 0.088 | 0.109 | 0.805 | 0.425 | 0.792 | Fitted |
| | *Bifidobacteriaceae* | PBM-H vs. PBM-C | 8 | 8 | -0.275 | 0.340 | -0.808 | 0.424 | 0.792 | Fitted |
| | *Bifidobacteriaceae* | HPM-C vs. PBM-C | 8 | 8 | 0.150 | 0.340 | 0.441 | 0.662 | 0.882 | Fitted |
| | *Bifidobacteriaceae* | HPM-H vs. PBM-C | 8 | 8 | 0.425 | 0.340 | 1.249 | 0.219 | 0.570 | Fitted |

| Cohort | Core Bacteria | Comparison vs Reference | Comparison group N | Reference group N | Estimate | Standard error | t statistic | P value | BH adjusted P | Model error |
|---|---|---|---|---|---|---|---|---|---|---|
| | *Bifidobacteriaceae* | 50HPM-C vs. PBM-C | 8 | 8 | -0.288 | 0.340 | -0.845 | 0.403 | 0.792 | Fitted |
| | *Bifidobacteriaceae* | 50HPM-H vs. PBM-C | 8 | 8 | -0.238 | 0.340 | -0.698 | 0.489 | 0.792 | Fitted |
| | *Bacteroidales* | PBM-H vs. PBM-C | 8 | 8 | -0.075 | 0.258 | -0.290 | 0.773 | 0.909 | Fitted |
| | *Bacteroidales* | HPM-C vs. PBM-C | 8 | 8 | -0.600 | 0.258 | -2.323 | 0.025 | 0.167 | Fitted |
| | *Bacteroidales* | HPM-H vs. PBM-C | 8 | 8 | -0.175 | 0.258 | -0.678 | 0.502 | 0.792 | Fitted |
| | *Bacteroidales* | 50HPM-C vs. PBM-C | 8 | 8 | -0.175 | 0.258 | -0.678 | 0.502 | 0.792 | Fitted |
| | *Bacteroidales* | 50HPM-H vs. PBM-C | 8 | 8 | -0.162 | 0.258 | -0.629 | 0.533 | 0.799 | Fitted |
| | *Clostridium perfringens* | PBM-H vs. PBM-C | 8 | 8 | -0.950 | 0.543 | -1.751 | 0.087 | 0.349 | Fitted |
| | *Clostridium perfringens* | HPM-C vs. PBM-C | 8 | 8 | -1.175 | 0.543 | -2.165 | 0.036 | 0.201 | Fitted |
| | *Clostridium perfringens* | HPM-H vs. PBM-C | 8 | 8 | -1.262 | 0.543 | -2.327 | 0.025 | 0.167 | Fitted |
| | *Clostridium perfringens* | 50HPM-C vs. PBM-C | 8 | 8 | -2.125 | 0.543 | -3.916 | <0.001 | 0.006 | Fitted |
| | *Clostridium perfringens* | 50HPM-H vs. PBM-C | 8 | 8 | -0.700 | 0.543 | -1.290 | 0.204 | 0.565 | Fitted |
| | *Megamonas* | PBM-H vs. PBM-C | 8 | 8 | 0.288 | 0.400 | 0.719 | 0.476 | 0.792 | Fitted |
| | *Megamonas* | HPM-C vs. PBM-C | 8 | 8 | 1.475 | 0.400 | 3.691 | <0.001 | 0.010 | Fitted |
| | *Megamonas* | HPM-H vs. PBM-C | 8 | 8 | 1.025 | 0.400 | 2.565 | 0.014 | 0.120 | Fitted |
| | *Megamonas* | 50HPM-C vs. PBM-C | 8 | 8 | 0.150 | 0.400 | 0.375 | 0.709 | 0.909 | Fitted |
| | *Megamonas* | 50HPM-H vs. PBM-C | 8 | 8 | 0.613 | 0.400 | 1.533 | 0.133 | 0.450 | Fitted |
| | *Mediterraneibacter gnavus* | PBM-H vs. PBM-C | 8 | 8 | 0.000 | 0.268 | 0.000 | 1.000 | 1.000 | Fitted |
| | *Mediterraneibacter gnavus* | HPM-C vs. PBM-C | 8 | 8 | 0.250 | 0.268 | 0.934 | 0.356 | 0.792 | Fitted |
| | *Mediterraneibacter gnavus* | HPM-H vs. PBM-C | 8 | 8 | 0.400 | 0.268 | 1.494 | 0.143 | 0.450 | Fitted |
| | *Mediterraneibacter gnavus* | 50HPM-C vs. PBM-C | 8 | 8 | -0.312 | 0.268 | -1.167 | 0.250 | 0.624 | Fitted |
| | *Mediterraneibacter gnavus* | 50HPM-H vs. PBM-C | 8 | 8 | -0.025 | 0.268 | -0.093 | 0.926 | 0.992 | Fitted |
| **Feline nutrition** | *Faecalibacterium* | Feather meal vs. Sugar cane | 8 | 8 | 0.009 | 0.125 | 0.073 | 0.942 | 0.990 | Fitted |
| | *Faecalibacterium* | Beet pulp vs. Sugar cane | 8 | 8 | 0.035 | 0.125 | 0.279 | 0.782 | 0.903 | Fitted |
| | *Faecalibacterium* | HPMr vs. Sugar cane | 8 | 8 | -0.056 | 0.125 | -0.449 | 0.657 | 0.824 | Fitted |
| | *Turicibacter* | Feather meal vs. Sugar cane | 8 | 8 | 0.530 | 0.336 | 1.575 | 0.127 | 0.316 | Fitted |
| | *Turicibacter* | Beet pulp vs. Sugar cane | 8 | 8 | 0.632 | 0.336 | 1.877 | 0.071 | 0.266 | Fitted |
| | *Turicibacter* | HPMr vs. Sugar cane | 8 | 8 | 0.575 | 0.336 | 1.708 | 0.099 | 0.285 | Fitted |
| | *Streptococcus* | Feather meal vs. Sugar cane | 8 | 8 | 0.639 | 0.377 | 1.694 | 0.101 | 0.285 | Fitted |
| | *Streptococcus* | Beet pulp vs. Sugar cane | 8 | 8 | 0.268 | 0.377 | 0.712 | 0.482 | 0.700 | Fitted |
| | *Streptococcus* | HPMr vs. Sugar cane | 8 | 8 | 0.568 | 0.377 | 1.507 | 0.143 | 0.322 | Fitted |
| | *Enterobacteriaceae* | Feather meal vs. Sugar cane | 8 | 8 | 0.812 | 0.726 | 1.119 | 0.273 | 0.472 | Fitted |
| | *Enterobacteriaceae* | Beet pulp vs. Sugar cane | 8 | 8 | 1.305 | 0.726 | 1.798 | 0.083 | 0.272 | Fitted |
| | *Enterobacteriaceae* | HPMr vs. Sugar cane | 8 | 8 | -0.049 | 0.726 | -0.067 | 0.947 | 0.990 | Fitted |
| | *Blautia* | Feather meal vs. Sugar cane | 8 | 8 | 0.165 | 0.066 | 2.503 | 0.018 | 0.112 | Fitted |
| | *Blautia* | Beet pulp vs. Sugar cane | 8 | 8 | 0.004 | 0.066 | 0.062 | 0.951 | 0.990 | Fitted |
| | *Blautia* | HPMr vs. Sugar cane | 8 | 8 | 0.289 | 0.066 | 4.396 | <0.001 | 0.006 | Fitted |
| | *Fusobacterium* | Feather meal vs. Sugar cane | 8 | 8 | 0.340 | 0.146 | 2.327 | 0.027 | 0.112 | Fitted |
| | *Fusobacterium* | Beet pulp vs. Sugar cane | 8 | 8 | 0.065 | 0.146 | 0.446 | 0.659 | 0.824 | Fitted |
| | *Fusobacterium* | HPMr vs. Sugar cane | 8 | 8 | 0.152 | 0.146 | 1.038 | 0.308 | 0.514 | Fitted |
| | *Peptacetobacter hiranonis* | Feather meal vs. Sugar cane | 8 | 8 | 0.308 | 0.100 | 3.087 | 0.005 | 0.068 | Fitted |
| | *Peptacetobacter hiranonis* | Beet pulp vs. Sugar cane | 8 | 8 | 0.126 | 0.100 | 1.266 | 0.216 | 0.388 | Fitted |
| | *Peptacetobacter hiranonis* | HPMr vs. Sugar cane | 8 | 8 | 0.402 | 0.100 | 4.036 | <0.001 | 0.009 | Fitted |
| | *Bifidobacteriaceae* | Feather meal vs. Sugar cane | 8 | 8 | -1.348 | 0.527 | -2.558 | 0.016 | 0.112 | Fitted |
| | *Bifidobacteriaceae* | Beet pulp vs. Sugar cane | 8 | 8 | -0.239 | 0.527 | -0.454 | 0.653 | 0.824 | Fitted |

| Cohort | Core Bacteria | Comparison vs Reference | Comparison group N | Reference group N | Estimate | Standard error | t statistic | P value | BH adjusted P | Model error |
|---|---|---|---|---|---|---|---|---|---|---|
| | *Bifidobacteriaceae* | HPMr vs. Sugar cane | 8 | 8 | -1.241 | 0.527 | -2.356 | 0.026 | 0.112 | Fitted |
| | *Bacteroidales* | Feather meal vs. Sugar cane | 8 | 8 | -0.101 | 0.123 | -0.820 | 0.419 | 0.673 | Fitted |
| | *Bacteroidales* | Beet pulp vs. Sugar cane | 8 | 8 | -0.031 | 0.123 | -0.248 | 0.806 | 0.907 | Fitted |
| | *Bacteroidales* | HPMr vs. Sugar cane | 8 | 8 | -0.348 | 0.123 | -2.818 | 0.009 | 0.099 | Fitted |
| | *Clostridium perfringens* | Feather meal vs. Sugar cane | 8 | 8 | 0.319 | 0.827 | 0.386 | 0.702 | 0.854 | Fitted |
| | *Clostridium perfringens* | Beet pulp vs. Sugar cane | 8 | 8 | 1.202 | 0.827 | 1.454 | 0.157 | 0.323 | Fitted |
| | *Clostridium perfringens* | HPMr vs. Sugar cane | 8 | 8 | 1.053 | 0.827 | 1.274 | 0.213 | 0.388 | Fitted |
| | *Enterococcus* | Feather meal vs. Sugar cane | 8 | 8 | 0.134 | 0.398 | 0.338 | 0.738 | 0.874 | Fitted |
| | *Enterococcus* | Beet pulp vs. Sugar cane | 8 | 8 | 1.031 | 0.398 | 2.593 | 0.015 | 0.112 | Fitted |
| | *Enterococcus* | HPMr vs. Sugar cane | 8 | 8 | 0.611 | 0.398 | 1.536 | 0.136 | 0.322 | Fitted |
| | *Lactobacillus+Ligilactobacillus* | Feather meal vs. Sugar cane | 8 | 8 | -0.000 | 0.869 | -0.000 | 1.000 | 1.000 | Fitted |
| | *Lactobacillus+Ligilactobacillus* | Beet pulp vs. Sugar cane | 8 | 8 | 1.237 | 0.869 | 1.423 | 0.166 | 0.324 | Fitted |
| | *Lactobacillus+Ligilactobacillus* | HPMr vs. Sugar cane | 8 | 8 | 0.035 | 0.869 | 0.040 | 0.968 | 0.990 | Fitted |
| | *Oscillospiraceae* | Feather meal vs. Sugar cane | 8 | 8 | 0.171 | 0.118 | 1.451 | 0.158 | 0.323 | Fitted |
| | *Oscillospiraceae* | Beet pulp vs. Sugar cane | 8 | 8 | -0.091 | 0.118 | -0.770 | 0.448 | 0.695 | Fitted |
| | *Oscillospiraceae* | HPMr vs. Sugar cane | 8 | 8 | 0.211 | 0.118 | 1.787 | 0.085 | 0.272 | Fitted |
| | *Collinsella* | Feather meal vs. Sugar cane | 8 | 8 | 0.070 | 0.119 | 0.588 | 0.561 | 0.784 | Fitted |
| | *Collinsella* | Beet pulp vs. Sugar cane | 8 | 8 | 0.086 | 0.119 | 0.727 | 0.473 | 0.700 | Fitted |
| | *Collinsella* | HPMr vs. Sugar cane | 8 | 8 | 0.197 | 0.119 | 1.658 | 0.108 | 0.287 | Fitted |
| | *Megamonas* | Feather meal vs. Sugar cane | 8 | 8 | -0.848 | 0.346 | -2.450 | 0.021 | 0.112 | Fitted |
| | *Megamonas* | Beet pulp vs. Sugar cane | 8 | 8 | 0.196 | 0.346 | 0.567 | 0.575 | 0.784 | Fitted |
| | *Megamonas* | HPMr vs. Sugar cane | 8 | 8 | -0.830 | 0.346 | -2.401 | 0.023 | 0.112 | Fitted |
| **Canine acute diarrhea** | *Faecalibacterium* | AD vs. Healthy | 15 | 31 | -1.444 | 0.383 | -3.773 | <0.001 | 0.002 | Fitted |
| | *Turicibacter* | AD vs. Healthy | 15 | 31 | 0.233 | 0.346 | 0.674 | 0.504 | 0.630 | Fitted |
| | *Streptococcus* | AD vs. Healthy | 15 | 31 | 0.349 | 0.469 | 0.744 | 0.461 | 0.630 | Fitted |
| | *Enterobacteriaceae* | AD vs. Healthy | 15 | 31 | 1.617 | 0.590 | 2.740 | 0.009 | 0.022 | Fitted |
| | *Blautia* | AD vs. Healthy | 15 | 31 | -0.038 | 0.207 | -0.185 | 0.854 | 0.854 | Fitted |
| | *Fusobacterium* | AD vs. Healthy | 15 | 31 | -0.144 | 0.285 | -0.504 | 0.617 | 0.685 | Fitted |
| | *Peptacetobacter hiranonis* | AD vs. Healthy | 15 | 31 | 0.304 | 0.221 | 1.376 | 0.176 | 0.352 | Fitted |
| | *Bifidobacteriaceae* | AD vs. Healthy | 15 | 31 | 0.343 | 0.401 | 0.855 | 0.397 | 0.630 | Fitted |
| | *Bacteroidales* | AD vs. Healthy | 15 | 31 | -0.924 | 0.332 | -2.784 | 0.008 | 0.022 | Fitted |
| | *Clostridium perfringens* | AD vs. Healthy | 15 | 31 | 2.312 | 0.500 | 4.625 | <0.001 | <0.001 | Fitted |
| **Canine chronic enteropathy subset (41 samples)** | *Faecalibacterium* | CE vs. Healthy | 25 | 16 | -1.793 | 0.385 | -4.660 | <0.001 | <0.001 | Fitted |
| | *Turicibacter* | CE vs. Healthy | 25 | 16 | -0.365 | 0.372 | -0.980 | 0.333 | 0.410 | Fitted |
| | *Streptococcus* | CE vs. Healthy | 25 | 16 | 1.670 | 0.671 | 2.490 | 0.017 | 0.028 | Fitted |
| | *Enterobacteriaceae* | CE vs. Healthy | 25 | 16 | 2.454 | 0.555 | 4.420 | <0.001 | <0.001 | Fitted |
| | *Blautia* | CE vs. Healthy | 25 | 16 | -0.174 | 0.291 | -0.597 | 0.554 | 0.591 | Fitted |
| | *Fusobacterium* | CE vs. Healthy | 25 | 16 | -1.091 | 0.298 | -3.661 | <0.001 | 0.002 | Fitted |
| | *Peptacetobacter hiranonis* | CE vs. Healthy | 25 | 16 | -3.542 | 0.656 | -5.397 | <0.001 | <0.001 | Fitted |
| | *Bifidobacteriaceae* | CE vs. Healthy | 18 | 4 | 1.000 | 1.076 | 0.929 | 0.364 | 0.416 | Fitted |
| | *Bacteroidales* | CE vs. Healthy | 18 | 4 | -1.159 | 0.497 | -2.330 | 0.031 | 0.045 | Fitted |
| | *Clostridium perfringens* | CE vs. Healthy | 25 | 16 | 1.476 | 0.434 | 3.403 | 0.002 | 0.003 | Fitted |
| | *Enterococcus* | CE vs. Healthy | 25 | 16 | 1.293 | 0.362 | 3.567 | <0.001 | 0.002 | Fitted |
| | *Lactobacillus+Ligilactobacillus* | CE vs. Healthy | 25 | 16 | 1.800 | 0.400 | 4.499 | <0.001 | <0.001 | Fitted |
| | *Oscillospiraceae* | CE vs. Healthy | 25 | 16 | -0.552 | 0.279 | -1.979 | 0.055 | 0.074 | Fitted |

| Cohort | Core Bacteria | Comparison vs Reference | Comparison group N | Reference group N | Estimate | Standard error | t statistic | P value | BH adjusted P | Model error |
|---|---|---|---|---|---|---|---|---|---|---|
| | *Mediterraneibacter gnavus* | CE vs. Healthy | 25 | 16 | 0.009 | 0.355 | 0.025 | 0.980 | 0.980 | Fitted |
| | *Collinsella* | CE vs. Healthy | 25 | 16 | -2.530 | 0.496 | -5.099 | <0.001 | <0.001 | Fitted |
| | *Megamonas* | CE vs. Healthy | 25 | 16 | -2.940 | 0.732 | -4.015 | <0.001 | <0.001 | Fitted |

**Supplementary Table S4.** Linear model results for sequencing-based rCLR abundances equivalent to individual qPCR assays for group comparisons within each cohort. For the canine and feline nutrition studies, comparisons were made against a reference group (PBM-C and sugar cane, respectively). Canine diets: PBM-C and PBM-H, 100% poultry by-product meal (PBM) extruded with controlled or high specific mechanical energy (SME); HPM-C and HPM-H, 100% hydrolyzed PBM (HPM) at controlled or high SME; 50HPM-C and 50HPM-H, 50% HPM and 50% PBM at controlled or high SME. For the canine acute diarrhea and chronic enteropathy cohorts comparisons were made against the healthy group. Models for the chronic enteropathy cohort subset also include DNA extraction kit as a covariate. P-values were adjusted with Benjamini-Hochberg within each cohort and model fit errors are reported. Results from models with fit errors are not considered statistically significant.

| Cohort | qPCR target | Comparison vs Reference | Comparison group N | Reference group N | Estimate | Standard error | t statistic | P value | BH adjusted P | Model error |
|---|---|---|---|---|---|---|---|---|---|---|
| **Canine nutrition** | *Faecalibacterium* | PBM-H vs. PBM-C | 8 | 8 | 0.840 | 0.746 | 1.126 | 0.267 | 0.691 | Fitted |
| | *Faecalibacterium* | HPM-C vs. PBM-C | 7 | 8 | -0.291 | 0.773 | -0.376 | 0.709 | 0.939 | Fitted |
| | *Faecalibacterium* | HPM-H vs. PBM-C | 8 | 8 | -0.195 | 0.746 | -0.261 | 0.795 | 0.964 | Fitted |
| | *Faecalibacterium* | 50HPM-C vs. PBM-C | 8 | 8 | 0.387 | 0.746 | 0.519 | 0.607 | 0.919 | Fitted |
| | *Faecalibacterium* | 50HPM-H vs. PBM-C | 8 | 8 | 0.220 | 0.746 | 0.295 | 0.770 | 0.954 | Fitted |
| | *Turicibacter* | PBM-H vs. PBM-C | 8 | 8 | -0.804 | 0.805 | -0.999 | 0.324 | 0.738 | Fitted |
| | *Turicibacter* | HPM-C vs. PBM-C | 8 | 8 | 0.392 | 0.805 | 0.487 | 0.629 | 0.919 | Fitted |
| | *Turicibacter* | HPM-H vs. PBM-C | 8 | 8 | -0.155 | 0.805 | -0.192 | 0.849 | 0.967 | Fitted |
| | *Turicibacter* | 50HPM-C vs. PBM-C | 8 | 8 | 0.054 | 0.805 | 0.067 | 0.947 | 0.981 | Fitted |
| | *Turicibacter* | 50HPM-H vs. PBM-C | 8 | 8 | -1.141 | 0.805 | -1.418 | 0.164 | 0.651 | Fitted |
| | *Streptococcus* | PBM-H vs. PBM-C | 6 | 5 | 2.305 | 1.670 | 1.380 | 0.179 | 0.651 | Fitted |
| | *Streptococcus* | HPM-C vs. PBM-C | 8 | 5 | 6.368 | 1.572 | 4.050 | <0.001 | **0.010** | Fitted |
| | *Streptococcus* | HPM-H vs. PBM-C | 7 | 5 | 4.563 | 1.615 | 2.825 | 0.009 | 0.164 | Fitted |
| | *Streptococcus* | 50HPM-C vs. PBM-C | 5 | 5 | 1.114 | 1.744 | 0.639 | 0.528 | 0.860 | Fitted |
| | *Streptococcus* | 50HPM-H vs. PBM-C | 3 | 5 | 1.616 | 2.014 | 0.802 | 0.429 | 0.815 | Fitted |
| | *Enterobacteriaceae* | PBM-H vs. PBM-C | 5 | 8 | 0.067 | 0.994 | 0.067 | 0.947 | 0.981 | Fitted |
| | *Enterobacteriaceae* | HPM-C vs. PBM-C | 6 | 8 | 0.326 | 0.941 | 0.347 | 0.731 | 0.947 | Fitted |
| | *Enterobacteriaceae* | HPM-H vs. PBM-C | 7 | 8 | 0.554 | 0.902 | 0.614 | 0.544 | 0.861 | Fitted |
| | *Enterobacteriaceae* | 50HPM-C vs. PBM-C | 5 | 8 | -1.235 | 0.994 | -1.242 | 0.224 | 0.651 | Fitted |
| | *Enterobacteriaceae* | 50HPM-H vs. PBM-C | 5 | 8 | -0.045 | 0.994 | -0.045 | 0.964 | 0.982 | Fitted |
| | *Blautia* | PBM-H vs. PBM-C | 8 | 8 | -0.006 | 0.413 | -0.013 | 0.989 | 0.989 | Fitted |
| | *Blautia* | HPM-C vs. PBM-C | 8 | 8 | -0.791 | 0.413 | -1.918 | 0.062 | 0.651 | Fitted |
| | *Blautia* | HPM-H vs. PBM-C | 8 | 8 | 0.352 | 0.413 | 0.852 | 0.399 | 0.785 | Fitted |
| | *Blautia* | 50HPM-C vs. PBM-C | 8 | 8 | 0.304 | 0.413 | 0.737 | 0.465 | 0.829 | Fitted |
| | *Blautia* | 50HPM-H vs. PBM-C | 8 | 8 | 0.556 | 0.413 | 1.347 | 0.185 | 0.651 | Fitted |
| | *Fusobacterium* | PBM-H vs. PBM-C | 8 | 8 | -0.260 | 0.816 | -0.319 | 0.752 | 0.952 | Fitted |
| | *Fusobacterium* | HPM-C vs. PBM-C | 8 | 8 | -3.317 | 0.816 | -4.066 | <0.001 | **0.010** | Fitted |
| | *Fusobacterium* | HPM-H vs. PBM-C | 8 | 8 | -0.311 | 0.816 | -0.382 | 0.705 | 0.939 | Fitted |
| | *Fusobacterium* | 50HPM-C vs. PBM-C | 8 | 8 | -0.694 | 0.816 | -0.851 | 0.399 | 0.785 | Fitted |
| | *Fusobacterium* | 50HPM-H vs. PBM-C | 8 | 8 | -0.607 | 0.816 | -0.743 | 0.461 | 0.829 | Fitted |
| | *Bifidobacteriaceae* | PBM-H vs. PBM-C | 0 | 1 | | | | | | Not estimable |
| | *Bifidobacteriaceae* | HPM-C vs. PBM-C | 4 | 1 | -2.347 | 1.828 | -1.284 | 0.240 | 0.651 | Fitted |
| | *Bifidobacteriaceae* | HPM-H vs. PBM-C | 5 | 1 | -2.331 | 1.791 | -1.302 | 0.234 | 0.651 | Fitted |
| | *Bifidobacteriaceae* | 50HPM-C vs. PBM-C | 0 | 1 | | | | | | Not estimable |
| | *Bifidobacteriaceae* | 50HPM-H vs. PBM-C | 0 | 1 | | | | | | Not estimable |
| | *Bacteroidales* | PBM-H vs. PBM-C | 8 | 8 | 0.285 | 0.713 | 0.400 | 0.691 | 0.939 | Fitted |
| | *Bacteroidales* | HPM-C vs. PBM-C | 8 | 8 | -1.072 | 0.713 | -1.504 | 0.140 | 0.651 | Fitted |

| Cohort | qPCR target | Comparison vs Reference | Comparison group N | Reference group N | Estimate | Standard error | t statistic | P value | BH adjusted P | Model error |
|---|---|---|---|---|---|---|---|---|---|---|
| | *Bacteroidales* | HPM-H vs. PBM-C | 8 | 8 | 0.326 | 0.713 | 0.458 | 0.649 | 0.925 | Fitted |
| | *Bacteroidales* | 50HPM-C vs. PBM-C | 8 | 8 | -0.475 | 0.713 | -0.666 | 0.509 | 0.860 | Fitted |
| | *Bacteroidales* | 50HPM-H vs. PBM-C | 8 | 8 | 0.613 | 0.713 | 0.859 | 0.395 | 0.785 | Fitted |
| | *Clostridium perfringens* | PBM-H vs. PBM-C | 4 | 6 | -1.232 | 0.962 | -1.281 | 0.219 | 0.651 | Fitted |
| | *Clostridium perfringens* | HPM-C vs. PBM-C | 2 | 6 | -0.250 | 1.216 | -0.205 | 0.840 | 0.967 | Fitted |
| | *Clostridium perfringens* | HPM-H vs. PBM-C | 2 | 6 | -0.164 | 1.216 | -0.135 | 0.894 | 0.980 | Fitted |
| | *Clostridium perfringens* | 50HPM-C vs. PBM-C | 3 | 6 | -2.045 | 1.053 | -1.941 | 0.070 | 0.651 | Fitted |
| | *Clostridium perfringens* | 50HPM-H vs. PBM-C | 5 | 6 | -0.953 | 0.902 | -1.056 | 0.306 | 0.728 | Fitted |
| | *Megamonas* | PBM-H vs. PBM-C | 6 | 6 | 0.120 | 0.735 | 0.163 | 0.872 | 0.974 | Fitted |
| | *Megamonas* | HPM-C vs. PBM-C | 6 | 6 | 1.006 | 0.735 | 1.369 | 0.182 | 0.651 | Fitted |
| | *Megamonas* | HPM-H vs. PBM-C | 6 | 6 | 1.116 | 0.735 | 1.518 | 0.140 | 0.651 | Fitted |
| | *Megamonas* | 50HPM-C vs. PBM-C | 4 | 6 | -0.791 | 0.822 | -0.963 | 0.343 | 0.753 | Fitted |
| | *Megamonas* | 50HPM-H vs. PBM-C | 7 | 6 | 0.466 | 0.708 | 0.658 | 0.516 | 0.860 | Fitted |
| | *Mediterraneibacter gnavus* | PBM-H vs. PBM-C | 1 | 2 | 0.154 | 1.621 | 0.095 | 0.926 | 0.981 | Fitted |
| | *Mediterraneibacter gnavus* | HPM-C vs. PBM-C | 4 | 2 | 1.703 | 1.146 | 1.486 | 0.160 | 0.651 | Fitted |
| | *Mediterraneibacter gnavus* | HPM-H vs. PBM-C | 5 | 2 | 1.849 | 1.107 | 1.669 | 0.117 | 0.651 | Fitted |
| | *Mediterraneibacter gnavus* | 50HPM-C vs. PBM-C | 3 | 2 | 0.281 | 1.208 | 0.233 | 0.819 | 0.967 | Fitted |
| | *Mediterraneibacter gnavus* | 50HPM-H vs. PBM-C | 5 | 2 | 0.564 | 1.107 | 0.510 | 0.618 | 0.919 | Fitted |
| **Feline nutrition** | *Faecalibacterium* | Feather meal vs. Sugar cane | 7 | 7 | 0.137 | 0.408 | 0.335 | 0.740 | 0.938 | Fitted |
| | *Faecalibacterium* | Beet pulp vs. Sugar cane | 8 | 7 | -0.125 | 0.395 | -0.315 | 0.755 | 0.938 | Fitted |
| | *Faecalibacterium* | HPMr vs. Sugar cane | 8 | 7 | -0.269 | 0.395 | -0.680 | 0.502 | 0.728 | Fitted |
| | *Turicibacter* | Feather meal vs. Sugar cane | 3 | 0 | | | | | | Not estimable |
| | *Turicibacter* | Beet pulp vs. Sugar cane | 5 | 0 | | | | | | Not estimable |
| | *Turicibacter* | HPMr vs. Sugar cane | 3 | 0 | | | | | | Not estimable |
| | *Streptococcus* | Feather meal vs. Sugar cane | 6 | 4 | 1.055 | 1.408 | 0.749 | 0.464 | 0.728 | Fitted |
| | *Streptococcus* | Beet pulp vs. Sugar cane | 4 | 4 | 1.287 | 1.542 | 0.835 | 0.415 | 0.728 | Fitted |
| | *Streptococcus* | HPMr vs. Sugar cane | 7 | 4 | 1.683 | 1.367 | 1.231 | 0.235 | 0.549 | Fitted |
| | *Enterobacteriaceae* | Feather meal vs. Sugar cane | 5 | 3 | 0.366 | 1.315 | 0.278 | 0.786 | 0.938 | Fitted |
| | *Enterobacteriaceae* | Beet pulp vs. Sugar cane | 5 | 3 | 0.158 | 1.315 | 0.120 | 0.907 | 0.983 | Fitted |
| | *Enterobacteriaceae* | HPMr vs. Sugar cane | 2 | 3 | 1.288 | 1.644 | 0.784 | 0.450 | 0.728 | Fitted |
| | *Blautia* | Feather meal vs. Sugar cane | 8 | 8 | 0.141 | 0.188 | 0.748 | 0.461 | 0.728 | Fitted |
| | *Blautia* | Beet pulp vs. Sugar cane | 8 | 8 | 0.009 | 0.188 | 0.049 | 0.961 | 0.983 | Fitted |
| | *Blautia* | HPMr vs. Sugar cane | 8 | 8 | 0.366 | 0.188 | 1.946 | 0.062 | 0.324 | Fitted |
| | *Fusobacterium* | Feather meal vs. Sugar cane | 6 | 4 | 2.043 | 1.193 | 1.712 | 0.118 | 0.391 | Fitted |
| | *Fusobacterium* | Beet pulp vs. Sugar cane | 1 | 4 | 2.849 | 2.066 | 1.379 | 0.198 | 0.529 | Fitted |
| | *Fusobacterium* | HPMr vs. Sugar cane | 3 | 4 | 1.873 | 1.412 | 1.327 | 0.214 | 0.529 | Fitted |
| | *Bifidobacteriaceae* | Feather meal vs. Sugar cane | 8 | 8 | -2.409 | 0.739 | -3.261 | 0.003 | **0.030** | Fitted |
| | *Bifidobacteriaceae* | Beet pulp vs. Sugar cane | 8 | 8 | -0.772 | 0.739 | -1.044 | 0.305 | 0.641 | Fitted |
| | *Bifidobacteriaceae* | HPMr vs. Sugar cane | 8 | 8 | -2.353 | 0.739 | -3.185 | 0.004 | **0.030** | Fitted |
| | *Bacteroidales* | Feather meal vs. Sugar cane | 8 | 8 | -0.269 | 0.393 | -0.683 | 0.500 | 0.728 | Fitted |
| | *Bacteroidales* | Beet pulp vs. Sugar cane | 8 | 8 | -0.680 | 0.393 | -1.730 | 0.095 | 0.391 | Fitted |
| | *Bacteroidales* | HPMr vs. Sugar cane | 8 | 8 | -1.252 | 0.393 | -3.181 | 0.004 | 0.030 | Fitted |
| | *Clostridium perfringens* | Feather meal vs. Sugar cane | 6 | 6 | 0.804 | 1.094 | 0.735 | 0.470 | 0.728 | Fitted |
| | *Clostridium perfringens* | Beet pulp vs. Sugar cane | 7 | 6 | 1.579 | 1.055 | 1.497 | 0.149 | 0.446 | Fitted |
| | *Clostridium perfringens* | HPMr vs. Sugar cane | 7 | 6 | 1.702 | 1.055 | 1.614 | 0.121 | 0.391 | Fitted |

| Cohort | qPCR target | Comparison vs Reference | Comparison group N | Reference group N | Estimate | Standard error | t statistic | P value | BH adjusted P | Model error |
|---|---|---|---|---|---|---|---|---|---|---|
| | *Enterococcus* | Feather meal vs. Sugar cane | 8 | 8 | 0.253 | 0.959 | 0.264 | 0.794 | 0.938 | Fitted |
| | *Enterococcus* | Beet pulp vs. Sugar cane | 8 | 8 | 1.923 | 0.959 | 2.005 | 0.055 | 0.324 | Fitted |
| | *Enterococcus* | HPMr vs. Sugar cane | 7 | 8 | 1.674 | 0.993 | 1.686 | 0.103 | 0.391 | Fitted |
| | *Lactobacillus+Ligilactobacillus* | Feather meal vs. Sugar cane | 3 | 3 | 0.050 | 1.946 | 0.026 | 0.980 | 0.983 | Fitted |
| | *Lactobacillus+Ligilactobacillus* | Beet pulp vs. Sugar cane | 6 | 3 | 0.264 | 1.685 | 0.157 | 0.878 | 0.983 | Fitted |
| | *Lactobacillus+Ligilactobacillus* | HPMr vs. Sugar cane | 3 | 3 | 1.617 | 1.946 | 0.831 | 0.424 | 0.728 | Fitted |
| | *Oscillospiraceae* | Feather meal vs. Sugar cane | 8 | 8 | 0.241 | 0.288 | 0.837 | 0.410 | 0.728 | Fitted |
| | *Oscillospiraceae* | Beet pulp vs. Sugar cane | 8 | 8 | -0.318 | 0.288 | -1.105 | 0.279 | 0.616 | Fitted |
| | *Oscillospiraceae* | HPMr vs. Sugar cane | 8 | 8 | -0.168 | 0.288 | -0.583 | 0.564 | 0.790 | Fitted |
| | *Collinsella* | Feather meal vs. Sugar cane | 8 | 8 | -0.007 | 0.320 | -0.022 | 0.983 | 0.983 | Fitted |
| | *Collinsella* | Beet pulp vs. Sugar cane | 8 | 8 | -0.029 | 0.320 | -0.090 | 0.929 | 0.983 | Fitted |
| | *Collinsella* | HPMr vs. Sugar cane | 8 | 8 | -0.090 | 0.320 | -0.282 | 0.780 | 0.938 | Fitted |
| | *Megamonas* | Feather meal vs. Sugar cane | 8 | 8 | -1.286 | 0.603 | -2.131 | 0.042 | 0.294 | Fitted |
| | *Megamonas* | Beet pulp vs. Sugar cane | 8 | 8 | 0.151 | 0.603 | 0.250 | 0.804 | 0.938 | Fitted |
| | *Megamonas* | HPMr vs. Sugar cane | 8 | 8 | -1.019 | 0.603 | -1.688 | 0.102 | 0.391 | Fitted |
| **Canine acute diarrhea** | *Faecalibacterium* | AD vs. Healthy | 1 | 10 | 2.007 | 1.527 | 1.314 | 0.221 | 0.443 | Fitted |
| | *Turicibacter* | AD vs. Healthy | 3 | 8 | -0.093 | 0.849 | -0.109 | 0.916 | 0.916 | Fitted |
| | *Streptococcus* | AD vs. Healthy | 7 | 9 | -1.132 | 1.657 | -0.683 | 0.506 | 0.632 | Fitted |
| | *Enterobacteriaceae* | AD vs. Healthy | 11 | 14 | 1.984 | 0.856 | 2.318 | 0.030 | **0.074** | Fitted |
| | *Blautia* | AD vs. Healthy | 12 | 31 | -0.466 | 0.619 | -0.754 | 0.455 | 0.632 | Fitted |
| | *Fusobacterium* | AD vs. Healthy | 10 | 25 | -0.773 | 0.797 | -0.969 | 0.339 | 0.566 | Fitted |
| | *Peptacetobacter hiranonis* | AD vs. Healthy | 12 | 30 | 1.137 | 0.491 | 2.316 | 0.026 | 0.074 | Fitted |
| | *Bifidobacteriaceae* | AD vs. Healthy | 3 | 6 | -0.968 | 1.878 | -0.516 | 0.622 | 0.691 | Fitted |
| | *Bacteroidales* | AD vs. Healthy | 7 | 31 | -2.093 | 0.725 | -2.886 | 0.007 | 0.033 | Fitted |
| | *Clostridium perfringens* | AD vs. Healthy | 13 | 4 | 3.605 | 0.910 | 3.960 | 0.001 | **0.013** | Fitted |
| **Canine chronic enteropathy subset (41 samples)** | *Faecalibacterium* | CE vs. Healthy | 4 | 11 | 1.036 | 1.475 | 0.703 | 0.496 | 0.661 | Fitted |
| | *Turicibacter* | CE vs. Healthy | 14 | 10 | -0.152 | 0.999 | -0.152 | 0.880 | 0.978 | Fitted |
| | *Streptococcus* | CE vs. Healthy | 24 | 7 | 3.426 | 1.226 | 2.793 | 0.009 | **0.050** | Fitted |
| | *Enterobacteriaceae* | CE vs. Healthy | 23 | 6 | 4.518 | 1.041 | 4.339 | <0.001 | **0.003** | Fitted |
| | *Blautia* | CE vs. Healthy | 19 | 16 | -0.036 | 0.560 | -0.064 | 0.950 | 0.978 | Fitted |
| | *Fusobacterium* | CE vs. Healthy | 17 | 14 | -1.079 | 0.834 | -1.293 | 0.207 | 0.340 | Fitted |
| | *Peptacetobacter hiranonis* | CE vs. Healthy | 11 | 16 | -1.944 | 0.967 | -2.010 | 0.056 | 0.149 | Fitted |
| | *Bifidobacteriaceae* | CE vs. Healthy | 13 | 7 | 3.579 | 1.204 | 2.973 | 0.009 | 0.050 | Fitted |
| | *Bacteroidales* | CE vs. Healthy | 17 | 16 | -1.244 | 0.937 | -1.328 | 0.194 | 0.340 | Fitted |
| | *Clostridium perfringens* | CE vs. Healthy | 21 | 6 | 1.844 | 1.123 | 1.642 | 0.114 | 0.260 | Fitted |
| | *Enterococcus* | CE vs. Healthy | 16 | 3 | 0.051 | 1.825 | 0.028 | 0.978 | 0.978 | Fitted |
| | *Lactobacillus+Ligilactobacillus* | CE vs. Healthy | 12 | 7 | 3.526 | 1.351 | 2.609 | 0.019 | 0.076 | Fitted |
| | *Oscillospiraceae* | CE vs. Healthy | 21 | 16 | -1.106 | 0.871 | -1.271 | 0.212 | 0.340 | Fitted |
| | *Mediterraneibacter gnavus* | CE vs. Healthy | 22 | 16 | 0.302 | 0.643 | 0.469 | 0.642 | 0.790 | Fitted |
| | *Collinsella* | CE vs. Healthy | 11 | 16 | -1.884 | 0.804 | -2.343 | 0.028 | 0.089 | Fitted |
| | *Megamonas* | CE vs. Healthy | 11 | 16 | -1.263 | 1.150 | -1.097 | 0.283 | 0.412 | Fitted |

**Supplementary Table S5.** Associations from MaAsLin 3 abundance model for sequencing-based relative abundances for group comparisons within each cohort. Models were only fit for taxa matching a qPCR target of interest. For the canine and feline nutrition studies, comparisons were made against a reference group (PBM-C and sugar cane, respectively). Canine diets: PBM-C and PBM-H, 100% poultry by-product meal (PBM) extruded with controlled or high specific mechanical energy (SME); HPM-C and HPM-H, 100% hydrolyzed PBM (HPM) at controlled or high SME; 50HPM-C and 50HPM-H, 50% HPM and 50% PBM at controlled or high SME. For the canine acute diarrhea and chronic enteropathy cohorts comparisons were made against the healthy group. Models for the chronic enteropathy cohort subset also include DNA extraction kit as a covariate; Benjamini-Hochberg adjustment covers the group terms only. P-values were adjusted with Benjamini-Hochberg within each cohort and model fit errors are reported. Results from models with fit errors are not considered statistically significant.

| Cohort | qPCR target | Comparison vs Reference | Comparison group N | Reference group N | B Coefficient | Standard error | P value | BH adjusted P | Model error |
|---|---|---|---|---|---|---|---|---|---|
| **Canine nutrition** | *Faecalibacterium* | PBM-H vs. PBM-C | 8 | 8 | 0.783 | 1.163 | 0.505 | 0.926 | Fitted |
| | *Faecalibacterium* | HPM-C vs. PBM-C | 7 | 8 | -1.083 | 1.204 | 0.373 | 0.926 | Fitted |
| | *Faecalibacterium* | HPM-H vs. PBM-C | 8 | 8 | -0.872 | 1.163 | 0.458 | 0.926 | Fitted |
| | *Faecalibacterium* | 50HPM-C vs. PBM-C | 8 | 8 | 0.220 | 1.163 | 0.851 | 0.979 | Fitted |
| | *Faecalibacterium* | 50HPM-H vs. PBM-C | 8 | 8 | -0.092 | 1.163 | 0.937 | 0.979 | Fitted |
| | *Turicibacter* | PBM-H vs. PBM-C | 8 | 8 | -1.589 | 1.220 | 0.200 | 0.759 | Fitted |
| | *Turicibacter* | HPM-C vs. PBM-C | 8 | 8 | -0.235 | 1.220 | 0.848 | 0.979 | Fitted |
| | *Turicibacter* | HPM-H vs. PBM-C | 8 | 8 | -0.814 | 1.220 | 0.509 | 0.926 | Fitted |
| | *Turicibacter* | 50HPM-C vs. PBM-C | 8 | 8 | -0.260 | 1.220 | 0.832 | 0.979 | Fitted |
| | *Turicibacter* | 50HPM-H vs. PBM-C | 8 | 8 | -2.056 | 1.220 | 0.099 | 0.644 | Fitted |
| | *Streptococcus* | PBM-H vs. PBM-C | 6 | 5 | 2.734 | 2.299 | 0.244 | 0.819 | Fitted |
| | *Streptococcus* | HPM-C vs. PBM-C | 8 | 5 | 8.265 | 2.164 | <0.001 | **0.019** | Fitted |
| | *Streptococcus* | HPM-H vs. PBM-C | 7 | 5 | 5.822 | 2.223 | 0.014 | 0.160 | Fitted |
| | *Streptococcus* | 50HPM-C vs. PBM-C | 5 | 5 | 0.927 | 2.401 | 0.702 | 0.979 | Fitted |
| | *Streptococcus* | 50HPM-H vs. PBM-C | 3 | 5 | 1.689 | 2.773 | 0.547 | 0.926 | Fitted |
| | *Enterobacteriaceae* | PBM-H vs. PBM-C | 5 | 8 | -0.496 | 1.390 | 0.723 | 0.979 | Fitted |
| | *Enterobacteriaceae* | HPM-C vs. PBM-C | 6 | 8 | -0.044 | 1.316 | 0.973 | 0.979 | Fitted |
| | *Enterobacteriaceae* | HPM-H vs. PBM-C | 7 | 8 | 0.297 | 1.262 | 0.816 | 0.979 | Fitted |
| | *Enterobacteriaceae* | 50HPM-C vs. PBM-C | 5 | 8 | -2.069 | 1.390 | 0.147 | 0.644 | Fitted |
| | *Enterobacteriaceae* | 50HPM-H vs. PBM-C | 5 | 8 | -0.674 | 1.390 | 0.631 | 0.979 | Fitted |
| | *Blautia* | PBM-H vs. PBM-C | 8 | 8 | -0.437 | 0.684 | 0.526 | 0.926 | Fitted |
| | *Blautia* | HPM-C vs. PBM-C | 8 | 8 | -1.942 | 0.684 | 0.007 | 0.099 | Fitted |
| | *Blautia* | HPM-H vs. PBM-C | 8 | 8 | -0.083 | 0.684 | 0.904 | 0.979 | Fitted |
| | *Blautia* | 50HPM-C vs. PBM-C | 8 | 8 | 0.100 | 0.684 | 0.885 | 0.979 | Fitted |
| | *Blautia* | 50HPM-H vs. PBM-C | 8 | 8 | 0.392 | 0.684 | 0.569 | 0.927 | Fitted |
| | *Fusobacterium* | PBM-H vs. PBM-C | 8 | 8 | -0.804 | 1.181 | 0.500 | 0.926 | Fitted |
| | *Fusobacterium* | HPM-C vs. PBM-C | 8 | 8 | -5.586 | 1.181 | <0.001 | **0.001** | Fitted |
| | *Fusobacterium* | HPM-H vs. PBM-C | 8 | 8 | -1.039 | 1.181 | 0.384 | 0.926 | Fitted |
| | *Fusobacterium* | 50HPM-C vs. PBM-C | 8 | 8 | -1.341 | 1.181 | 0.263 | 0.833 | Fitted |
| | *Fusobacterium* | 50HPM-H vs. PBM-C | 8 | 8 | -1.285 | 1.181 | 0.283 | 0.849 | Fitted |
| | *Bifidobacteriaceae* | PBM-H vs. PBM-C | 0 | 1 | | | | | Model error: Fitting error (NA p-value returned from fitting procedure) |
| | *Bifidobacteriaceae* | HPM-C vs. PBM-C | 4 | 1 | -3.969 | 2.394 | 0.141 | 0.644 | Fitted |
| | *Bifidobacteriaceae* | HPM-H vs. PBM-C | 5 | 1 | -3.989 | 2.346 | 0.133 | 0.644 | Fitted |

| Cohort | qPCR target | Comparison vs Reference | Comparison group N | Reference group N | B Coefficient | Standard error | P value | BH adjusted P | Model error |
|---|---|---|---|---|---|---|---|---|---|
| | *Bifidobacteriaceae* | 50HPM-C vs. PBM-C | 0 | 1 | | | | | Model error: Fitting error (NA p-value returned from fitting procedure) |
| | *Bifidobacteriaceae* | 50HPM-H vs. PBM-C | 0 | 1 | | | | | Model error: Fitting error (NA p-value returned from fitting procedure) |
| | *Bacteroidales* | PBM-H vs. PBM-C | 8 | 8 | -0.031 | 1.141 | 0.979 | 0.979 | Fitted |
| | *Bacteroidales* | HPM-C vs. PBM-C | 8 | 8 | -2.391 | 1.141 | 0.042 | 0.343 | Fitted |
| | *Bacteroidales* | HPM-H vs. PBM-C | 8 | 8 | -0.067 | 1.141 | 0.953 | 0.979 | Fitted |
| | *Bacteroidales* | 50HPM-C vs. PBM-C | 8 | 8 | -0.842 | 1.141 | 0.465 | 0.926 | Fitted |
| | *Bacteroidales* | 50HPM-H vs. PBM-C | 8 | 8 | 0.204 | 1.141 | 0.859 | 0.979 | Fitted |
| | *Clostridium perfringens* | PBM-H vs. PBM-C | 4 | 6 | -2.313 | 1.363 | 0.109 | 0.644 | Fitted |
| | *Clostridium perfringens* | HPM-C vs. PBM-C | 2 | 6 | -1.524 | 1.724 | 0.390 | 0.926 | Fitted |
| | *Clostridium perfringens* | HPM-H vs. PBM-C | 2 | 6 | -1.047 | 1.724 | 0.552 | 0.926 | Fitted |
| | *Clostridium perfringens* | 50HPM-C vs. PBM-C | 3 | 6 | -3.346 | 1.493 | 0.040 | 0.343 | Fitted |
| | *Clostridium perfringens* | 50HPM-H vs. PBM-C | 5 | 6 | -2.077 | 1.279 | 0.124 | 0.644 | Fitted |
| | *Megamonas* | PBM-H vs. PBM-C | 6 | 6 | -0.198 | 1.130 | 0.862 | 0.979 | Fitted |
| | *Megamonas* | HPM-C vs. PBM-C | 6 | 6 | 0.689 | 1.130 | 0.547 | 0.926 | Fitted |
| | *Megamonas* | HPM-H vs. PBM-C | 6 | 6 | 0.891 | 1.130 | 0.436 | 0.926 | Fitted |
| | *Megamonas* | 50HPM-C vs. PBM-C | 4 | 6 | -1.227 | 1.263 | 0.339 | 0.926 | Fitted |
| | *Megamonas* | 50HPM-H vs. PBM-C | 7 | 6 | 0.190 | 1.088 | 0.863 | 0.979 | Fitted |
| | *Mediterraneibacter gnavus* | PBM-H vs. PBM-C | 1 | 2 | -0.397 | 2.040 | 0.848 | 0.979 | Fitted |
| | *Mediterraneibacter gnavus* | HPM-C vs. PBM-C | 4 | 2 | 2.049 | 1.443 | 0.177 | 0.722 | Fitted |
| | *Mediterraneibacter gnavus* | HPM-H vs. PBM-C | 5 | 2 | 1.818 | 1.394 | 0.213 | 0.759 | Fitted |
| | *Mediterraneibacter gnavus* | 50HPM-C vs. PBM-C | 3 | 2 | -0.186 | 1.521 | 0.905 | 0.979 | Fitted |
| | *Mediterraneibacter gnavus* | 50HPM-H vs. PBM-C | 5 | 2 | 0.263 | 1.394 | 0.853 | 0.979 | Fitted |
| **Feline nutrition** | *Faecalibacterium* | Feather meal vs. Sugar cane | 7 | 7 | 0.136 | 0.663 | 0.839 | 0.927 | Fitted |
| | *Faecalibacterium* | Beet pulp vs. Sugar cane | 8 | 7 | -0.336 | 0.642 | 0.606 | 0.820 | Fitted |
| | *Faecalibacterium* | HPMr vs. Sugar cane | 8 | 7 | -0.545 | 0.642 | 0.404 | 0.642 | Fitted |
| | *Turicibacter* | Feather meal vs. Sugar cane | 3 | 0 | | | | | Model error: No data points have the baseline factor level |
| | *Turicibacter* | Beet pulp vs. Sugar cane | 5 | 0 | | | | | Model error: No data points have the baseline factor level |
| | *Turicibacter* | HPMr vs. Sugar cane | 3 | 0 | | | | | Model error: No data points have the baseline factor level |
| | *Streptococcus* | Feather meal vs. Sugar cane | 6 | 4 | 1.884 | 2.014 | 0.362 | 0.609 | Fitted |
| | *Streptococcus* | Beet pulp vs. Sugar cane | 4 | 4 | 1.852 | 2.206 | 0.413 | 0.642 | Fitted |
| | *Streptococcus* | HPMr vs. Sugar cane | 7 | 4 | 2.522 | 1.955 | 0.214 | 0.500 | Fitted |
| | *Enterobacteriaceae* | Feather meal vs. Sugar cane | 5 | 3 | 0.788 | 1.947 | 0.693 | 0.856 | Fitted |
| | *Enterobacteriaceae* | Beet pulp vs. Sugar cane | 5 | 3 | 0.585 | 1.947 | 0.769 | 0.896 | Fitted |
| | *Enterobacteriaceae* | HPMr vs. Sugar cane | 2 | 3 | 1.927 | 2.434 | 0.445 | 0.659 | Fitted |
| | *Blautia* | Feather meal vs. Sugar cane | 8 | 8 | 0.199 | 0.212 | 0.356 | 0.609 | Fitted |
| | *Blautia* | Beet pulp vs. Sugar cane | 8 | 8 | -0.066 | 0.212 | 0.758 | 0.896 | Fitted |
| | *Blautia* | HPMr vs. Sugar cane | 8 | 8 | 0.447 | 0.212 | 0.044 | 0.267 | Fitted |
| | *Fusobacterium* | Feather meal vs. Sugar cane | 6 | 4 | 2.910 | 1.783 | 0.134 | 0.393 | Fitted |
| | *Fusobacterium* | Beet pulp vs. Sugar cane | 1 | 4 | 4.701 | 3.089 | 0.159 | 0.393 | Fitted |

| Cohort | qPCR target | Comparison vs Reference | Comparison group N | Reference group N | B Coefficient | Standard error | P value | BH adjusted P | Model error |
|---|---|---|---|---|---|---|---|---|---|
| | *Fusobacterium* | HPMr vs. Sugar cane | 3 | 4 | 2.453 | 2.110 | 0.272 | 0.544 | Fitted |
| | *Bifidobacteriaceae* | Feather meal vs. Sugar cane | 8 | 8 | -3.496 | 1.008 | 0.002 | **0.015** | Fitted |
| | *Bifidobacteriaceae* | Beet pulp vs. Sugar cane | 8 | 8 | -1.149 | 1.008 | 0.264 | 0.544 | Fitted |
| | *Bifidobacteriaceae* | HPMr vs. Sugar cane | 8 | 8 | -3.469 | 1.008 | 0.002 | **0.015** | Fitted |
| | *Bacteroidales* | Feather meal vs. Sugar cane | 8 | 8 | -0.540 | 0.448 | 0.238 | 0.527 | Fitted |
| | *Bacteroidales* | Beet pulp vs. Sugar cane | 8 | 8 | -0.701 | 0.448 | 0.129 | 0.393 | Fitted |
| | *Bacteroidales* | HPMr vs. Sugar cane | 8 | 8 | -1.739 | 0.448 | <0.001 | 0.008 | Fitted |
| | *Clostridium perfringens* | Feather meal vs. Sugar cane | 6 | 6 | 1.209 | 1.647 | 0.471 | 0.659 | Fitted |
| | *Clostridium perfringens* | Beet pulp vs. Sugar cane | 7 | 6 | 2.382 | 1.587 | 0.148 | 0.393 | Fitted |
| | *Clostridium perfringens* | HPMr vs. Sugar cane | 7 | 6 | 2.334 | 1.587 | 0.156 | 0.393 | Fitted |
| | *Enterococcus* | Feather meal vs. Sugar cane | 8 | 8 | 0.362 | 1.337 | 0.789 | 0.896 | Fitted |
| | *Enterococcus* | Beet pulp vs. Sugar cane | 8 | 8 | 2.695 | 1.337 | 0.054 | 0.283 | Fitted |
| | *Enterococcus* | HPMr vs. Sugar cane | 7 | 8 | 2.142 | 1.384 | 0.133 | 0.393 | Fitted |
| | *Lactobacillus+Ligilactobacillus* | Feather meal vs. Sugar cane | 3 | 3 | 0.066 | 2.972 | 0.983 | 0.983 | Fitted |
| | *Lactobacillus+Ligilactobacillus* | Beet pulp vs. Sugar cane | 6 | 3 | 0.168 | 2.574 | 0.949 | 0.983 | Fitted |
| | *Lactobacillus+Ligilactobacillus* | HPMr vs. Sugar cane | 3 | 3 | 1.333 | 2.972 | 0.663 | 0.854 | Fitted |
| | *Oscillospiraceae* | Feather meal vs. Sugar cane | 8 | 8 | 0.316 | 0.329 | 0.345 | 0.609 | Fitted |
| | *Oscillospiraceae* | Beet pulp vs. Sugar cane | 8 | 8 | -0.483 | 0.329 | 0.154 | 0.393 | Fitted |
| | *Oscillospiraceae* | HPMr vs. Sugar cane | 8 | 8 | -0.315 | 0.329 | 0.347 | 0.609 | Fitted |
| | *Collinsella* | Feather meal vs. Sugar cane | 8 | 8 | -0.014 | 0.281 | 0.961 | 0.983 | Fitted |
| | *Collinsella* | Beet pulp vs. Sugar cane | 8 | 8 | -0.121 | 0.281 | 0.671 | 0.854 | Fitted |
| | *Collinsella* | HPMr vs. Sugar cane | 8 | 8 | -0.211 | 0.281 | 0.460 | 0.659 | Fitted |
| | *Megamonas* | Feather meal vs. Sugar cane | 8 | 8 | -1.859 | 0.808 | 0.029 | 0.203 | Fitted |
| | *Megamonas* | Beet pulp vs. Sugar cane | 8 | 8 | 0.138 | 0.808 | 0.865 | 0.932 | Fitted |
| | *Megamonas* | HPMr vs. Sugar cane | 8 | 8 | -1.550 | 0.808 | 0.065 | 0.305 | Fitted |
| **Canine acute diarrhea** | *Faecalibacterium* | AD vs. Healthy | 1 | 10 | 2.585 | 1.914 | 0.210 | 0.420 | Fitted |
| | *Turicibacter* | AD vs. Healthy | 3 | 8 | 0.700 | 1.473 | 0.646 | 0.981 | Fitted |
| | *Streptococcus* | AD vs. Healthy | 7 | 9 | -0.733 | 2.316 | 0.756 | 0.981 | Fitted |
| | *Enterobacteriaceae* | AD vs. Healthy | 11 | 14 | 4.106 | 1.169 | 0.002 | **0.009** | Fitted |
| | *Blautia* | AD vs. Healthy | 12 | 31 | -0.105 | 0.812 | 0.898 | 0.981 | Fitted |
| | *Fusobacterium* | AD vs. Healthy | 10 | 25 | -0.325 | 1.214 | 0.791 | 0.981 | Fitted |
| | *Peptacetobacter hiranonis* | AD vs. Healthy | 12 | 30 | 2.045 | 0.729 | 0.008 | **0.026** | Fitted |
| | *Bifidobacteriaceae* | AD vs. Healthy | 3 | 6 | -0.067 | 2.777 | 0.981 | 0.981 | Fitted |
| | *Bacteroidales* | AD vs. Healthy | 7 | 31 | -1.587 | 0.837 | 0.066 | 0.165 | Fitted |
| | *Clostridium perfringens* | AD vs. Healthy | 13 | 4 | 6.007 | 1.444 | <0.001 | **0.008** | Fitted |
| **Canine chronic enteropathy subset (41 samples)** | *Faecalibacterium* | CE vs. Healthy | 4 | 11 | 1.179 | 2.077 | 0.581 | 0.774 | Fitted |
| | *Turicibacter* | CE vs. Healthy | 14 | 10 | 0.048 | 1.482 | 0.974 | 0.992 | Fitted |
| | *Streptococcus* | CE vs. Healthy | 24 | 7 | 5.087 | 1.775 | 0.008 | **0.059** | Fitted |
| | *Enterobacteriaceae* | CE vs. Healthy | 23 | 6 | 5.880 | 1.567 | <0.001 | **0.014** | Fitted |
| | *Blautia* | CE vs. Healthy | 19 | 16 | 0.008 | 0.781 | 0.992 | 0.992 | Fitted |
| | *Fusobacterium* | CE vs. Healthy | 17 | 14 | -1.453 | 1.219 | 0.243 | 0.389 | Fitted |
| | *Peptacetobacter hiranonis* | CE vs. Healthy | 11 | 16 | -3.047 | 1.422 | 0.043 | 0.113 | Fitted |
| | *Bifidobacteriaceae* | CE vs. Healthy | 13 | 7 | 4.911 | 1.810 | 0.015 | 0.059 | Fitted |
| | *Bacteroidales* | CE vs. Healthy | 17 | 16 | -1.578 | 1.288 | 0.230 | 0.389 | Fitted |
| | *Clostridium perfringens* | CE vs. Healthy | 21 | 6 | 2.529 | 1.729 | 0.157 | 0.358 | Fitted |

| Cohort | qPCR target | Comparison vs Reference | Comparison group N | Reference group N | B Coefficient | Standard error | P value | BH adjusted P | Model error |
|---|---|---|---|---|---|---|---|---|---|
| | *Enterococcus* | CE vs. Healthy | 16 | 3 | -0.242 | 2.599 | 0.927 | 0.992 | Fitted |
| | *Lactobacillus+Ligilactobacillus* | CE vs. Healthy | 12 | 7 | 5.092 | 1.844 | 0.014 | 0.059 | Fitted |
| | *Oscillospiraceae* | CE vs. Healthy | 21 | 16 | -1.680 | 1.339 | 0.218 | 0.389 | Fitted |
| | *Mediterraneibacter gnavus* | CE vs. Healthy | 22 | 16 | 0.189 | 0.947 | 0.843 | 0.992 | Fitted |
| | *Collinsella* | CE vs. Healthy | 11 | 16 | -2.625 | 1.059 | 0.021 | 0.066 | Fitted |
| | *Megamonas* | CE vs. Healthy | 11 | 16 | -1.842 | 1.694 | 0.288 | 0.418 | Fitted |

**Supplementary Table S6.** Comparisons of microbial composition between dysbiosis index (DI) severity categories and those with a normal DI.

Global and pairwise PERMANOVA ($R^2$ and F) and ANOSIM (R) results are shown below, based on Bray–Curtis distances. P-values were adjusted for multiple comparisons using the Benjamini–Hochberg method. N indicates the number of samples included in each test.

normal: dogs with a normal DI (DI<0) and all 7 bacterial taxa included in the DI calculation fell within their reference intervals.

minor: dogs with a normal DI (DI<0) but one or more of the 7 bacterial taxa included in the DI calculation were not within their reference intervals.

DI 0-2: Dogs with a DI between 0 to 2. DI 2-4: Dogs with a DI between 2 to 4. DI 4-6: Dogs with a DI between 4 to 6.

DI 6-8: Dogs with a DI between 6 to 8. DI 8-10: Dogs with a DI between 8 to 10.

Bray–Curtis distances use terminal SGBs of the MetaPhlAn 4.2.4 very-sensitive-local profile. PERMANOVA models include DNA extraction kit (marginal test of the DI category), and tests use 999 permutations restricted within extraction kit; repeated samples from the same dog are not modeled.

| Cohort | Test | | N | $R^2$ | F | p_value | | |
|---|---|---|---|---|---|---|---|---|
| **Canine chronic enteropathy (193 samples)** | PERMANOVA (global) | | 193 | 0.141 | 5.16 | 0.001 | | |
| | **Test** | **Comparison** | **N** | **$R^2$** | **F** | **p_value** | **p_adjusted** | **Adjust_method** |
| | PERMANOVA (pairwise) | minor vs. normal | 113 | 0.025 | 2.92 | 0.003 | 0.003 | Benjamini–Hochberg |
| | | DI 0-2 vs. normal | 100 | 0.035 | 3.56 | 0.001 | 0.001 | Benjamini–Hochberg |
| | | DI 2-4 vs. normal | 94 | 0.074 | 7.44 | 0.001 | 0.001 | Benjamini–Hochberg |
| | | DI 4-6 vs. normal | 89 | 0.095 | 9.33 | 0.001 | 0.001 | Benjamini–Hochberg |
| | | DI 6-8 vs. normal | 85 | 0.086 | 7.94 | 0.001 | 0.001 | Benjamini–Hochberg |
| | | DI 8-10 vs. normal | 82 | 0.151 | 14.40 | 0.001 | 0.001 | Benjamini–Hochberg |

| Cohort | Test | | N | R | p_value | | |
|---|---|---|---|---|---|---|---|
| **Canine chronic enteropathy (193 samples)** | ANOSIM (global) | | 193 | 0.377 | 0.001 | | |
| | **Test** | **Comparison** | **N** | **R** | **p_value** | **p_adjusted** | **Adjust_method** |
| | ANOSIM (pairwise) | minor vs. normal | 113 | 0.140 | 0.001 | 0.001 | Benjamini–Hochberg |
| | | DI 0-2 vs. normal | 100 | 0.262 | 0.001 | 0.001 | Benjamini–Hochberg |
| | | DI 2-4 vs. normal | 94 | 0.613 | 0.001 | 0.001 | Benjamini–Hochberg |
| | | DI 4-6 vs. normal | 89 | 0.732 | 0.001 | 0.001 | Benjamini–Hochberg |
| | | DI 6-8 vs. normal | 85 | 0.608 | 0.001 | 0.001 | Benjamini–Hochberg |
| | | DI 8-10 vs. normal | 82 | 0.892 | 0.001 | 0.001 | Benjamini–Hochberg |

**Supplementary Table S7.** All samples were categorized by their DI and MGX profiles were summarized at the genus and species levels. MaAsLin 3 was used to test prevalence and abundance associations in samples with an increased DI (DI > 0) compared to samples with a normal DI (DI < 0), with DNA extraction kit as a covariate. Of the 96 genera that passed the minimum abundance (0.1%) and minimum prevalence (10%) filters, 82 (85%) were differentially abundant or prevalent between samples with increased DI and samples with normal DI. Of the 159 species that passed the minimum abundance (0.1%) and minimum prevalence (10%) filters, 136 (86%) were differentially abundant or prevalent between samples with increased DI and samples with normal DI.

| Bacterial genus (dogs with increased DI compared to those with normal DI) | coef | pval_individual | qval_individual | pval_joint | qval_joint | error | model | N | N_not_zero |
|---|---|---|---|---|---|---|---|---|---|
| g__Streptococcus | 5.380 | <0.001 | <0.001 | <0.001 | <0.001 | NA | abundance | 193 | 162 |
| g__Citrobacter | 2.623 | <0.001 | <0.001 | <0.001 | <0.001 | NA | prevalence | 193 | 95 |
| g__GGB3606 | -2.498 | <0.001 | <0.001 | <0.001 | <0.001 | NA | prevalence | 193 | 126 |
| g__Peptacetobacter | -3.976 | <0.001 | <0.001 | <0.001 | <0.001 | NA | abundance | 193 | 163 |
| g__GGB33657 | -2.333 | <0.001 | <0.001 | <0.001 | <0.001 | NA | prevalence | 193 | 131 |
| g__GGB3550 | -2.263 | <0.001 | <0.001 | <0.001 | <0.001 | NA | prevalence | 193 | 124 |
| g__GGB98720 | -2.247 | <0.001 | <0.001 | <0.001 | <0.001 | NA | abundance | 193 | 157 |
| g__GGB41473 | -2.930 | <0.001 | <0.001 | <0.001 | <0.001 | NA | prevalence | 193 | 147 |
| g__Coprobacillaceae_unclassified | -2.874 | <0.001 | <0.001 | <0.001 | <0.001 | NA | prevalence | 193 | 147 |
| g__Bacillota_unclassified | -2.818 | <0.001 | <0.001 | <0.001 | <0.001 | NA | abundance | 193 | 173 |
| g__GGB9739 | -1.919 | <0.001 | <0.001 | <0.001 | <0.001 | NA | prevalence | 193 | 121 |
| g__Collinsella | -2.415 | <0.001 | <0.001 | <0.001 | <0.001 | NA | prevalence | 193 | 148 |
| g__Allobaculum | -1.808 | <0.001 | <0.001 | <0.001 | <0.001 | NA | prevalence | 193 | 94 |
| g__GGB1379 | -1.939 | <0.001 | <0.001 | <0.001 | <0.001 | NA | prevalence | 193 | 81 |
| g__Escherichia | 3.142 | <0.001 | <0.001 | <0.001 | <0.001 | NA | prevalence | 193 | 129 |
| g__Megamonas | -2.142 | <0.001 | <0.001 | <0.001 | <0.001 | NA | prevalence | 193 | 145 |
| g__GGB50754 | -2.533 | <0.001 | <0.001 | <0.001 | <0.001 | NA | abundance | 193 | 166 |
| g__GGB3680 | -1.753 | <0.001 | <0.001 | <0.001 | <0.001 | NA | prevalence | 193 | 116 |
| g__GGB3511 | -1.785 | <0.001 | <0.001 | <0.001 | <0.001 | NA | prevalence | 193 | 88 |
| g__Slackia | -1.726 | <0.001 | <0.001 | <0.001 | <0.001 | NA | prevalence | 193 | 108 |
| g__GGB3364 | -1.911 | <0.001 | <0.001 | <0.001 | <0.001 | NA | prevalence | 193 | 75 |
| g__GGB3441 | -2.180 | <0.001 | <0.001 | <0.001 | <0.001 | NA | prevalence | 193 | 149 |
| g__GGB1354 | -1.987 | <0.001 | <0.001 | <0.001 | <0.001 | NA | prevalence | 193 | 146 |
| g__Dorea | -1.871 | <0.001 | <0.001 | <0.001 | <0.001 | NA | prevalence | 193 | 142 |
| g__GGB98720 | -2.638 | <0.001 | <0.001 | <0.001 | <0.001 | NA | prevalence | 193 | 157 |
| g__GGB3602 | -2.579 | <0.001 | <0.001 | <0.001 | <0.001 | NA | abundance | 193 | 165 |
| g__Bacteroidaceae_unclassified | -1.516 | <0.001 | <0.001 | <0.001 | <0.001 | NA | prevalence | 193 | 103 |
| g__GGB4249 | -1.786 | <0.001 | <0.001 | <0.001 | <0.001 | NA | prevalence | 193 | 67 |
| g__Segatella | -1.582 | <0.001 | <0.001 | <0.001 | <0.001 | NA | prevalence | 193 | 86 |
| g__GGB1350 | -1.525 | <0.001 | <0.001 | <0.001 | <0.001 | NA | prevalence | 193 | 120 |
| g__Peptacetobacter | -3.212 | <0.001 | <0.001 | <0.001 | <0.001 | NA | prevalence | 193 | 163 |
| g__Lachnospiraceae_unclassified | -1.773 | <0.001 | <0.001 | <0.001 | <0.001 | NA | abundance | 193 | 183 |
| g__Escherichia | 3.237 | <0.001 | <0.001 | <0.001 | <0.001 | NA | abundance | 193 | 129 |
| g__Phocaeicola | -2.209 | <0.001 | <0.001 | <0.001 | <0.001 | NA | prevalence | 193 | 159 |
| g__GGB142864 | -1.523 | <0.001 | <0.001 | <0.001 | <0.001 | NA | prevalence | 193 | 127 |
| g__GGB4379 | -1.463 | <0.001 | <0.001 | <0.001 | <0.001 | NA | prevalence | 193 | 117 |
| g__GGB1387 | -1.404 | <0.001 | <0.001 | <0.001 | <0.001 | NA | prevalence | 193 | 113 |
| g__GGB13178 | -1.417 | <0.001 | <0.001 | <0.001 | <0.001 | NA | prevalence | 193 | 123 |
| g__GGB3602 | -2.945 | <0.001 | <0.001 | <0.001 | <0.001 | NA | prevalence | 193 | 165 |
| g__Fusobacteriaceae_unclassified | -2.393 | <0.001 | <0.001 | <0.001 | <0.001 | NA | prevalence | 193 | 165 |

| Bacterial genus (dogs with increased DI compared to those with normal DI) | coef | pval_individual | qval_individual | pval_joint | qval_joint | error | model | N | N_not_zero |
|---|---|---|---|---|---|---|---|---|---|
| g__Catenibacterium | -1.466 | <0.001 | <0.001 | <0.001 | <0.001 | NA | prevalence | 193 | 78 |
| g__GGB3441 | -2.902 | <0.001 | <0.001 | <0.001 | <0.001 | NA | abundance | 193 | 149 |
| g__GGB34476 | -1.596 | <0.001 | <0.001 | <0.001 | <0.001 | NA | prevalence | 193 | 148 |
| g__GGB3743 | -1.422 | <0.001 | <0.001 | <0.001 | <0.001 | NA | prevalence | 193 | 76 |
| g__Holdemanella | -1.342 | <0.001 | <0.001 | <0.001 | <0.001 | NA | prevalence | 193 | 89 |
| g__Thomasclavelia | -1.519 | <0.001 | <0.001 | <0.001 | <0.001 | NA | prevalence | 193 | 145 |
| g__GGB142819 | -1.405 | <0.001 | <0.001 | <0.001 | <0.001 | NA | prevalence | 193 | 76 |
| g__GGB3440 | -1.548 | <0.001 | <0.001 | <0.001 | <0.001 | NA | prevalence | 193 | 149 |
| g__GGB47742 | -1.277 | <0.001 | <0.001 | <0.001 | <0.001 | NA | prevalence | 193 | 109 |
| g__Amedibacillus | -1.306 | <0.001 | <0.001 | <0.001 | <0.001 | NA | prevalence | 193 | 124 |
| g__GGB112856 | -1.443 | <0.001 | <0.001 | <0.001 | <0.001 | NA | prevalence | 193 | 66 |
| g__GGB1153 | -1.267 | <0.001 | <0.001 | <0.001 | <0.001 | NA | prevalence | 193 | 85 |
| g__GGB4593 | -1.583 | <0.001 | <0.001 | <0.001 | <0.001 | NA | prevalence | 193 | 58 |
| g__Fusobacterium | -1.662 | <0.001 | <0.001 | <0.001 | <0.001 | NA | prevalence | 193 | 158 |
| g__Hydrogenoanaerobacterium | -1.262 | <0.001 | <0.001 | <0.001 | <0.001 | NA | prevalence | 193 | 86 |
| g__GGB48567 | -1.360 | <0.001 | <0.001 | <0.001 | <0.001 | NA | prevalence | 193 | 63 |
| g__GGB98721 | -1.514 | <0.001 | <0.001 | <0.001 | <0.001 | NA | prevalence | 193 | 154 |
| g__GGB48326 | -1.752 | <0.001 | <0.001 | <0.001 | <0.001 | NA | prevalence | 193 | 46 |
| g__Butyricicoccus | -1.179 | <0.001 | <0.001 | <0.001 | <0.001 | NA | prevalence | 193 | 116 |
| g__GGB1154 | -1.385 | <0.001 | <0.001 | <0.001 | <0.001 | NA | prevalence | 193 | 61 |
| g__GGB31927 | -1.210 | <0.001 | <0.001 | <0.001 | <0.001 | NA | prevalence | 193 | 123 |
| g__GGB3051 | -1.552 | <0.001 | <0.001 | <0.001 | <0.001 | NA | prevalence | 193 | 48 |
| g__GGB6572 | -1.143 | <0.001 | <0.001 | <0.001 | <0.001 | NA | prevalence | 193 | 97 |
| g__Bacillota_unclassified | -2.501 | <0.001 | <0.001 | <0.001 | <0.001 | NA | prevalence | 193 | 173 |
| g__GGB48468 | -1.759 | <0.001 | 0.001 | <0.001 | 0.001 | NA | prevalence | 193 | 37 |
| g__GGB48667 | -1.559 | <0.001 | 0.001 | <0.001 | 0.001 | NA | prevalence | 193 | 43 |
| g__Collinsella | -1.403 | <0.001 | 0.001 | <0.001 | <0.001 | NA | abundance | 193 | 148 |
| g__GGB34476 | -2.256 | <0.001 | 0.001 | <0.001 | <0.001 | NA | abundance | 193 | 148 |
| g__GGB9512 | -1.721 | <0.001 | 0.001 | 0.001 | 0.002 | NA | prevalence | 193 | 39 |
| g__Sutterella | -1.143 | <0.001 | 0.001 | 0.001 | 0.002 | NA | prevalence | 193 | 133 |
| g__GGB50754 | -4.637 | <0.001 | 0.001 | <0.001 | <0.001 | NA | prevalence | 193 | 166 |
| g__GGB143476 | -1.084 | <0.001 | 0.002 | 0.002 | 0.002 | NA | prevalence | 193 | 122 |
| g__Allobaculum | -1.637 | <0.001 | 0.002 | <0.001 | <0.001 | NA | abundance | 193 | 94 |
| g__GGB74511 | -1.274 | <0.001 | 0.002 | 0.002 | 0.002 | NA | prevalence | 193 | 57 |
| g__GGB41473 | -1.352 | 0.001 | 0.004 | <0.001 | <0.001 | NA | abundance | 193 | 147 |
| g__GGB78691 | -1.106 | 0.001 | 0.004 | 0.003 | 0.004 | NA | prevalence | 193 | 64 |
| g__Anaerobiospirillum | -1.305 | 0.002 | 0.004 | 0.003 | 0.004 | NA | prevalence | 193 | 43 |
| g__GGB81431 | -0.969 | 0.002 | 0.005 | 0.004 | 0.006 | NA | prevalence | 193 | 95 |
| g__GGB1492 | -2.160 | 0.002 | 0.005 | 0.004 | 0.006 | NA | prevalence | 193 | 26 |
| g__Dorea | -2.062 | 0.002 | 0.006 | <0.001 | <0.001 | NA | abundance | 193 | 142 |
| g__GGB102621 | 3.144 | 0.003 | 0.006 | 0.005 | 0.008 | NA | abundance | 193 | 79 |
| g__Amedibacterium | 1.828 | 0.003 | 0.006 | 0.006 | 0.008 | NA | abundance | 193 | 113 |
| g__Bacteroides | -1.083 | 0.003 | 0.007 | 0.006 | 0.008 | NA | prevalence | 193 | 150 |
| g__GGB3606 | -1.282 | 0.003 | 0.007 | <0.001 | <0.001 | NA | abundance | 193 | 126 |
| g__Faecalibacillus | -1.219 | 0.004 | 0.009 | 0.008 | 0.011 | NA | prevalence | 193 | 42 |
| g__Streptococcus | 1.727 | 0.005 | 0.010 | <0.001 | <0.001 | NA | prevalence | 193 | 162 |

| Bacterial genus (dogs with increased DI compared to those with normal DI) | coef | pval_individual | qval_individual | pval_joint | qval_joint | error | model | N | N_not_zero |
|---|---|---|---|---|---|---|---|---|---|
| g__Bifidobacterium | 0.832 | 0.007 | 0.015 | 0.014 | 0.018 | NA | prevalence | 193 | 99 |
| g__Hydrogenoanaerobacterium | -1.502 | 0.008 | 0.018 | <0.001 | <0.001 | NA | abundance | 193 | 86 |
| g__GGB4250 | -1.228 | 0.010 | 0.021 | 0.019 | 0.025 | NA | prevalence | 193 | 35 |
| g__Coprobacillaceae_unclassified | -1.029 | 0.011 | 0.023 | <0.001 | <0.001 | NA | abundance | 193 | 147 |
| g__Fusobacteriaceae_unclassified | -1.257 | 0.011 | 0.024 | <0.001 | <0.001 | NA | abundance | 193 | 165 |
| g__Terrisporobacter | 1.802 | 0.012 | 0.026 | 0.025 | 0.031 | NA | abundance | 193 | 97 |
| g__Sarcina | 0.777 | 0.013 | 0.027 | 0.026 | 0.033 | NA | prevalence | 193 | 70 |
| g__Allofournierella | -0.751 | 0.014 | 0.029 | 0.028 | 0.035 | NA | prevalence | 193 | 93 |
| g__Anaerobiospirillum | -2.640 | 0.015 | 0.030 | 0.003 | 0.004 | NA | abundance | 193 | 43 |
| g__Enterococcus | 0.745 | 0.016 | 0.031 | 0.031 | 0.038 | NA | prevalence | 193 | 98 |
| g__GGB102621 | -0.739 | 0.018 | 0.036 | 0.005 | 0.008 | NA | prevalence | 193 | 79 |
| g__Coprococcus | -1.329 | 0.019 | 0.038 | 0.038 | 0.047 | NA | prevalence | 193 | 176 |
| g__Candidatus_Arthromitus | 2.783 | 0.021 | 0.041 | 0.042 | 0.050 | NA | abundance | 193 | 47 |
| g__Phocaeicola | -1.430 | 0.023 | 0.044 | <0.001 | <0.001 | NA | abundance | 193 | 159 |
| g__Lactiplantibacillus | 2.254 | 0.023 | 0.044 | 0.046 | 0.054 | NA | abundance | 193 | 38 |
| g__Blautia | -1.662 | 0.024 | 0.044 | 0.046 | 0.054 | NA | prevalence | 193 | 182 |
| g__Bacteroidaceae_unclassified | -1.482 | 0.028 | 0.052 | <0.001 | <0.001 | NA | abundance | 193 | 103 |
| g__GGB1154 | -3.166 | 0.038 | 0.068 | <0.001 | <0.001 | NA | abundance | 193 | 61 |
| g__Lachnospiraceae_unclassified | -1.547 | 0.038 | 0.068 | <0.001 | <0.001 | NA | prevalence | 193 | 183 |
| g__Bacteroides | -1.279 | 0.039 | 0.070 | 0.006 | 0.008 | NA | abundance | 193 | 150 |
| g__GGB9739 | -1.431 | 0.040 | 0.070 | <0.001 | <0.001 | NA | abundance | 193 | 121 |
| g__Bifidobacterium | 1.540 | 0.044 | 0.077 | 0.014 | 0.018 | NA | abundance | 193 | 99 |
| g__GGB1387 | -1.239 | 0.050 | 0.084 | <0.001 | <0.001 | NA | abundance | 193 | 113 |
| g__Terrisporobacter | 0.600 | 0.050 | 0.084 | 0.025 | 0.031 | NA | prevalence | 193 | 97 |
| g__Amedibacillus | 0.957 | 0.062 | 0.104 | <0.001 | <0.001 | NA | abundance | 193 | 124 |
| g__GGB4250 | -2.769 | 0.101 | 0.163 | 0.019 | 0.025 | NA | abundance | 193 | 35 |
| g__Citrobacter | 1.048 | 0.116 | 0.186 | <0.001 | <0.001 | NA | abundance | 193 | 95 |
| g__GGB3051 | -1.559 | 0.125 | 0.198 | <0.001 | <0.001 | NA | abundance | 193 | 48 |
| g__GGB4593 | -1.324 | 0.143 | 0.224 | <0.001 | <0.001 | NA | abundance | 193 | 58 |
| g__Holdemanella | -1.103 | 0.152 | 0.235 | <0.001 | <0.001 | NA | abundance | 193 | 89 |
| g__GGB33657 | -1.270 | 0.159 | 0.244 | <0.001 | <0.001 | NA | abundance | 193 | 131 |
| g__Coprococcus | -0.734 | 0.165 | 0.250 | 0.038 | 0.047 | NA | abundance | 193 | 176 |
| g__GGB1350 | -1.008 | 0.179 | 0.269 | <0.001 | <0.001 | NA | abundance | 193 | 120 |
| g__GGB1379 | -1.527 | 0.189 | 0.280 | <0.001 | <0.001 | NA | abundance | 193 | 81 |
| g__GGB3364 | -1.150 | 0.193 | 0.281 | <0.001 | <0.001 | NA | abundance | 193 | 75 |
| g__GGB6572 | -0.863 | 0.199 | 0.287 | <0.001 | <0.001 | NA | abundance | 193 | 97 |
| g__GGB48468 | -1.913 | 0.205 | 0.294 | <0.001 | 0.001 | NA | abundance | 193 | 37 |
| g__GGB31927 | -0.668 | 0.227 | 0.320 | <0.001 | <0.001 | NA | abundance | 193 | 123 |
| g__GGB48667 | -1.292 | 0.232 | 0.325 | <0.001 | 0.001 | NA | abundance | 193 | 43 |
| g__GGB3440 | 0.672 | 0.263 | 0.364 | <0.001 | <0.001 | NA | abundance | 193 | 149 |
| g__GGB142864 | 0.593 | 0.293 | 0.395 | <0.001 | <0.001 | NA | abundance | 193 | 127 |
| g__GGB1354 | -0.887 | 0.294 | 0.395 | <0.001 | <0.001 | NA | abundance | 193 | 146 |
| g__GGB48567 | 0.931 | 0.301 | 0.401 | <0.001 | <0.001 | NA | abundance | 193 | 63 |
| g__Sarcina | 1.395 | 0.307 | 0.404 | 0.026 | 0.033 | NA | abundance | 193 | 70 |
| g__GGB112856 | -0.676 | 0.337 | 0.440 | <0.001 | <0.001 | NA | abundance | 193 | 66 |
| g__GGB13178 | 0.473 | 0.368 | 0.478 | <0.001 | <0.001 | NA | abundance | 193 | 123 |

| Bacterial genus (dogs with increased DI compared to those with normal DI) | coef | pval_individual | qval_individual | pval_joint | qval_joint | error | model | N | N_not_zero |
|---|---|---|---|---|---|---|---|---|---|
| g__GGB3680 | -0.496 | 0.390 | 0.499 | <0.001 | <0.001 | NA | abundance | 193 | 116 |
| g__Candidatus_Arthromitus | 0.294 | 0.395 | 0.502 | 0.042 | 0.050 | NA | prevalence | 193 | 47 |
| g__GGB1153 | -0.807 | 0.399 | 0.504 | <0.001 | <0.001 | NA | abundance | 193 | 85 |
| g__GGB98721 | 0.436 | 0.427 | 0.536 | <0.001 | <0.001 | NA | abundance | 193 | 154 |
| g__GGB9512 | -0.986 | 0.479 | 0.597 | 0.001 | 0.002 | NA | abundance | 193 | 39 |
| g__Allofournierella | -0.434 | 0.502 | 0.618 | 0.028 | 0.035 | NA | abundance | 193 | 93 |
| g__Amedibacterium | 0.198 | 0.516 | 0.627 | 0.006 | 0.008 | NA | prevalence | 193 | 113 |
| g__GGB3511 | -0.454 | 0.523 | 0.629 | <0.001 | <0.001 | NA | abundance | 193 | 88 |
| g__GGB47742 | -0.558 | 0.527 | 0.629 | <0.001 | <0.001 | NA | abundance | 193 | 109 |
| g__Segatella | -0.597 | 0.527 | 0.629 | <0.001 | <0.001 | NA | abundance | 193 | 86 |
| g__Faecalibacillus | -0.720 | 0.531 | 0.629 | 0.008 | 0.011 | NA | abundance | 193 | 42 |
| g__GGB1492 | -1.106 | 0.536 | 0.631 | 0.004 | 0.006 | NA | abundance | 193 | 26 |
| g__GGB3550 | -0.274 | 0.551 | 0.645 | <0.001 | <0.001 | NA | abundance | 193 | 124 |
| g__GGB4379 | 0.411 | 0.557 | 0.649 | <0.001 | <0.001 | NA | abundance | 193 | 117 |
| g__GGB78691 | 0.464 | 0.571 | 0.660 | 0.003 | 0.004 | NA | abundance | 193 | 64 |
| g__Slackia | -0.236 | 0.654 | 0.743 | <0.001 | <0.001 | NA | abundance | 193 | 108 |
| g__Enterococcus | 0.392 | 0.661 | 0.747 | 0.031 | 0.038 | NA | abundance | 193 | 98 |
| g__Fusobacterium | -0.238 | 0.680 | 0.761 | <0.001 | <0.001 | NA | abundance | 193 | 158 |
| g__Megamonas | 0.272 | 0.705 | 0.782 | <0.001 | <0.001 | NA | abundance | 193 | 145 |
| g__GGB4249 | -0.426 | 0.732 | 0.807 | <0.001 | <0.001 | NA | abundance | 193 | 67 |
| g__GGB143476 | -0.174 | 0.761 | 0.831 | 0.002 | 0.002 | NA | abundance | 193 | 122 |
| g__GGB142819 | -0.121 | 0.844 | 0.905 | <0.001 | <0.001 | NA | abundance | 193 | 76 |
| g__GGB74511 | 0.117 | 0.894 | 0.942 | 0.002 | 0.002 | NA | abundance | 193 | 57 |
| g__Butyricicoccus | -0.045 | 0.919 | 0.946 | <0.001 | <0.001 | NA | abundance | 193 | 116 |
| g__Catenibacterium | 0.089 | 0.921 | 0.946 | <0.001 | <0.001 | NA | abundance | 193 | 78 |
| g__GGB3743 | -0.090 | 0.922 | 0.946 | <0.001 | <0.001 | NA | abundance | 193 | 76 |
| g__GGB81431 | -0.018 | 0.977 | 0.992 | 0.004 | 0.006 | NA | abundance | 193 | 95 |
| g__Sutterella | 0.011 | 0.985 | 0.995 | 0.001 | 0.002 | NA | abundance | 193 | 133 |
| g__GGB48326 | 0.009 | 0.995 | 0.997 | <0.001 | <0.001 | NA | abundance | 193 | 46 |
| g__Thomasclavelia | -0.002 | 0.997 | 0.997 | <0.001 | <0.001 | NA | abundance | 193 | 145 |

| Bacterial species (dogs with increased DI compared to those with normal DI) | coef | pval_individual | qval_individual | pval_joint | qval_joint | error | model | N | N_not_zero |
|---|---|---|---|---|---|---|---|---|---|
| s__Streptococcus_lutetiensis | 5.511 | <0.001 | <0.001 | <0.001 | <0.001 | NA | abundance | 193 | 105 |
| s__GGB3441_SGB4591 | -2.500 | <0.001 | <0.001 | <0.001 | <0.001 | NA | prevalence | 193 | 111 |
| s__GGB3606_SGB4870 | -2.498 | <0.001 | <0.001 | <0.001 | <0.001 | NA | prevalence | 193 | 126 |
| s__Lachnospiraceae_unclassified_SGB4861 | -3.245 | <0.001 | <0.001 | <0.001 | <0.001 | NA | prevalence | 193 | 140 |
| s__Lachnospiraceae_unclassified_SGB47662 | -3.193 | <0.001 | <0.001 | <0.001 | <0.001 | NA | prevalence | 193 | 141 |
| s__Streptococcus_vicugnae | 4.858 | <0.001 | <0.001 | <0.001 | <0.001 | NA | abundance | 193 | 109 |
| s__Escherichia_marmotae | 2.661 | <0.001 | <0.001 | <0.001 | <0.001 | NA | prevalence | 193 | 111 |
| s__Streptococcus_alactolyticus | 2.233 | <0.001 | <0.001 | <0.001 | <0.001 | NA | prevalence | 193 | 94 |
| s__Streptococcus_infantarius | 2.278 | <0.001 | <0.001 | <0.001 | <0.001 | NA | prevalence | 193 | 97 |
| s__Collinsella_sp_AF08_23 | -2.526 | <0.001 | <0.001 | <0.001 | <0.001 | NA | prevalence | 193 | 136 |
| s__Escherichia_fergusonii | 2.658 | <0.001 | <0.001 | <0.001 | <0.001 | NA | prevalence | 193 | 111 |
| s__GGB33657_SGB71782 | -2.300 | <0.001 | <0.001 | <0.001 | <0.001 | NA | prevalence | 193 | 129 |

| Bacterial species (dogs with increased DI compared to those with normal DI) | coef | pval_individual | qval_individual | pval_joint | qval_joint | error | model | N | N_not_zero |
|---|---|---|---|---|---|---|---|---|---|
| s__GGB3550_SGB4746 | -2.263 | <0.001 | <0.001 | <0.001 | <0.001 | NA | prevalence | 193 | 124 |
| s__Collinsella_stercoris | -2.544 | <0.001 | <0.001 | <0.001 | <0.001 | NA | prevalence | 193 | 139 |
| s__Blautia_caecimuris | -2.836 | <0.001 | <0.001 | <0.001 | <0.001 | NA | prevalence | 193 | 145 |
| s__Blautia_sp_XA_2221 | -2.577 | <0.001 | <0.001 | <0.001 | <0.001 | NA | prevalence | 193 | 142 |
| s__Collinsella_SGB62963 | -2.404 | <0.001 | <0.001 | <0.001 | <0.001 | NA | prevalence | 193 | 138 |
| s__Coriobacteriaceae_bacterium_AF49_36 | -2.404 | <0.001 | <0.001 | <0.001 | <0.001 | NA | prevalence | 193 | 138 |
| s__Escherichia_albertii | 2.538 | <0.001 | <0.001 | <0.001 | <0.001 | NA | prevalence | 193 | 114 |
| s__Collinsella_SGB137805 | -2.468 | <0.001 | <0.001 | <0.001 | <0.001 | NA | prevalence | 193 | 140 |
| s__GGB98720_SGB139697 | -2.247 | <0.001 | <0.001 | <0.001 | <0.001 | NA | abundance | 193 | 157 |
| s__GGB41473_SGB58537 | -2.930 | <0.001 | <0.001 | <0.001 | <0.001 | NA | prevalence | 193 | 147 |
| s__Collinsella_SGB14744 | -2.355 | <0.001 | <0.001 | <0.001 | <0.001 | NA | prevalence | 193 | 139 |
| s__Streptococcus_gallolyticus | 2.033 | <0.001 | <0.001 | <0.001 | <0.001 | NA | prevalence | 193 | 100 |
| s__Collinsella_intestinalis | -2.306 | <0.001 | <0.001 | <0.001 | <0.001 | NA | prevalence | 193 | 140 |
| s__Clostridiaceae_bacterium_Marseille_Q3526 | -1.953 | <0.001 | <0.001 | <0.001 | <0.001 | NA | prevalence | 193 | 119 |
| s__Lachnospiraceae_unclassified_SGB4859 | -3.060 | <0.001 | <0.001 | <0.001 | <0.001 | NA | prevalence | 193 | 149 |
| s__Phocaeicola_plebeius | -1.904 | <0.001 | <0.001 | <0.001 | <0.001 | NA | prevalence | 193 | 107 |
| s__Bacillota_unclassified_SGB47660 | -3.057 | <0.001 | <0.001 | <0.001 | <0.001 | NA | abundance | 193 | 169 |
| s__Peptacetobacter_hiranonis | -3.324 | <0.001 | <0.001 | <0.001 | <0.001 | NA | prevalence | 193 | 151 |
| s__GGB9739_SGB15313 | -1.919 | <0.001 | <0.001 | <0.001 | <0.001 | NA | prevalence | 193 | 121 |
| s__Peptacetobacter_SGB6132 | -3.237 | <0.001 | <0.001 | <0.001 | <0.001 | NA | prevalence | 193 | 153 |
| s__Phocaeicola_coprocola | -1.971 | <0.001 | <0.001 | <0.001 | <0.001 | NA | prevalence | 193 | 134 |
| s__Megamonas_funiformis | -2.174 | <0.001 | <0.001 | <0.001 | <0.001 | NA | prevalence | 193 | 143 |
| s__Escherichia_coli | 3.181 | <0.001 | <0.001 | <0.001 | <0.001 | NA | prevalence | 193 | 128 |
| s__Allobaculum_stercoricanis | -1.808 | <0.001 | <0.001 | <0.001 | <0.001 | NA | prevalence | 193 | 94 |
| s__Streptococcus_vicugnae | 1.900 | <0.001 | <0.001 | <0.001 | <0.001 | NA | prevalence | 193 | 109 |
| s__Bacillota_unclassified_SGB47659 | -2.395 | <0.001 | <0.001 | <0.001 | <0.001 | NA | abundance | 193 | 170 |
| s__Peptacetobacter_hominis | -2.384 | <0.001 | <0.001 | <0.001 | <0.001 | NA | abundance | 193 | 158 |
| s__Thomasclavelia_SGB66626 | -1.762 | <0.001 | <0.001 | <0.001 | <0.001 | NA | prevalence | 193 | 101 |
| s__GGB50754_SGB70914 | -2.533 | <0.001 | <0.001 | <0.001 | <0.001 | NA | abundance | 193 | 166 |
| s__GGB3680_SGB4994 | -1.753 | <0.001 | <0.001 | <0.001 | <0.001 | NA | prevalence | 193 | 116 |
| s__GGB1379_SGB48439 | -1.900 | <0.001 | <0.001 | <0.001 | <0.001 | NA | prevalence | 193 | 79 |
| s__GGB3511_SGB4688 | -1.785 | <0.001 | <0.001 | <0.001 | <0.001 | NA | prevalence | 193 | 88 |
| s__GGB3364_SGB4450 | -1.911 | <0.001 | <0.001 | <0.001 | <0.001 | NA | prevalence | 193 | 75 |
| s__Blautia_argi | -1.786 | <0.001 | <0.001 | <0.001 | <0.001 | NA | abundance | 193 | 176 |
| s__Collinsella_phocaeensis | -1.816 | <0.001 | <0.001 | <0.001 | <0.001 | NA | prevalence | 193 | 80 |
| s__Streptococcus_lutetiensis | 1.735 | <0.001 | <0.001 | <0.001 | <0.001 | NA | prevalence | 193 | 105 |
| s__Peptacetobacter_hominis | -3.019 | <0.001 | <0.001 | <0.001 | <0.001 | NA | prevalence | 193 | 158 |
| s__Fusobacteriaceae_bacterium_OF49_07CM05A | -1.825 | <0.001 | <0.001 | <0.001 | <0.001 | NA | prevalence | 193 | 137 |
| s__Megamonas_SGB65924 | -1.785 | <0.001 | <0.001 | <0.001 | <0.001 | NA | prevalence | 193 | 138 |
| s__GGB98720_SGB139697 | -2.638 | <0.001 | <0.001 | <0.001 | <0.001 | NA | prevalence | 193 | 157 |
| s__Bacillota_unclassified_SGB161539 | -2.900 | <0.001 | <0.001 | <0.001 | <0.001 | NA | prevalence | 193 | 158 |
| s__Clostridium_perfringens | 1.690 | <0.001 | <0.001 | <0.001 | <0.001 | NA | prevalence | 193 | 112 |
| s__Lachnospiraceae_unclassified_SGB4859 | -2.361 | <0.001 | <0.001 | <0.001 | <0.001 | NA | abundance | 193 | 149 |
| s__Dorea_phocaeensis | -1.779 | <0.001 | <0.001 | <0.001 | <0.001 | NA | prevalence | 193 | 141 |
| s__Phocaeicola_coprophilus | -1.598 | <0.001 | <0.001 | <0.001 | <0.001 | NA | prevalence | 193 | 123 |
| s__GGB1354_SGB1818 | -1.588 | <0.001 | <0.001 | <0.001 | <0.001 | NA | prevalence | 193 | 124 |

| Bacterial species (dogs with increased DI compared to those with normal DI) | coef | pval_individual | qval_individual | pval_joint | qval_joint | error | model | N | N_not_zero |
|---|---|---|---|---|---|---|---|---|---|
| s__Segatella_copri | -1.582 | <0.001 | <0.001 | <0.001 | <0.001 | NA | prevalence | 193 | 86 |
| s__GGB3602_SGB66069 | -2.584 | <0.001 | <0.001 | <0.001 | <0.001 | NA | abundance | 193 | 165 |
| s__Bacteroidaceae_bacterium | -1.516 | <0.001 | <0.001 | <0.001 | <0.001 | NA | prevalence | 193 | 103 |
| s__GGB4249_SGB5749 | -1.786 | <0.001 | <0.001 | <0.001 | <0.001 | NA | prevalence | 193 | 67 |
| s__Peptacetobacter_SGB6132 | -2.723 | <0.001 | <0.001 | <0.001 | <0.001 | NA | abundance | 193 | 153 |
| s__GGB1350_SGB1808 | -1.525 | <0.001 | <0.001 | <0.001 | <0.001 | NA | prevalence | 193 | 120 |
| s__Fusobacterium_perfoetens | -1.648 | <0.001 | <0.001 | <0.001 | <0.001 | NA | prevalence | 193 | 139 |
| s__Bacillota_unclassified_SGB161539 | -2.083 | <0.001 | <0.001 | <0.001 | <0.001 | NA | abundance | 193 | 158 |
| s__Escherichia_albertii | 2.709 | <0.001 | <0.001 | <0.001 | <0.001 | NA | abundance | 193 | 114 |
| s__Megamonas_hypermegale | -1.559 | <0.001 | <0.001 | <0.001 | <0.001 | NA | prevalence | 193 | 132 |
| s__GGB142864_SGB209638 | -1.523 | <0.001 | <0.001 | <0.001 | <0.001 | NA | prevalence | 193 | 127 |
| s__GGB1387_SGB1895 | -1.455 | <0.001 | <0.001 | <0.001 | <0.001 | NA | prevalence | 193 | 112 |
| s__Bacteroides_mediterraneensis | -1.455 | <0.001 | <0.001 | <0.001 | <0.001 | NA | prevalence | 193 | 99 |
| s__GGB1387_SGB1894 | -1.449 | <0.001 | <0.001 | <0.001 | <0.001 | NA | prevalence | 193 | 103 |
| s__GGB4379_SGB6025 | -1.481 | <0.001 | <0.001 | <0.001 | <0.001 | NA | prevalence | 193 | 113 |
| s__Bacillota_bacterium | -2.284 | <0.001 | <0.001 | <0.001 | <0.001 | NA | abundance | 193 | 170 |
| s__GGB1354_SGB104904 | -1.602 | <0.001 | <0.001 | <0.001 | <0.001 | NA | prevalence | 193 | 140 |
| s__Peptacetobacter_hiranonis | -2.144 | <0.001 | <0.001 | <0.001 | <0.001 | NA | abundance | 193 | 151 |
| s__Clostridium_SGB139686 | 1.457 | <0.001 | <0.001 | <0.001 | <0.001 | NA | prevalence | 193 | 102 |
| s__Fusobacteriaceae_unclassified_SGB115923 | -1.477 | <0.001 | <0.001 | <0.001 | <0.001 | NA | prevalence | 193 | 128 |
| s__Candidatus_Segatella_intestinihominis | -1.590 | <0.001 | <0.001 | <0.001 | <0.001 | NA | prevalence | 193 | 70 |
| s__Slackia_piriformis | -1.481 | <0.001 | <0.001 | <0.001 | <0.001 | NA | prevalence | 193 | 78 |
| s__Coprococcus_sp_AF21_14LB | -2.039 | <0.001 | <0.001 | <0.001 | <0.001 | NA | prevalence | 193 | 159 |
| s__GGB13178_SGB20394 | -1.417 | <0.001 | <0.001 | <0.001 | <0.001 | NA | prevalence | 193 | 123 |
| s__GGB3602_SGB66069 | -2.945 | <0.001 | <0.001 | <0.001 | <0.001 | NA | prevalence | 193 | 165 |
| s__Catenibacterium_tridentinum | -1.466 | <0.001 | <0.001 | <0.001 | <0.001 | NA | prevalence | 193 | 78 |
| s__Escherichia_marmotae | 2.741 | <0.001 | <0.001 | <0.001 | <0.001 | NA | abundance | 193 | 111 |
| s__Escherichia_coli | 2.947 | <0.001 | <0.001 | <0.001 | <0.001 | NA | abundance | 193 | 128 |
| s__Clostridium_SGB47280 | 3.255 | <0.001 | <0.001 | <0.001 | <0.001 | NA | abundance | 193 | 86 |
| s__Mediterraneibacter_glycyrrhizinilyticus | -2.367 | <0.001 | <0.001 | <0.001 | <0.001 | NA | abundance | 193 | 170 |
| s__Clostridium_SGB65123 | 3.017 | <0.001 | <0.001 | <0.001 | <0.001 | NA | abundance | 193 | 73 |
| s__Coprococcus_sp_AF21_14LB | -2.318 | <0.001 | <0.001 | <0.001 | <0.001 | NA | abundance | 193 | 159 |
| s__GGB34476_SGB65958 | -1.596 | <0.001 | <0.001 | <0.001 | <0.001 | NA | prevalence | 193 | 148 |
| s__GGB3743_SGB5086 | -1.422 | <0.001 | <0.001 | <0.001 | <0.001 | NA | prevalence | 193 | 76 |
| s__Fusobacteriaceae_bacterium_AM62_5ACA | -2.022 | <0.001 | <0.001 | <0.001 | <0.001 | NA | prevalence | 193 | 161 |
| s__Holdemanella_porci | -1.342 | <0.001 | <0.001 | <0.001 | <0.001 | NA | prevalence | 193 | 89 |
| s__Slackia_SGB14781 | -1.422 | <0.001 | <0.001 | <0.001 | <0.001 | NA | prevalence | 193 | 72 |
| s__GGB142819_SGB211910 | -1.405 | <0.001 | <0.001 | <0.001 | <0.001 | NA | prevalence | 193 | 76 |
| s__GGB6572_SGB9284 | -1.305 | <0.001 | <0.001 | <0.001 | <0.001 | NA | prevalence | 193 | 94 |
| s__GGB3440_SGB4589 | -1.548 | <0.001 | <0.001 | <0.001 | <0.001 | NA | prevalence | 193 | 149 |
| s__Holdemanella_biformis | -1.386 | <0.001 | <0.001 | <0.001 | <0.001 | NA | prevalence | 193 | 75 |
| s__Amedibacillus_dolichus | -1.306 | <0.001 | <0.001 | <0.001 | <0.001 | NA | prevalence | 193 | 124 |
| s__GGB4379_SGB70926 | -1.282 | <0.001 | <0.001 | <0.001 | <0.001 | NA | prevalence | 193 | 112 |
| s__Bacillota_unclassified_SGB47660 | -2.733 | <0.001 | <0.001 | <0.001 | <0.001 | NA | prevalence | 193 | 169 |
| s__Slackia_faecicanis | -1.373 | <0.001 | <0.001 | <0.001 | <0.001 | NA | prevalence | 193 | 68 |
| s__GGB4593_SGB6353 | -1.583 | <0.001 | <0.001 | <0.001 | <0.001 | NA | prevalence | 193 | 58 |

| Bacterial species (dogs with increased DI compared to those with normal DI) | coef | pval_individual | qval_individual | pval_joint | qval_joint | error | model | N | N_not_zero |
|---|---|---|---|---|---|---|---|---|---|
| s__GGB1153_SGB1481 | -1.267 | <0.001 | <0.001 | <0.001 | <0.001 | NA | prevalence | 193 | 85 |
| s__Bacillota_bacterium | -2.677 | <0.001 | <0.001 | <0.001 | <0.001 | NA | prevalence | 193 | 170 |
| s__Bacillota_unclassified_SGB47659 | -2.677 | <0.001 | <0.001 | <0.001 | <0.001 | NA | prevalence | 193 | 170 |
| s__Mediterraneibacter_glycyrrhizinilyticus | -2.677 | <0.001 | <0.001 | <0.001 | <0.001 | NA | prevalence | 193 | 170 |
| s__Clostridium_SGB65129 | 1.237 | <0.001 | <0.001 | <0.001 | <0.001 | NA | prevalence | 193 | 73 |
| s__Escherichia_fergusonii | 2.324 | <0.001 | <0.001 | <0.001 | <0.001 | NA | abundance | 193 | 111 |
| s__Hydrogenoanaerobacterium_SGB53821 | -1.262 | <0.001 | <0.001 | <0.001 | <0.001 | NA | prevalence | 193 | 86 |
| s__Clostridium_hominis | 3.010 | <0.001 | <0.001 | <0.001 | <0.001 | NA | abundance | 193 | 61 |
| s__GGB48567_SGB66627 | -1.360 | <0.001 | <0.001 | <0.001 | <0.001 | NA | prevalence | 193 | 63 |
| s__GGB98721_SGB139699 | -1.514 | <0.001 | <0.001 | <0.001 | <0.001 | NA | prevalence | 193 | 154 |
| s__GGB48326_SGB66357 | -1.752 | <0.001 | <0.001 | <0.001 | <0.001 | NA | prevalence | 193 | 46 |
| s__GGB1154_SGB1482 | -1.385 | <0.001 | <0.001 | <0.001 | <0.001 | NA | prevalence | 193 | 61 |
| s__Butyricicoccus_pullicaecorum | -1.179 | <0.001 | <0.001 | <0.001 | <0.001 | NA | prevalence | 193 | 116 |
| s__GGB31927_SGB6026 | -1.210 | <0.001 | <0.001 | <0.001 | <0.001 | NA | prevalence | 193 | 123 |
| s__GGB3051_SGB4052 | -1.552 | <0.001 | <0.001 | <0.001 | <0.001 | NA | prevalence | 193 | 48 |
| s__Dorea_phocaeensis | -2.493 | <0.001 | <0.001 | <0.001 | <0.001 | NA | abundance | 193 | 141 |
| s__Catenibacterium_mitsuokai | -1.267 | <0.001 | <0.001 | <0.001 | 0.001 | NA | prevalence | 193 | 66 |
| s__Clostridium_SGB6179 | 2.621 | <0.001 | <0.001 | <0.001 | 0.001 | NA | abundance | 193 | 86 |
| s__GGB48468_SGB66515 | -1.759 | <0.001 | 0.001 | <0.001 | 0.001 | NA | prevalence | 193 | 37 |
| s__GGB48667_SGB72905 | -1.559 | <0.001 | 0.001 | <0.001 | 0.001 | NA | prevalence | 193 | 43 |
| s__GGB34476_SGB65958 | -2.256 | <0.001 | 0.001 | <0.001 | <0.001 | NA | abundance | 193 | 148 |
| s__Catenibacterium_SGB209272 | -1.207 | <0.001 | 0.001 | 0.001 | 0.002 | NA | prevalence | 193 | 68 |
| s__GGB9512_SGB14909 | -1.721 | <0.001 | 0.001 | 0.001 | 0.002 | NA | prevalence | 193 | 39 |
| s__GGB50754_SGB70914 | -4.637 | <0.001 | 0.001 | <0.001 | <0.001 | NA | prevalence | 193 | 166 |
| s__GGB47742_SGB65713 | -1.077 | <0.001 | 0.001 | 0.001 | 0.002 | NA | prevalence | 193 | 95 |
| s__GGB33657_SGB66068 | -1.270 | <0.001 | 0.001 | 0.001 | 0.002 | NA | prevalence | 193 | 59 |
| s__GGB1354_SGB63890 | -1.053 | <0.001 | 0.002 | 0.001 | 0.002 | NA | prevalence | 193 | 102 |
| s__GGB143476_SGB6032 | -1.084 | <0.001 | 0.002 | 0.002 | 0.002 | NA | prevalence | 193 | 122 |
| s__Allobaculum_stercoricanis | -1.637 | <0.001 | 0.002 | <0.001 | <0.001 | NA | abundance | 193 | 94 |
| s__Clostridium_thermobutyricum | 1.101 | <0.001 | 0.002 | 0.002 | 0.002 | NA | prevalence | 193 | 118 |
| s__Lachnospiraceae_bacterium_2_1_46FAA | -1.094 | <0.001 | 0.002 | 0.002 | 0.002 | NA | prevalence | 193 | 130 |
| s__Collinsella_SGB14744 | -1.680 | <0.001 | 0.002 | <0.001 | <0.001 | NA | abundance | 193 | 139 |
| s__Lachnospiraceae_unclassified_SGB47662 | -1.346 | <0.001 | 0.002 | <0.001 | <0.001 | NA | abundance | 193 | 141 |
| s__Clostridium_sp_AT4 | -1.384 | 0.001 | 0.003 | 0.002 | 0.003 | NA | prevalence | 193 | 161 |
| s__Fusobacteriaceae_bacterium_AM62_5ACA | -1.725 | 0.001 | 0.003 | <0.001 | <0.001 | NA | abundance | 193 | 161 |
| s__GGB78691_SGB106359 | -1.106 | 0.001 | 0.003 | 0.003 | 0.004 | NA | prevalence | 193 | 64 |
| s__GGB41473_SGB58537 | -1.352 | 0.001 | 0.003 | <0.001 | <0.001 | NA | abundance | 193 | 147 |
| s__Bifidobacterium_animalis | 0.993 | 0.002 | 0.004 | 0.003 | 0.005 | NA | prevalence | 193 | 70 |
| s__Blautia_argi | -2.197 | 0.002 | 0.004 | <0.001 | <0.001 | NA | prevalence | 193 | 176 |
| s__Clostridium_hominis | 1.025 | 0.002 | 0.004 | <0.001 | <0.001 | NA | prevalence | 193 | 61 |
| s__GGB1492_SGB2067 | -2.160 | 0.002 | 0.004 | 0.004 | 0.005 | NA | prevalence | 193 | 26 |
| s__Terrisporobacter_SGB70975 | 2.253 | 0.002 | 0.005 | 0.005 | 0.006 | NA | abundance | 193 | 96 |
| s__GGB102621_SGB105985 | 3.144 | 0.003 | 0.006 | 0.005 | 0.007 | NA | abundance | 193 | 79 |
| s__Amedibacterium_intestinale | 1.828 | 0.003 | 0.006 | 0.006 | 0.007 | NA | abundance | 193 | 113 |
| s__Lachnospiraceae_unclassified_SGB4550 | -1.005 | 0.003 | 0.006 | 0.006 | 0.008 | NA | prevalence | 193 | 139 |
| s__Fusobacterium_mortiferum | -0.952 | 0.003 | 0.007 | 0.006 | 0.008 | NA | prevalence | 193 | 122 |

| Bacterial species (dogs with increased DI compared to those with normal DI) | coef | pval_individual | qval_individual | pval_joint | qval_joint | error | model | N | N_not_zero |
|---|---|---|---|---|---|---|---|---|---|
| s__GGB3606_SGB4870 | -1.282 | 0.003 | 0.007 | <0.001 | <0.001 | NA | abundance | 193 | 126 |
| s__Lachnospiraceae_unclassified_SGB4861 | -1.165 | 0.004 | 0.007 | <0.001 | <0.001 | NA | abundance | 193 | 140 |
| s__Lachnospiraceae_unclassified_SGB4793 | -1.687 | 0.004 | 0.007 | 0.007 | 0.009 | NA | prevalence | 193 | 175 |
| s__Lachnospiraceae_unclassified_SGB65957 | -0.930 | 0.004 | 0.008 | 0.008 | 0.010 | NA | prevalence | 193 | 129 |
| s__Lactobacillus_acidophilus | 0.990 | 0.004 | 0.008 | 0.008 | 0.010 | NA | prevalence | 193 | 50 |
| s__Sarcina_ventriculi | 0.913 | 0.004 | 0.009 | 0.008 | 0.011 | NA | prevalence | 193 | 65 |
| s__Enterococcus_faecium | 0.919 | 0.004 | 0.009 | 0.009 | 0.011 | NA | prevalence | 193 | 62 |
| s__Blautia_sp_Marseille_P3201T | -1.791 | 0.005 | 0.009 | 0.009 | 0.011 | NA | prevalence | 193 | 177 |
| s__Clostridium_SGB65129 | 2.542 | 0.005 | 0.009 | <0.001 | <0.001 | NA | abundance | 193 | 73 |
| s__Clostridium_SGB47280 | 0.825 | 0.007 | 0.014 | <0.001 | <0.001 | NA | prevalence | 193 | 86 |
| s__Hydrogenoanaerobacterium_SGB53821 | -1.479 | 0.008 | 0.017 | <0.001 | <0.001 | NA | abundance | 193 | 86 |
| s__Lachnospiraceae_unclassified_SGB139698 | -1.864 | 0.009 | 0.019 | 0.019 | 0.023 | NA | prevalence | 193 | 180 |
| s__Candidatus_Arthromitus_sp_SFB_turkey | 2.951 | 0.010 | 0.020 | 0.020 | 0.025 | NA | abundance | 193 | 45 |
| s__Bifidobacterium_animalis | 2.780 | 0.012 | 0.024 | 0.003 | 0.005 | NA | abundance | 193 | 70 |
| s__Streptococcus_thermophilus | 0.803 | 0.014 | 0.027 | 0.028 | 0.034 | NA | prevalence | 193 | 58 |
| s__Allofournierella_massiliensis | -0.751 | 0.014 | 0.027 | 0.028 | 0.034 | NA | prevalence | 193 | 93 |
| s__Bifidobacterium_pullorum | -2.522 | 0.017 | 0.032 | 0.033 | 0.039 | NA | abundance | 193 | 42 |
| s__Sutterella_wadsworthensis | -0.750 | 0.017 | 0.033 | 0.034 | 0.041 | NA | prevalence | 193 | 126 |
| s__Streptococcus_gallolyticus | 1.956 | 0.018 | 0.034 | <0.001 | <0.001 | NA | abundance | 193 | 100 |
| s__GGB102621_SGB105985 | -0.739 | 0.018 | 0.034 | 0.005 | 0.007 | NA | prevalence | 193 | 79 |
| s__Phocaeicola_coprophilus | -1.332 | 0.019 | 0.035 | <0.001 | <0.001 | NA | abundance | 193 | 123 |
| s__Blautia_hansenii | -1.662 | 0.024 | 0.043 | 0.046 | 0.055 | NA | prevalence | 193 | 182 |
| s__Clostridium_SGB65123 | 0.698 | 0.024 | 0.045 | <0.001 | <0.001 | NA | prevalence | 193 | 73 |
| s__Lactiplantibacillus_plantarum | 2.198 | 0.024 | 0.045 | 0.048 | 0.056 | NA | abundance | 193 | 38 |
| s__Collinsella_intestinalis | -0.947 | 0.025 | 0.045 | <0.001 | <0.001 | NA | abundance | 193 | 140 |
| s__Bacteroides_mediterraneensis | -1.696 | 0.025 | 0.045 | <0.001 | <0.001 | NA | abundance | 193 | 99 |
| s__Streptococcus_infantarius | 1.337 | 0.026 | 0.047 | <0.001 | <0.001 | NA | abundance | 193 | 97 |
| s__Lactiplantibacillus_plantarum | 0.827 | 0.028 | 0.049 | 0.048 | 0.056 | NA | prevalence | 193 | 38 |
| s__Bacteroidaceae_bacterium | -1.482 | 0.028 | 0.050 | <0.001 | <0.001 | NA | abundance | 193 | 103 |
| s__GGB1154_SGB1482 | -3.166 | 0.038 | 0.065 | <0.001 | <0.001 | NA | abundance | 193 | 61 |
| s__GGB9739_SGB15313 | -1.431 | 0.040 | 0.068 | <0.001 | <0.001 | NA | abundance | 193 | 121 |
| s__Thomasclavelia_SGB66626 | -0.966 | 0.044 | 0.074 | <0.001 | <0.001 | NA | abundance | 193 | 101 |
| s__GGB1354_SGB63890 | -1.218 | 0.049 | 0.082 | 0.001 | 0.002 | NA | abundance | 193 | 102 |
| s__Collinsella_SGB62963 | -0.697 | 0.057 | 0.095 | <0.001 | <0.001 | NA | abundance | 193 | 138 |
| s__Collinsella_SGB137805 | -0.726 | 0.057 | 0.095 | <0.001 | <0.001 | NA | abundance | 193 | 140 |
| s__Clostridium_SGB6179 | 0.573 | 0.059 | 0.096 | <0.001 | 0.001 | NA | prevalence | 193 | 86 |
| s__Amedibacillus_dolichus | 0.957 | 0.062 | 0.101 | <0.001 | <0.001 | NA | abundance | 193 | 124 |
| s__Blautia_caecimuris | -0.803 | 0.067 | 0.108 | <0.001 | <0.001 | NA | abundance | 193 | 145 |
| s__Terrisporobacter_SGB70975 | 0.549 | 0.072 | 0.114 | 0.005 | 0.006 | NA | prevalence | 193 | 96 |
| s__Sarcina_ventriculi | 2.243 | 0.100 | 0.157 | 0.008 | 0.011 | NA | abundance | 193 | 65 |
| s__Coriobacteriaceae_bacterium_AF49_36 | -0.608 | 0.102 | 0.158 | <0.001 | <0.001 | NA | abundance | 193 | 138 |
| s__GGB1387_SGB1895 | -0.948 | 0.103 | 0.160 | <0.001 | <0.001 | NA | abundance | 193 | 112 |
| s__Collinsella_stercoris | -0.710 | 0.114 | 0.175 | <0.001 | <0.001 | NA | abundance | 193 | 139 |
| s__GGB33657_SGB71782 | -1.096 | 0.116 | 0.178 | <0.001 | <0.001 | NA | abundance | 193 | 129 |
| s__Lachnospiraceae_bacterium_2_1_46FAA | 0.748 | 0.119 | 0.180 | 0.002 | 0.002 | NA | abundance | 193 | 130 |
| s__Streptococcus_thermophilus | 1.542 | 0.119 | 0.180 | 0.028 | 0.034 | NA | abundance | 193 | 58 |

| Bacterial species (dogs with increased DI compared to those with normal DI) | coef | pval_individual | qval_individual | pval_joint | qval_joint | error | model | N | N_not_zero |
|---|---|---|---|---|---|---|---|---|---|
| s__GGB3051_SGB4052 | -1.538 | 0.123 | 0.184 | <0.001 | <0.001 | NA | abundance | 193 | 48 |
| s__Lachnospiraceae_unclassified_SGB4793 | -0.452 | 0.126 | 0.187 | 0.007 | 0.009 | NA | abundance | 193 | 175 |
| s__GGB1354_SGB104904 | -1.080 | 0.131 | 0.193 | <0.001 | <0.001 | NA | abundance | 193 | 140 |
| s__GGB4593_SGB6353 | -1.324 | 0.143 | 0.209 | <0.001 | <0.001 | NA | abundance | 193 | 58 |
| s__Clostridium_thermobutyricum | 0.995 | 0.146 | 0.212 | 0.002 | 0.002 | NA | abundance | 193 | 118 |
| s__Holdemanella_porci | -1.083 | 0.154 | 0.223 | <0.001 | <0.001 | NA | abundance | 193 | 89 |
| s__GGB33657_SGB66068 | -2.216 | 0.163 | 0.234 | 0.001 | 0.002 | NA | abundance | 193 | 59 |
| s__GGB1379_SGB48439 | -1.537 | 0.164 | 0.234 | <0.001 | <0.001 | NA | abundance | 193 | 79 |
| s__Streptococcus_alactolyticus | 1.009 | 0.166 | 0.235 | <0.001 | <0.001 | NA | abundance | 193 | 94 |
| s__Lactobacillus_acidophilus | -1.428 | 0.167 | 0.236 | 0.008 | 0.010 | NA | abundance | 193 | 50 |
| s__Slackia_piriformis | 0.977 | 0.171 | 0.240 | <0.001 | <0.001 | NA | abundance | 193 | 78 |
| s__Phocaeicola_coprocola | -1.065 | 0.173 | 0.242 | <0.001 | <0.001 | NA | abundance | 193 | 134 |
| s__GGB1350_SGB1808 | -1.008 | 0.179 | 0.249 | <0.001 | <0.001 | NA | abundance | 193 | 120 |
| s__GGB3364_SGB4450 | -1.147 | 0.187 | 0.258 | <0.001 | <0.001 | NA | abundance | 193 | 75 |
| s__Bifidobacterium_pullorum | -0.501 | 0.197 | 0.270 | 0.033 | 0.039 | NA | prevalence | 193 | 42 |
| s__GGB48468_SGB66515 | -1.913 | 0.205 | 0.280 | <0.001 | 0.001 | NA | abundance | 193 | 37 |
| s__GGB6572_SGB9284 | -0.858 | 0.218 | 0.296 | <0.001 | <0.001 | NA | abundance | 193 | 94 |
| s__GGB31927_SGB6026 | -0.668 | 0.227 | 0.307 | <0.001 | <0.001 | NA | abundance | 193 | 123 |
| s__GGB48667_SGB72905 | -1.292 | 0.232 | 0.313 | <0.001 | 0.001 | NA | abundance | 193 | 43 |
| s__Clostridium_sp_AT4 | -0.471 | 0.255 | 0.341 | 0.002 | 0.003 | NA | abundance | 193 | 161 |
| s__GGB3440_SGB4589 | 0.672 | 0.263 | 0.349 | <0.001 | <0.001 | NA | abundance | 193 | 149 |
| s__Clostridiaceae_bacterium_Marseille_Q3526 | -0.557 | 0.270 | 0.356 | <0.001 | <0.001 | NA | abundance | 193 | 119 |
| s__Fusobacterium_mortiferum | 0.725 | 0.292 | 0.383 | 0.006 | 0.008 | NA | abundance | 193 | 122 |
| s__GGB142864_SGB209638 | 0.593 | 0.293 | 0.383 | <0.001 | <0.001 | NA | abundance | 193 | 127 |
| s__Blautia_sp_XA_2221 | -0.521 | 0.302 | 0.389 | <0.001 | <0.001 | NA | abundance | 193 | 142 |
| s__GGB48567_SGB66627 | 0.931 | 0.301 | 0.389 | <0.001 | <0.001 | NA | abundance | 193 | 63 |
| s__Catenibacterium_SGB209272 | -0.739 | 0.356 | 0.446 | 0.001 | 0.002 | NA | abundance | 193 | 68 |
| s__Lachnospiraceae_unclassified_SGB4550 | 0.546 | 0.356 | 0.446 | 0.006 | 0.008 | NA | abundance | 193 | 139 |
| s__GGB13178_SGB20394 | 0.473 | 0.368 | 0.459 | <0.001 | <0.001 | NA | abundance | 193 | 123 |
| s__Megamonas_funiformis | 0.615 | 0.397 | 0.491 | <0.001 | <0.001 | NA | abundance | 193 | 143 |
| s__GGB1153_SGB1481 | -0.807 | 0.399 | 0.492 | <0.001 | <0.001 | NA | abundance | 193 | 85 |
| s__Lachnospiraceae_unclassified_SGB139698 | -0.266 | 0.402 | 0.493 | 0.019 | 0.023 | NA | abundance | 193 | 180 |
| s__GGB98721_SGB139699 | 0.436 | 0.427 | 0.520 | <0.001 | <0.001 | NA | abundance | 193 | 154 |
| s__Lachnospiraceae_unclassified_SGB65957 | 0.382 | 0.441 | 0.533 | 0.008 | 0.010 | NA | abundance | 193 | 129 |
| s__Catenibacterium_mitsuokai | -0.619 | 0.443 | 0.533 | <0.001 | 0.001 | NA | abundance | 193 | 66 |
| s__Candidatus_Arthromitus_sp_SFB_turkey | 0.261 | 0.456 | 0.547 | 0.020 | 0.025 | NA | prevalence | 193 | 45 |
| s__Enterococcus_faecium | 0.754 | 0.476 | 0.568 | 0.009 | 0.011 | NA | abundance | 193 | 62 |
| s__GGB47742_SGB65713 | -0.682 | 0.478 | 0.568 | 0.001 | 0.002 | NA | abundance | 193 | 95 |
| s__GGB9512_SGB14909 | -0.986 | 0.479 | 0.568 | 0.001 | 0.002 | NA | abundance | 193 | 39 |
| s__Megamonas_SGB65924 | 0.420 | 0.491 | 0.580 | <0.001 | <0.001 | NA | abundance | 193 | 138 |
| s__Allofournierella_massiliensis | -0.434 | 0.502 | 0.592 | 0.028 | 0.034 | NA | abundance | 193 | 93 |
| s__Collinsella_sp_AF08_23 | -0.279 | 0.506 | 0.594 | <0.001 | <0.001 | NA | abundance | 193 | 136 |
| s__GGB3680_SGB4994 | -0.409 | 0.513 | 0.599 | <0.001 | <0.001 | NA | abundance | 193 | 116 |
| s__GGB4379_SGB6025 | 0.412 | 0.516 | 0.599 | <0.001 | <0.001 | NA | abundance | 193 | 113 |
| s__Amedibacterium_intestinale | 0.198 | 0.516 | 0.599 | 0.006 | 0.007 | NA | prevalence | 193 | 113 |
| s__GGB3511_SGB4688 | -0.454 | 0.523 | 0.605 | <0.001 | <0.001 | NA | abundance | 193 | 88 |

| Bacterial species (dogs with increased DI compared to those with normal DI) | coef | pval_individual | qval_individual | pval_joint | qval_joint | error | model | N | N_not_zero |
|---|---|---|---|---|---|---|---|---|---|
| s__Fusobacteriaceae_bacterium_OF49_07CM05A | -0.383 | 0.533 | 0.612 | <0.001 | <0.001 | NA | abundance | 193 | 137 |
| s__Segatella_copri | -0.582 | 0.534 | 0.612 | <0.001 | <0.001 | NA | abundance | 193 | 86 |
| s__GGB1492_SGB2067 | -1.106 | 0.536 | 0.612 | 0.004 | 0.005 | NA | abundance | 193 | 26 |
| s__GGB4379_SGB70926 | 0.425 | 0.537 | 0.612 | <0.001 | <0.001 | NA | abundance | 193 | 112 |
| s__GGB1387_SGB1894 | -0.359 | 0.553 | 0.626 | <0.001 | <0.001 | NA | abundance | 193 | 103 |
| s__GGB3550_SGB4746 | -0.268 | 0.552 | 0.626 | <0.001 | <0.001 | NA | abundance | 193 | 124 |
| s__Clostridium_perfringens | 0.412 | 0.558 | 0.627 | <0.001 | <0.001 | NA | abundance | 193 | 112 |
| s__Sutterella_wadsworthensis | -0.347 | 0.557 | 0.627 | 0.034 | 0.041 | NA | abundance | 193 | 126 |
| s__GGB3441_SGB4591 | -0.578 | 0.560 | 0.627 | <0.001 | <0.001 | NA | abundance | 193 | 111 |
| s__GGB78691_SGB106359 | 0.464 | 0.571 | 0.635 | 0.003 | 0.004 | NA | abundance | 193 | 64 |
| s__Collinsella_phocaeensis | -0.477 | 0.603 | 0.663 | <0.001 | <0.001 | NA | abundance | 193 | 80 |
| s__Slackia_SGB14781 | -0.381 | 0.606 | 0.664 | <0.001 | <0.001 | NA | abundance | 193 | 72 |
| s__Phocaeicola_plebeius | -0.419 | 0.642 | 0.702 | <0.001 | <0.001 | NA | abundance | 193 | 107 |
| s__Blautia_sp_Marseille_P3201T | -0.121 | 0.662 | 0.718 | 0.009 | 0.011 | NA | abundance | 193 | 177 |
| s__Megamonas_hypermegale | 0.226 | 0.708 | 0.766 | <0.001 | <0.001 | NA | abundance | 193 | 132 |
| s__Candidatus_Segatella_intestinihominis | -0.269 | 0.731 | 0.783 | <0.001 | <0.001 | NA | abundance | 193 | 70 |
| s__GGB4249_SGB5749 | -0.426 | 0.732 | 0.783 | <0.001 | <0.001 | NA | abundance | 193 | 67 |
| s__Holdemanella_biformis | -0.211 | 0.752 | 0.801 | <0.001 | <0.001 | NA | abundance | 193 | 75 |
| s__GGB143476_SGB6032 | -0.174 | 0.761 | 0.804 | 0.002 | 0.002 | NA | abundance | 193 | 122 |
| s__Fusobacterium_perfoetens | 0.134 | 0.837 | 0.878 | <0.001 | <0.001 | NA | abundance | 193 | 139 |
| s__GGB142819_SGB211910 | -0.121 | 0.844 | 0.883 | <0.001 | <0.001 | NA | abundance | 193 | 76 |
| s__Fusobacteriaceae_unclassified_SGB115923 | -0.092 | 0.865 | 0.897 | <0.001 | <0.001 | NA | abundance | 193 | 128 |
| s__Clostridium_SGB139686 | 0.108 | 0.869 | 0.897 | <0.001 | <0.001 | NA | abundance | 193 | 102 |
| s__Butyricicoccus_pullicaecorum | -0.044 | 0.919 | 0.933 | <0.001 | <0.001 | NA | abundance | 193 | 116 |
| s__Catenibacterium_tridentinum | 0.087 | 0.921 | 0.933 | <0.001 | <0.001 | NA | abundance | 193 | 78 |
| s__GGB3743_SGB5086 | -0.090 | 0.922 | 0.933 | <0.001 | <0.001 | NA | abundance | 193 | 76 |
| s__Slackia_faecicanis | -0.030 | 0.973 | 0.979 | <0.001 | <0.001 | NA | abundance | 193 | 68 |
| s__GGB1354_SGB1818 | -0.014 | 0.986 | 0.989 | <0.001 | <0.001 | NA | abundance | 193 | 124 |
| s__GGB48326_SGB66357 | 0.009 | 0.995 | 0.995 | <0.001 | <0.001 | NA | abundance | 193 | 46 |

coef: Coefficient for increased DI relative to normal DI.

pval_individual and qval_individual: P-value and BH-FDR corrected q-value for the individual abundance or prevalence association. The description counts distinct taxa with at least one individual q-value < 0.05.

pval_joint and qval_joint: P-value and FDR corrected q-value for the joint abundance and prevalence association.

model: Identifies the abundance or prevalence model component.

N and N_not_zero: Total number of samples and number of samples with non-zero abundance for the feature, respectively.

**Supplementary Table S8.** Full canine chronic enteropathy (CE) cohort (193 samples) Spearman correlations between qPCR based dysbiosis index (DI) and qPCR-assay measured logDNA concentrations of core bacteria not included in the DI calculation. Medians and ranges are given for qPCR logDNA concentrations within the healthy and CE samples. Linear model results compare healthy and CE qPCR-based abundances of the core bacteria. Healthy and CE samples were compared with linear models of logDNA with group and DNA extraction kit as covariates (estimate: CE minus healthy, with 95% confidence interval).

HC N[a]: Number of healthy samples.

CE N[b]: Number of chronic enteropathy samples.

| Cohort | Core Bacteria | Spearman rho [95% CI] | Spearman BH adjusted P | Healthy N[a] | Healthy samples: median (min–max), logDNA | CE N[b] | CE samples: median (min–max), logDNA | Linear model estimate, CE − HC logDNA [95% CI] | Linear model P (CE vs HC) | Linear model BH adjusted P (CE vs HC) |
|---|---|---|---|---|---|---|---|---|---|---|
| **Canine chronic enteropathy (n = 193)** | *Bifidobacteriaceae* | 0.36 [0.22 to 0.49] | <0.01 | 21 | 4.23 (3–7.25) | 145 | 4.16 (1.03–8.6) | 0.70 [−0.66 to 2.06] | 0.311 | 0.311 |
| | *Bacteroidales* | −0.42 [−0.54 to −0.29] | <0.01 | 21 | 7.39 (5.3–7.72) | 145 | 5.86 (3.21–7.71) | −0.95 [−1.62 to −0.27] | 0.006 | 0.009 |
| | *Clostridium perfringens* | 0.35 [0.23 to 0.46] | <0.01 | 34 | 3.57 (0.0922–6.37) | 159 | 4.85 (0.1–8.01) | 1.64 [0.56 to 2.73] | 0.003 | 0.006 |
| | *Enterococcus* | 0.48 [0.35 to 0.58] | <0.01 | 34 | 2.85 (1.44–5.34) | 159 | 3.73 (1.04–6.59) | 1.29 [0.67 to 1.91] | <0.001 | <0.001 |
| | *Lactobacillus+Ligilactobacillus* | 0.42 [0.31 to 0.53] | <0.01 | 34 | 3.91 (2.27–8.3) | 159 | 5.29 (1.2–8.83) | 1.85 [1.02 to 2.68] | <0.001 | <0.001 |
| | *Oscillospiraceae* | −0.27 [−0.41 to −0.13] | <0.01 | 34 | 6.11 (5.53–6.85) | 159 | 5.56 (1.68–7.46) | −0.46 [−1.02 to 0.10] | 0.108 | 0.139 |
| | *Mediterraneibacter gnavus* | −0.11 [−0.24 to 0.04] | 0.140 | 34 | 8.2 (6.21–9.39) | 159 | 7.5 (3.08–9.5) | −0.29 [−0.86 to 0.27] | 0.301 | 0.311 |
| | *Collinsella* | −0.52 [−0.62 to −0.39] | <0.01 | 34 | 11.3 (10.2–12) | 159 | 10.2 (5.74–12.2) | −1.72 [−2.75 to −0.68] | 0.001 | 0.003 |
| | *Megamonas* | −0.49 [−0.59 to −0.37] | <0.01 | 34 | 7.8 (4.93–8.73) | 159 | 5.81 (0.232–8.41) | −2.77 [−4.10 to −1.45] | <0.001 | <0.001 |

**Supplementary Table S9.** Detailed qPCR assay information for the 16 bacterial taxa and universal/total bacteria.

**Supplementary Table S9a.** Primers and probes.

| Bacterial taxa | Primer | | | Probe | | Amplicon size | Melt curve |
|---|---|---|---|---|---|---|---|
| | **Forward primer sequence** | **Reverse primer sequence** | **Primer concentration** | **sequence** | **probe concentration** | | |
| **Universal** | 5'CCTACGGGAGGCAGCAGT-3' | 5'-ATTACCGCGGCTGCTGG-3' | 400 nM | N/A | N/A | (341/518): 177 | 84.5 |
| ***Faecalibacterium*** | 5'-GAAGGCGGCCTACTGGGCAC-3' | 5'-GTGCAGGCGAGTTGCAGCCT-3' | 400 nM | N/A | N/A | 597 | 85 |
| ***Turicibacter*** | 5'- CAGACGGGGACAACGATTGGA-3' | 5'-TACGCATCGTCGCCTTGGTA-3' | 400 nM | N/A | N/A | 140 | 83.5 |
| ***Streptococcus*** | 5'- TTATTTGAAAGGGGCAATTGCT -3' | 5'- GTGAACTTTCCACTCTCACAC -3' | 400 nM | N/A | N/A | 279 | 87.5 |
| ***Enterobacteriaceae (Escherichia coli)*** | 5'-GTTAATACCTTTGCTCATTGA-3' | 5'-ACCAGGGTATCTAATCCTGTT-3' | 400 nM | N/A | N/A | 340 | 87 |
| ***Blautia*** | 5' -TCTGATGTGAAAGGCTGGGGCTTA-3' | 5'-GGCTTAGCCACCCGACACCTA-3' | 400 nM | N/A | N/A | 250 | 84.5 |
| ***Fusobacterium*** | 5'-KGGGCTCAACMCMGTATTGCGT-3' | 5'-TCGCGTTAGCTTGGGCGCTG-3' | 400 nM | N/A | N/A | 253 | 83.5 |
| ***Peptacetobacter hiranonis*** | AGTAAGCTCCTGATACTGTCT | AGGGAAAGAGGAGATTAGTCC | 400 nM | N/A | N/A | 401 | 85 |
| **Bifidobacteriaceae** | F: 5'-TCGCGTCYGGTGTGAAAG-3' | R: 5'-CCACATCCAGCRTCCAC-3' | 400 nM | N/A | N/A | 243 | 86.5 |
| **Bacteroidales** | TCGGCTAACTCCGTGCCAGC | ACACCACGAATTCCGCCCACC | 400 nM | N/A | N/A | 184 | 84 |
| **C. perfringens (Taqman)** | F:5'-CGCATAACGTTGAAAGATGG-3' | 5'-CCTTGGTAGGCCGTTACCC-3' | 250 nM | /56-FAM/TC ATC ATT C/ZEN/A ACC AAA GGA GCA ATC C/3IABkFQ/ | 125 nM | 106 | |
| ***Enterococcus*** | F: 5'-CCCTTATTGTTAGTTGCCATCATT-3' | R: 5'-ACTCGTTGTACTTCCCATTGT-3' | 400 nM | N/A | N/A | 144 | 83 |
| **Lactobacillus and Ligilactobacillus** | F: 5'-AGCAGTAGGGAATCTTCCA-3' | R: 5'-CACCGCTACACATGGAG-3' | 400 nM | N/A | N/A | 341 | 84.5 |
| **Oscillospiraceae (Ruminococcaceae)** | 5'-ACTGAGAGGTTGAACGGCCA-3' | 5'-CCTTTACACCCAGTAAWTCCGGA-3' | 400 nM | N/A | N/A | 258 | 84.5 |
| **Mediterraneibacter gnavus (Ruminococcus gnavus)** | CATCTGAATCGCCGCCTTTG | CCTGCGTTACGATCAAAGCG | 400 nM | N/A | N/A | 350 | 84.5 |
| **Collinsella** | GGTAATACCCGATGACCCCG | TCTCATCCCTGCTGAAAGCG | 400 nM | N/A | N/A | 347 | 85 |
| **Megamonas (Taqman)** | GCC TCT GAA AAT GCT TCC GC | CAG ACC GGC TAC TGA TCG TC | 250 nM | /56-FAM/AG GGT AAA G/ZEN/G CCC ACC AAG GC/3IABkFQ/ | 150 nM | 97 | |

**Supplementary Table S9b.** Cycling conditions and reaction set-up.

| Bacterial taxa | # of cycles | Initial denaturing | | Denaturing | | Annealing | | Extension | | Standards used | | | | Reaction total volume | Cycler used | Polymerase | |
|---|---|---|---|---|---|---|---|---|---|---|---|---|---|---|---|---|---|
| | | **Temp °C** | **Time** | **Temp °C** | **Time** | **Temp °C** | **Time** | **Temp °C** | **Time** | **Top standard (total ng per Rx)** | **# of standards** | **Template** | **1st standard dilution** | | | **type** | **manufacturer** |
| **Universal** | 35 | 98 | 2 min | 98 | 5 sec | 59 | 5 sec | N/A | N/A | 2 | 6 | 2ul | 1:100 | 10 ul | CFX96 | SsoFast EvaGreen Supermixes | BioRad |
| ***Faecalibacterium*** | 40 | 98 | 2 min | 98 | 5 sec | 60 | 5 sec | N/A | N/A | 8.4 | 6 | 2 ul | 1:10 | 10 ul | CFX96 | SsoFast EvaGreen Supermixes | BioRad |
| ***Turicibacter*** | 40 | 98 | 2 min | 98 | 3 sec | 57 | 3 sec | N/A | N/A | 4.8 | 6 | 2ul | 1:10 | 10 ul | CFX96 | SsoFast EvaGreen Supermixes | BioRad |
| ***Streptococcus*** | 40 | 95 | 2 min | 95 | 5 sec | 54 | 10 sec | N/A | N/A | 8 | 6 | 2 ul | 1:10 | 10 ul | CFX96 | SsoFast EvaGreen Supermixes | BioRad |
| ***Enterobacteriaceae (Escherichia coli)*** | 40 | 98 | 2 min | 98 | 3 sec | 55 | 3 sec | N/A | N/A | 26 | 6 | 2ul | 1:10 | 10 ul | CFX96 | SsoFast EvaGreen Supermixes | BioRad |
| ***Blautia*** | 40 | 98 | 2 min | 98 | 4 sec | 56 | 4 sec | N/A | N/A | 6.91 | 6 | 2ul | 1:10 | 10 ul | CFX96 | SsoFast EvaGreen Supermixes | BioRad |
| ***Fusobacterium*** | 40 | 98 | 2 min | 98 | 4 sec | 50.5 | 3 sec | N/A | N/A | 21.6 | 6 | 2ul | 1:10 | 10 ul | CFX96 | SsoFast EvaGreen Supermixes | BioRad |
| ***Peptacetobacter hiranonis*** | 40 | 95 | 2 min | 95 | 5 sec | 59 | 5 sec | N/A | N/A | 1 | 6 | 2ul | 1:10 | 10 ul | CFX96 | SsoFast EvaGreen Supermixes | BioRad |
| **Bifidobacteriaceae** | 40 | 98 | 2 min | 98 | 3 sec | 60 | 3 sec | N/A | N/A | 2 | 6 | 2ul | 1:10 | 10 ul | CFX96 | SsoFast EvaGreen Supermixes | BioRad |
| **Bacteroidales** | 40 | 95 | 2 min | 95 | 5 sec | 52 | 4 sec | N/A | N/A | 0.1 | 6 | 2ul | 1:100 | 10 ul | CFX96 | SsoFast EvaGreen Supermixes | BioRad |
| **C. perfringens (Taqman)** | 40 | 94 | 2 min | 94 | 5 sec | 58 | 10 sec | N/A | N/A | 54.8 | 7 | 2ul | 1:10 | 10 ul | CFX96 | SsoAdvanced Universal Probes Supermix | BioRad |
| ***Enterococcus*** | 40 | 98 | 3 min | 98 | 3 sec | 61 | 3 sec | N/A | N/A | 6.6 | 6 | 2ul | 1:10 | 10 ul | CFX96 | SsoFast EvaGreen Supermixes | BioRad |
| **Lactobacillus and Ligilactobacillus** | 40 | 95 | 2 min | 95 | 5 sec | 58 | 10 sec | N/A | N/A | 6 | 6 | 2ul | 1:10 | 10 ul | CFX96 | SsoFast EvaGreen Supermixes | BioRad |
| **Oscillospiraceae (Ruminococcaceae)** | 35 | 98 | 2 min | 98 | 3 sec | 67 | 3 sec | N/A | N/A | 2 | 5 | 2ul | 1:10 | 10 ul | CFX96 | SsoFast EvaGreen Supermixes | BioRad |
| **Mediterraneibacter gnavus (Ruminococcus gnavus)** | 40 | 98 | 2 min | 98 | 15 sec | 60 | 5 sec | 70 | 5 sec | 372.6 | 8 | 2ul | 1:1000 | 10 ul | CFX96 and CFX384 | SsoFast EvaGreen Supermixes | BioRad |
| **Collinsella** | 40 | 98 | 2 min | 98 | 5 sec | 60.3 | 5 sec | N/A | N/A | 103.4 | 8 | 2ul | 1 | 10 ul | CFX96 | SsoFast EvaGreen Supermixes | BioRad |
| **Megamonas (Taqman)** | 45 | 95 | 3 min | 95 | 5 sec | 56.3 | 10 sec | N/A | N/A | 1 | 9 | 2ul | 1:10 | 10 ul | CFX96 | SsoAdvanced Universal Probes Supermix | BioRad |

**Supplementary Table S9c.** Assay references.

| Bacterial taxa | Reference |
| --- | --- |
| **Universal** | Muyzer, Gerard, Ellen C. De Waal, and André G. Uitterlinden. "Profiling of complex microbial populations by denaturing gradient gel electrophoresis analysis of polymerase chain reaction-amplified genes coding for 16S rRNA." Applied and environmental microbiology 59.3 (1993): 695-700. |
| ***Faecalibacterium*** | Garcia-Mazcorro, Jose F., et al. "Effect of the proton pump inhibitor omeprazole on the gastrointestinal bacterial microbiota of healthy dogs." FEMS microbiology ecology 80.3 (2012): 624-636. |
| ***Turicibacter*** | Suchodolski, Jan S., et al. "The fecal microbiome in dogs with acute diarrhea and idiopathic inflammatory bowel disease." PloS one 7.12 (2012): e51907. |
| ***Streptococcus*** | Furet, Jean-Pierre, Pascal Quénée, and Patrick Tailliez. "Molecular quantification of lactic acid bacteria in fermented milk products using real-time quantitative PCR." International journal of food microbiology 97.2 (2004): 197-207. |
| ***Enterobacteriaceae***<br>***(Escherichia coli)*** | Malinen, Erja, et al. "Comparison of real-time PCR with SYBR Green I or 5′-nuclease assays and dot-blot hybridization with rDNA-targeted oligonucleotide probes in quantification of selected faecal bacteria." Microbiology 149.1 (2003): 269-277. |
| ***Blautia*** | Suchodolski, Jan S., et al. "The fecal microbiome in dogs with acute diarrhea and idiopathic inflammatory bowel disease." PloS one 7.12 (2012): e51907. |
| ***Fusobacterium*** | Suchodolski, Jan S., et al. "The fecal microbiome in dogs with acute diarrhea and idiopathic inflammatory bowel disease." PloS one 7.12 (2012): e51907. |
| ***Peptacetobacter hiranonis*** | Kitahara, Maki, Mitsuo Sakamoto, and Yoshimi Benno. "PCR detection method of Clostridium scindens and C. hiranonis in human fecal samples." Microbiology and immunology 45.3 (2001): 263-266. |
| **Bifidobacteriaceae** | Rinttilä, T., et al. "Development of an extensive set of 16S rDNA-targeted primers for quantification of pathogenic and indigenous bacteria in faecal samples by real-time PCR." Journal of applied microbiology 97.6 (2004): 1166-1177. |
| **Bacteroidales** | Sung, Chi-Hsuan, et al. "Dysbiosis index to evaluate the fecal microbiota in healthy cats and cats with chronic enteropathies." Journal of feline medicine and surgery 24.6 (2022): e1-e12. |
| **C. perfringens (Taqman)** | Wise, Mark G., and Gregory R. Siragusa. "Quantitative detection of Clostridium perfringens in the broiler fowl gastrointestinal tract by real-time PCR." Applied and environmental microbiology 71.7 (2005): 3911-3916. |
| ***Enterococcus*** | Rinttilä, T., et al. "Development of an extensive set of 16S rDNA-targeted primers for quantification of pathogenic and indigenous bacteria in faecal samples by real-time PCR." Journal of applied microbiology 97.6 (2004): 1166-1177. |
| **Lactobacillus and Ligilactobacillus** | Walter, Jens, et al. "Detection of Lactobacillus, Pediococcus, Leuconostoc, and Weissella species in human feces by using group-specific PCR primers and denaturing gradient gel electrophoresis." Applied and environmental microbiology 67.6 (2001): 2578-2585. |
| **Oscillospiraceae (Ruminococcaceae)** | Garcia-Mazcorro, Jose F., et al. "Effect of the proton pump inhibitor omeprazole on the gastrointestinal bacterial microbiota of healthy dogs." FEMS microbiology ecology 80.3 (2012): 624-636. |
| **Mediterraneibacter gnavus**<br>**(Ruminococcus gnavus)** | Developed in house |
| **Collinsella** | Developed in house |
| **Megamonas (Taqman)** | Developed in house |
