## Supplementary Figure S1 for "Independent targeted quantification allows identification of intestinal core bacteria and improves microbiome interpretation across studies"

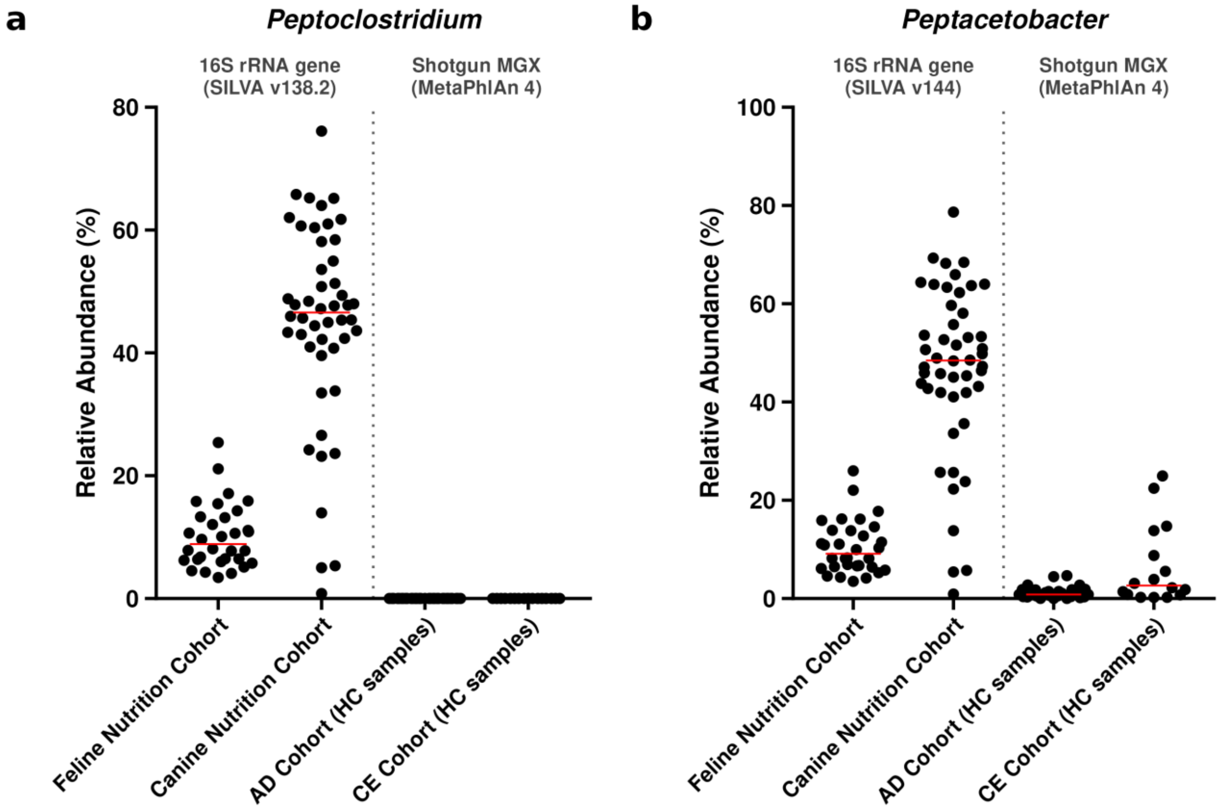


**Figure S1. 16S and MGX sequencing of healthy samples from all cohorts analyzed by different taxonomic databases.** The feline and canine nutrition cohorts were analyzed by 16S rRNA gene sequencing using different versions of the SILVA taxonomic database to assign bacterial names to sequences (version 138.2 or 144); the healthy controls of the AD and CE cohorts were analyzed by shotgun metagenomics (MGX). In each panel, a dotted line separates the 16S cohorts (left) from the MGX cohorts (right). (a) With SILVA 138.2, *P. hiranonis*-like sequences were assigned at the genus level to *Peptoclostridium*, which MGX did not report. (b) With SILVA 144, the same sequences were classified as *Peptacetobacter*, while relative abundances remained similar. MGX detected *Peptacetobacter* in 30/31 AD and 16/16 CE healthy controls. Therefore, the same dataset may yield different conclusions due to methodological differences.
